# Dynamic Transcriptional Hubs Relay Distal Enhancer Activity to Gene Bursting in Live Cells

**DOI:** 10.64898/2026.12.09.772735

**Authors:** Aniket Jana, Le Xiong, Benjamin Hafey, Hriday Dutt, Liwen Yao, Sohum Shah, Ipek Tasan, Jonathan B Grimm, Hongyu Yu, Yun Li, Ming Hu, Zhe J. Liu, Luke D Lavis, Liangqi Xie

## Abstract

Distal enhancers drive metazoan gene expression in episodic bursts, yet how they transmit regulatory information across vast genomic distances to sustain bursting remains unresolved. Here, using multiplexed live-cell super-resolution imaging at the endogenous *Klf4* locus, we show the enhancer coordinates regulatory factors to tune burst frequency, amplitude, and duration. The distal enhancer and promoter remain ∼300 nm apart and engage transiently for seconds, too brief to sustain minute-scale bursts, revealing a striking spatiotemporal mismatch. Instead, BRD4-containing transcriptional hubs (∼470nm diameter, ∼7.5 minutes half-life) assemble across the enhancer-promoter space before burst initiation, then remain preferentially promoter-associated during active transcription. Together, these findings support a model in which dynamic hubs relay distal enhancer activity to promoter and drive transcriptional bursting.

## Introduction

Transcription governs the flow of genetic information from DNA to RNA and enables precise spatiotemporal gene expression programs that underlie organismal development(*1*). Across organisms from bacteria to metazoans, transcription is now recognized as a highly dynamic process that occurs in discontinuous episodes of RNA synthesis known as transcriptional bursting(*2*). Whereas gene-proximal, promoter-mediated transcription has been well characterized since pioneering studies in bacteria and yeast(*3*), metazoan genomes have evolved long-distance enhancers that activate target promoters over kilo- to mega-base genomic distances(*4*). How these distal enhancers communicate with promoters across vast genomic distances to control transcriptional bursting remains one of the central enigmas in genome biology(*5*).

The prevailing model proposes that enhancer-promoter communication occurs through chromatin looping(*6*), in which transcription factors (TFs)(*6–8*), architectural proteins(*9*, *10*), and/or other regulatory factors(*11*) bridge distal enhancers and promoters by looping out the intervening DNA. This model is supported by individual case studies(*6*, *12*, *13*), genome-wide chromosome conformation capture assays(*14*, *15*), and forced chromatin looping experiments that activate gene transcription(*16*, *17*). Nevertheless, whether close enhancer-promoter contact is required for enhancer-mediated transcription remains debated. Several imaging studies reported transcription in the apparent absence of enhancer-promoter proximity (*18–20*), although the genomic label size and offsets from the regulatory elements can limit spatial resolution, and fixed-cell measurements have limitations to resolve the temporal order of enhancer-mediated transcription activation. More recent work applying stringent spatial criteria has detected transient enhancer-promoter contact before burst initiation (Yang et al., 2026). In addition to the spatial challenge, a striking temporal mismatch exists: enhancer-promoter contacts can be highly transient, lasting for seconds or shorter (*18*, *21*, *22*), whereas transcriptional bursts persist for minutes or longer(*2*, *18*, *23*). This distinction in timescales suggest additional mechanisms are at play that transmit and sustain enhancer regulatory information to promoter beyond dynamic chromatin contacts(*5*, *24*, *25*).

One emerging candidate mechanism is that transcription regulatory factors, including TFs, cofactors, Mediators, and RNA polymerase II subunits, organize into locally concentrated regulatory compartments (*26–28*). These dynamic, higher-order structures are thought to facilitate gene activation through weak, multivalent interactions without direct enhancer-promoter contact (*5*). While these structures have been described as biomolecular condensates, clusters, or hubs (*29*), we here choose the term hubs operationally to denote spatially localized enrichments of regulatory factors, without implying a specific biophysical state, assemble mechanism, or mode of connectivity (*30*). Although transcriptional hubs have emerged as key regulators of gene transcription (*26–28*, *31*), the molecular mechanisms and temporal order of events by which they assemble near regulatory chromatin, coordinate enhancer-promoter communication, and regulate transcriptional bursting in living cells remain poorly understood. Addressing these questions necessitates simultaneous visualization of regulatory proteins, enhancers, promoters, and nascent transcripts within their native nuclear context in living cells, enabling real-time measurement of hub dynamics, enhancer-promoter interactions, and transcriptional output. Such information cannot be readily obtained by population-averaged genomic assays and static snapshot imaging approaches, which do not capture the complexity and dynamics of transcriptional processes.

Here, we developed an integrated live-cell, four-color super-resolution imaging platform that combines endogenous CRISPR genome engineering, acute genetic and chemical perturbations, and quantitative analysis to dissect mechanisms of distal enhancer-driven transcriptional bursting at the endogenous *Klf4* locus in mouse embryonic stem cells. We demonstrated that distal enhancers regulate multiple kinetic dimensions of transcriptional bursting through coordinating distinct classes of regulatory factors, among which BRD4 transcriptional hubs (∼470nm diameter) assemble near the distal enhancer and promote burst activation. The *Klf4* distal enhancer and promoter remain separated by ∼300nm on average and encounter each other transiently, lasting a few seconds. In contrast, BRD4 transcriptional hubs exhibit intermediate lifetimes (∼7.5 minutes), dynamically assemble across the enhancer-promoter space before burst initiation, and subsequently remain preferentially associated with the promoter during burst activation while the enhancer can transiently disengage. These findings support transcriptional hubs as a key mechanistic intermediate linking transient enhancer-promoter encounters to sustained transcription bursting. Finally, we propose a ‘relay model’ in which a dynamic network of transcriptional hub-mediated interactions propagates the flow of TF-coordinated regulatory information from distal enhancers to promoters, establishing a unified mechanistic framework of distal enhancer regulation in live metazoans.

## Results

### Establish a live-cell super-resolution imaging platform to visualize distal enhancer-mediated transcriptional bursting (Fig.1, S1-2)

To directly visualize distal enhancer-driven transcriptional dynamics in living cells, we used the endogenous *Klf4* locus in mouse embryonic stem cells as a model system. KLF4 is a key pluripotency factor in the Yamanaka reprogramming cocktail(*32*) and is required for human naïve pluripotency(*33*). We previously showed that ∼90% of *Klf4* expression is controlled by a promoter-interacting enhancer cluster located ∼73 kilobase (kb) downstream of its transcription start site(*34*). To monitor enhancer and transcription simultaneously, we used CRISPR/Cas9 to biallelically insert a *tetO* DNA array(*35*) ∼1 kb adjacent to the enhancer cluster and a MS2 cassette (*2*) into *Klf4’s* 3’ untranslated region (**Fig. 1A-B, S1A-B**). ATAC-Seq and RNA-Seq confirmed that this dual labeling did not alter chromatin accessibility or *Klf4* expression (**Fig. S1C-E**), indicating minimal perturbation to this endogenous locus.

**Fig. 1:**
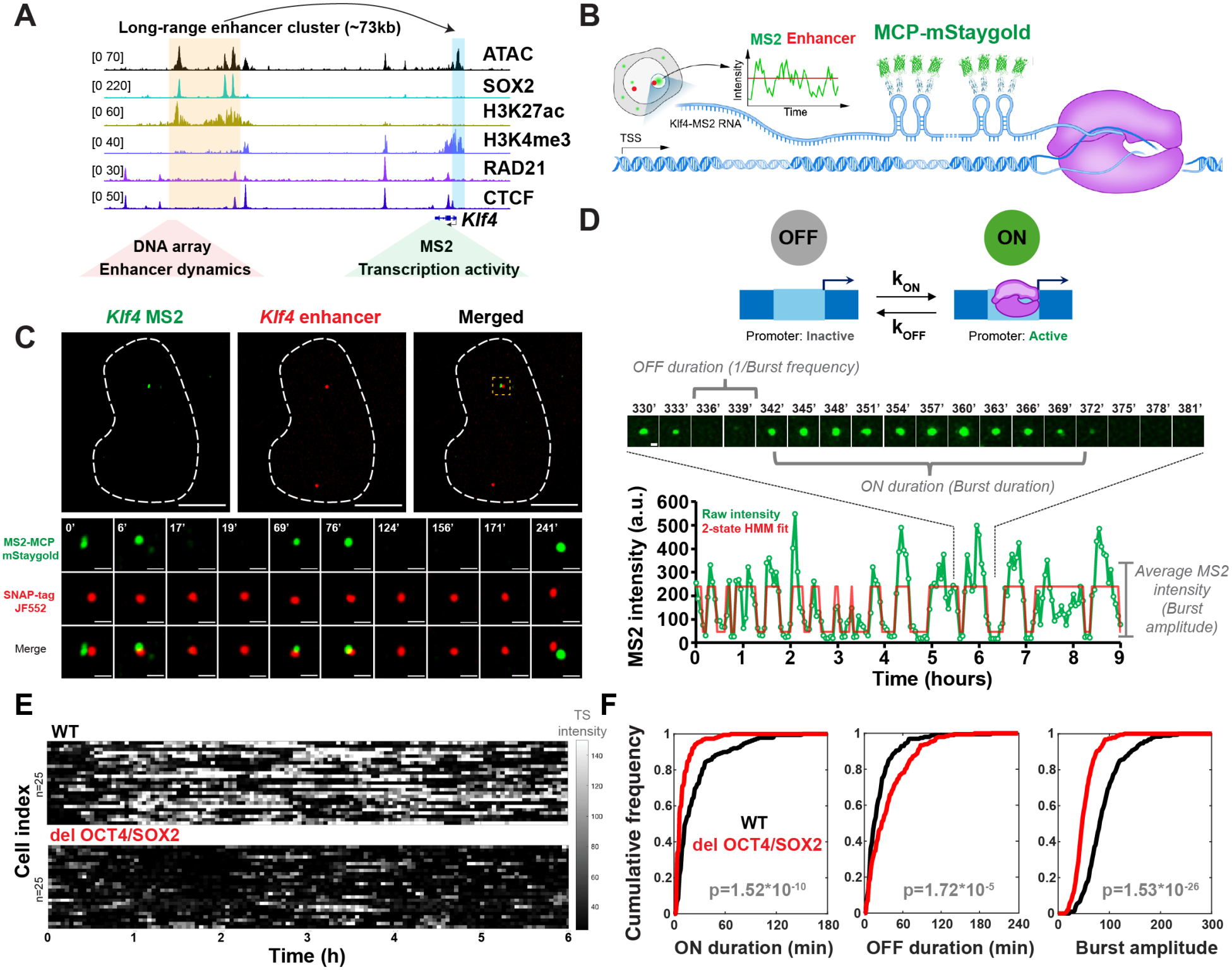
A distal enhancer cluster regulates transcription bursting of the *Klf4* pluripotency gene: **A)** Genome browser view of the mouse *Klf4* gene locus showing the chromatin accessibility (ATAC-seq), TF SOX2 binding, H3K27ac, H3K4me3, and binding of architectural proteins cohesin (RAD21) and CTCF. The three distal enhancer located ∼73kb downstream of Klf4 promoter form an enhancer cluster. **B)** Schematic of the endogenous dual labeling of the enhancer cluster with a 96x tetO DNA (TetR SNAP-tag) and nascent transcripts with 24x MS2 stem loops (MCP-mStaygold). **C)** Representative dual-color live-cell tracking of enhancer (red) and transcription site (green) for > 4h with 1 minute interval, demonstrating stable enhancer labelling and dynamic transcriptional bursting. Scale bars represent 5 μm and 500 nm for whole cell and insets, respectively. **D)** Representative 9 hour live cell tracking of the MS2 spot fluorescence intensity demonstrates transcription bursting dynamics of the *Klf4* gene. A two-state Hidden Markov model (HMM) model was used to infer promoter ON and OFF states. The fluorescence intensity is shown in red. Insets (scale bar: 200 nm) show the transcription ON time (burst duration), the transcription OFF time (inversely scales with burst frequency), and the background-subtracted average MS2 intensity at the transcription sites (burst amplitude). **E)** Live-cell traces of the transcription site intensity from parental control (n=25 cells) and the OCT4/SOX2 motif-deleted cells (n=25 cells) population. **F)** Cumulative frequency for burst ON time, OFF time, and amplitude distributions for the parental control and OCT4/SOX2 motif-deletion populations. Kolmogorov-Smirnov test (two-sided) was performed for statistical analysis.

To enable live-cell imaging of distal enhancer-driven transcriptional bursting, we established multicolor super-resolution structured illumination microscopy (SIM). The enhancer was visualized by tetracycline repressor (tetR)-SNAP-tag fusion covalently labeled with Janelia Fluor dyes(*36*, *37*), while nascent *Klf4* transcripts were tracked with MS2 coat protein (MCP)(*23*) fused with mStayGold(*38*, *39*) (**Fig. 1C**). PiggyBac-mediated stable expression of both components enabled robust and prolonged live-cell imaging with high signal-to-noise ratios (**Fig. 1C, Fig. S1F-G**). We consistently observed two enhancer alleles as stable diffraction-limited foci, whereas one or two transcription sites exhibited fluctuating fluorescence intensities, indicative of transcriptional bursting (**Fig. 1C**). The high photostability of mStayGold allowed continuous tracking of transcription for 6–12 hours at 3-minute sampling intervals across multiple bursting cycles without obvious photobleaching (**Fig. 1D**).

By applying a two-state stochastic transcription model(*40*) and Hidden Markov analysis(*41*), we segmented transcriptional trajectories and extracted burst frequency, duration, and amplitude parameters (**Fig. 1D, Supplementary Movie 1**). *Klf4* transcription has an average burst duration of ∼27.2 minutes and an average inactive interval of ∼24.5 minutes (**Fig. S2E, F**). To assess how the distal enhancer regulates bursting, we biallelically deleted a 40bp DNA fragment *in cis* containing the core TF OCT4 and SOX2 binding sites within the distal enhancer (**Fig. S2A**). This precise deletion, previously shown to disrupt enhancer accessibility and occupancy of key transcriptional regulators(*34*), markedly reduced the bursting cell population (**Fig. S2B-D**) and significantly decreased burst frequency, duration, and amplitude (**Fig. 1E-F, Fig. S2C-G**). Together, these results establish a minimally invasive live-cell imaging platform to quantitatively investigate distal enhancer-mediated transcriptional bursting at the endogenous *Klf4* locus.

### Genetic and chemical perturbations identify BRD4 as a key *trans* regulatory factor of distal enhancer-driven transcriptional bursting (Fig.2, S3-5)

To determine how distal enhancer orchestrates *trans* regulatory factors to regulate transcriptional bursting, we systematically perturbed candidate factors spanning diverse functions, including the lead TF SOX2; the SWI/SNF chromatin remodeling ATPase subunit BRG1; the histone acetyltransferase p300; the transcriptional coactivator BRD4; Mediator core module subunit MED14 and kinase module subunit MED12; the TFIID subunit TAF2; and architectural proteins cohesin subunit RAD21(*14*) and CTCF(*10*). To assess their direct effects, we engineered biallelic, in-frame insertion of a dual dTAG-HaloTag(*42*) at endogenous gene loci (**Fig. 2A-B, Fig. S3A**). Western blot analysis (**Fig. S3A**) and live-cell imaging (**Fig. 2C, S3B**) confirmed rapid and robust degradation of the target protein within a few (∼2) hours following dTAG ligand treatment, in a time- and dose-dependent manner(*43*). In addition, we also complemented the protein degradation with pharmacological inhibition (A485 for p300 and BRM014 for BRG1).

**Fig. 2:**
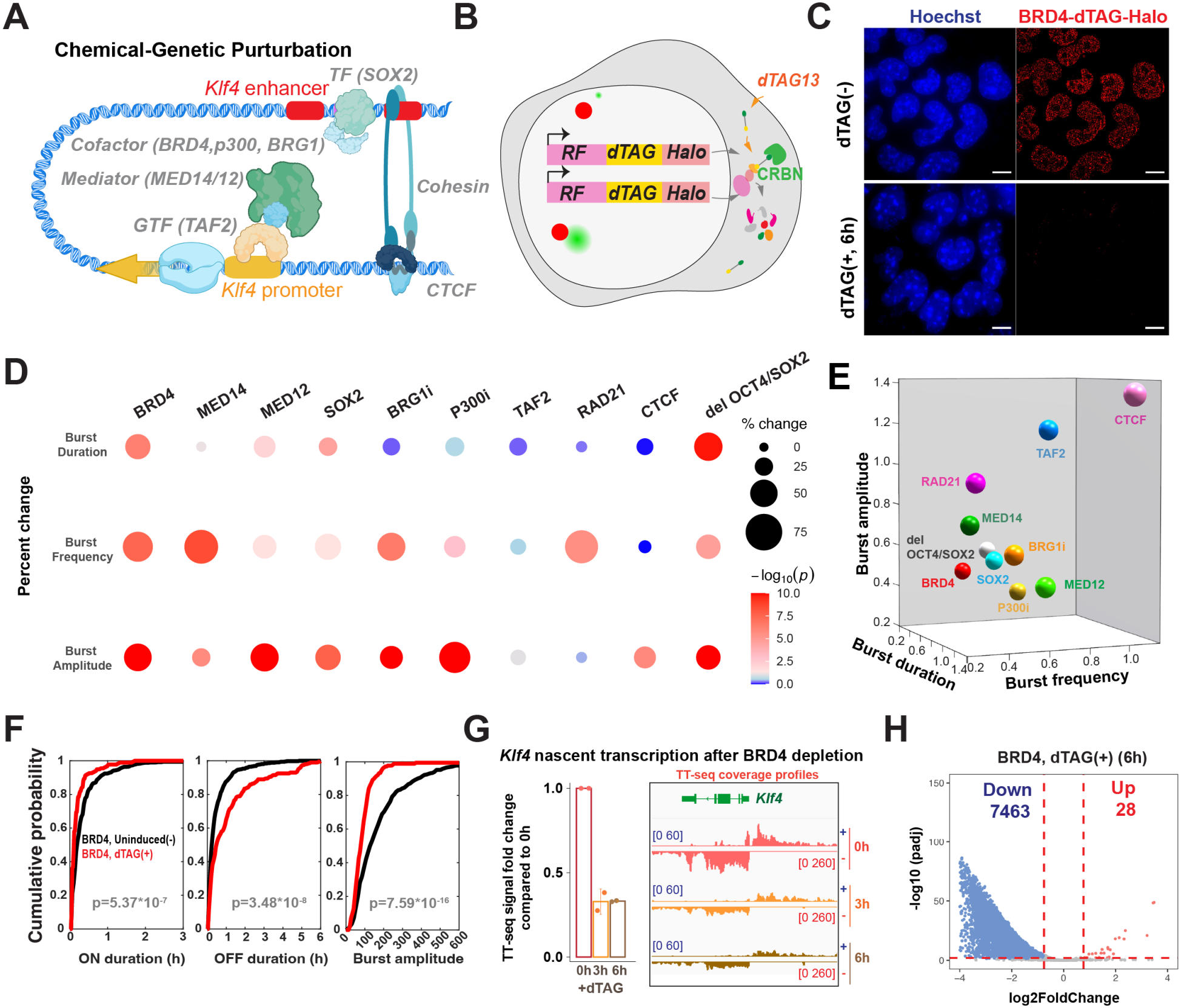
Chemical-genetic perturbation of key regulatory factors reveals distinct control of transcription bursting kinetics. **A)** Schematic of rapid degradation of endogenous regulatory factors (RF) using the dTAG degron approach. RFs were also fused with HaloTag for live-cell imaging experiments. **B)** Key RFs examined in this study represent distinct stages of enhance-mediated transcription regulation, including lead TF (SOX2), cofactors (BRD4, p300, BRG1), Mediator subunits (MED14, MED12), general transcription factor (TAF2), and architectural proteins (RAD21, CTCF). **C)** Representative images of uninduced and dTAG-treatment conditions for BRD4-dTAG-HaloTag cell line, demonstrating acute and highly potent protein degradation. **D)** Effects of acute regulatory factor depletion, pharmacological inhibition, and OCT4/SOX2 enhancer motif deletion (del OCT4/SOX2) on transcription bursting duration (ON time), frequency (inverse of OFF time), and burst amplitude. Data for each RF was normalized to the uninduced or untreated controls. Complete sample size information is provided in Table S7. Statistical significance was generated from Kolmogorov-Smirnov tests (two-sided) between pooled control and treatment populations. **E)** 3D projection plot of normalized burst parameters showing clustering of regulatory perturbations with similar functional effects. **F)** Cumulative frequency for burst ON time, OFF time and amplitude distributions (pooled) in uninduced (n = 67) and BRD4-depleted (n = 41 cells) populations. **G)** TT-seq analysis at the *Klf4* locus following BRD4 degradation, shown by bar plot quantification (n = 2 replicates) and genome browser view. **H)** TT-seq volcano plot demonstrating global downregulation of nascent transcription following acute BRD4 degradation.

Quantitative analysis revealed that *trans* factors differentially regulated burst kinetics. Specifically, burst frequency was the most affected parameter, with depletion of SOX2, p300, BRD4, MED14, MED12, and RAD21 significantly increasing OFF time, indicative of reduced burst frequency (**Fig. 2D-E, S4A-D**). In contrast, burst duration (ON time) was comparatively more resistant to perturbation (*44*)(**Fig. 2E, S4B-D**). Burst amplitude was also broadly affected, decreasing significantly after depletion or inhibition of six of the nine factors (SOX2, p300, BRD4, MED14, MED12 and BRG1) and not changing significantly after RAD21, TAF2 or CTCF depletion (**Fig. 2D-E, S4B-D**). The limited role of certain regulators (e.g., TAF2, CTCF) may reflect gene- or cell type-specific regulatory mechanisms(*45*, *46*). Although no single perturbation fully phenocopied enhancer deletion (**Fig. 1F**), perturbation of TFs and coactivators (SOX2, BRD4, Mediator) more closely recapitulated enhancer deletion (**Fig. 2D-E**), with BRD4 depletion potently impairing *Klf4* burst frequency, duration, and amplitude (**Fig. 2F)**.

To independently quantify transcriptional output following perturbations, we performed Transient Transcriptome Sequencing (TT-Seq)(*47*) (**Fig. S5A**). Consistent with live-cell imaging, depletion of MED14, BRD4, and SOX2 strongly reduced nascent *Klf4* transcription (**Fig. 2G, Fig. S5B**), whereas cohesin and CTCF had mild effects (**Fig. S5B**). Transcriptome-wide, spike-in normalized TT-seq further identified BRD4 as a global regulator of nascent transcription, with 7,463 genes significantly down-regulated upon depletion (**Fig. 2G-H, Fig. S5C-D**) consistent with its role as a broadly acting coactivator (*48*). In contrast MED14 and SOX2 depletion affected a few hundred genes (**Fig. S5C-E**). Across perturbations, transcriptional changes correlated more strongly with burst frequency (r = 0.84) and amplitude (r = 0.68) but weakly with burst duration (r = 0.37**, Fig. S5F**). Taken together, these results identified BRD4, among a few others, as a key regulator of distal enhancer-driven transcriptional bursting.

### BRD4 transcriptional hubs dynamically associate with the *Klf4* distal enhancer and potentiate transcriptional bursting (Fig. 3, S6-9)

Given that BRD4 regulates both *Klf4* bursting parameters and genome-wide nascent transcription (**Fig. 2F-H**), we examined its nuclear abundance and spatial distribution(*36*, *49*) in single living cells leveraging our endogenous HaloTag knock-in strategy (**Fig. 2A**). Compared to highly abundant, diffusively distributed TFs (SOX2) and architectural proteins (CTCF), BRD4 and several other co-factors (e.g., MED14, and MED12) expressed at much lower levels (**Fig. S6A-C**) and organized into locally concentrated, sub-diffraction- to diffraction-sized nuclear puncta, hereafter termed hubs (**Fig. 3A**, **Fig. S6C**). These coactivators contain intrinsic disordered regions (IDRs) (**Fig. S6D**), consistent with their predicted ability to assemble higher-order structures through multivalent interactions(*29*, *30*).

**Fig. 3:**
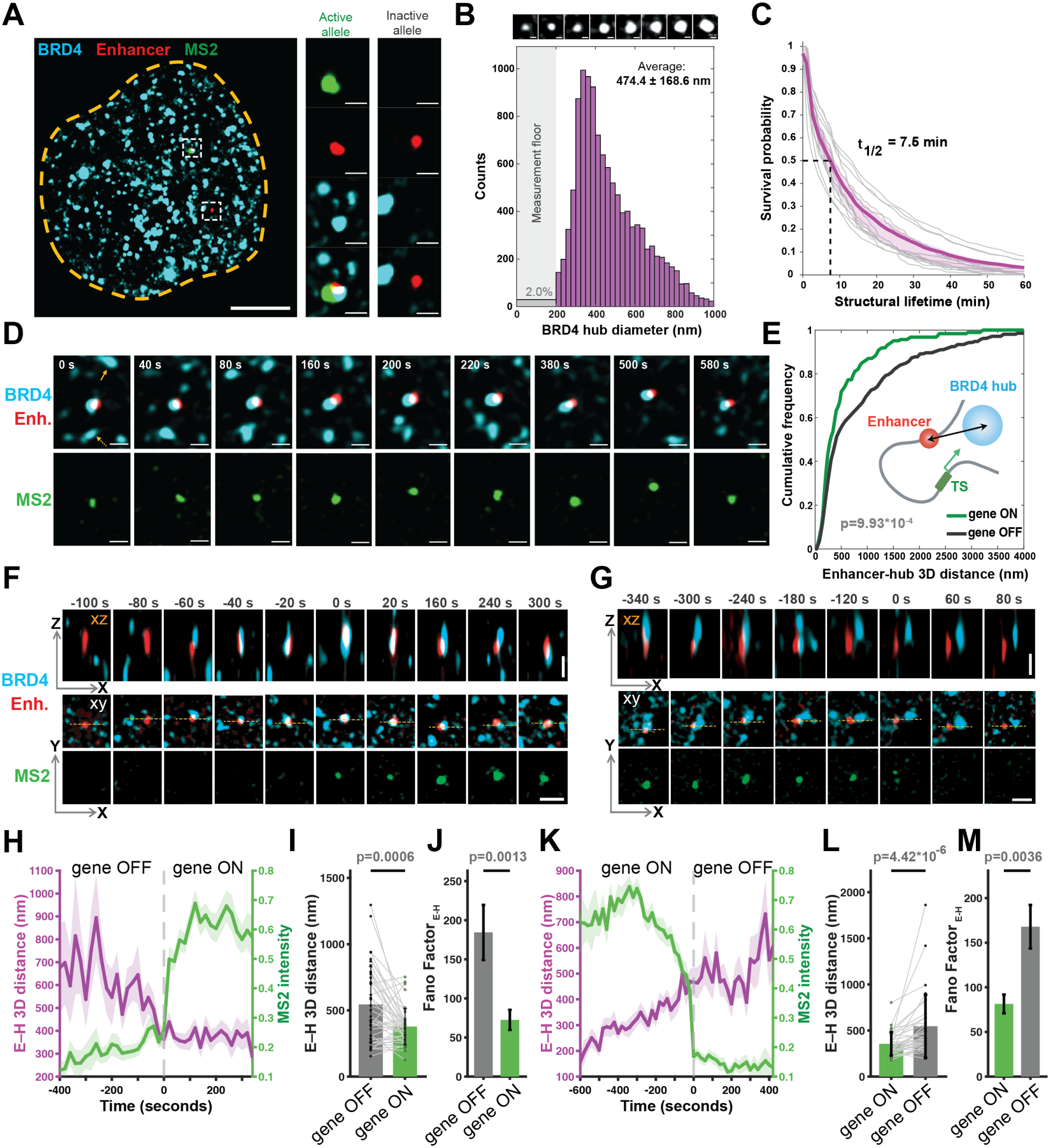
Dynamic BRD4 hubs associate with the enhancer and facilitate transcription bursting: **A)** Live-cell three-color super-resolution SIM imaging of *Klf4* enhancer (SNAP-tag-JF552), nascent transcripts (MS2-MCP-mStaygold), and endogenous BRD4 hubs (HaloTag-JF646). Inset demonstrates the spatial proximity of BRD4 hub with the enhancer and gene transcription site in the active allele while the inactive allele has no BRD4 hub in immediate proximity. Scale bars of whole cell and inset images represent 5 μm and 500 nm, respectively. **B)** Histogram of individual BRD4 hub size (Feret’s diameter, n=11765 hubs from 170 cells). Insets show individual hubs spanning a wide range of size. Scale bar, 200 nm. **C)** Survival probability of structural lifetimes of individual BRD4 hubs (n=6384 hub tracks over 14 cells). **D)** Representative three-color live cell tracking of the enhancer neighborhood during transcription bursting for ∼ 10 minutes. Hubs marked by solid and dotted yellow arrows represent the secondary and tertiary hubs near the enhancer. Scale bars, 500 nm. **E)** Cumulative frequency of enhancer-BRD4 hub 3D distances corresponding to transcriptionally active (gene ON, n=185 cells) and transcriptionally inactive (gene OFF, n=212 cells) states. Kolmogorov-Smirnov test (two-sided) test was performed for statistical comparison. **F, G)** Representative time-lapse images showing the dynamic interaction of the enhancer with neighboring BRD4 hubs during burst initiation **(F)** and burst termination **(G)**. The middle row denotes the top view (xy), the top row denotes the cross-sectional view (xz) with sections taken along the dotted lines in the second row. Scale bars, 500 nm. **H, K)** Temporal trajectories of enhancer-BRD4 hub 3D distance (magenta) and normalized MS2 intensity (green) during burst initiation (n= 41) (**H**) and burst termination (n= 41). (**J**). Data is shown as mean ± SEM. **I, L)** Paired comparison of enhancer-BRD4 hub 3D distance between the inactive (gene OFF) and active state (gene ON) performed on single cells undergoing burst initiation (**I**) or burst termination (**L**). **J, M)** Fano factor analysis of enhancer-BRD4 hub association during burst initiation (**J**) and burst termination (**M**). Wilcoxon signed rank test was performed for pairwise statistical comparison between inactive and active states.

To accurately resolve and quantify these structures in living cells, we performed super-resolution SIM imaging (*50*), achieving a lateral resolution of ∼120 nm (**Fig. S7A,C**). Calibration using fluorescent beads of known size under the same acquisition and analysis pipeline established a lower limit of reliable size quantification of ∼200 nm for 647nm channel. Structures below this threshold (∼2% for BRD4 hubs) were excluded from quantitative size analysis (**Fig. 3B**, **Fig. S7B**).BRD4 formed irregularly shaped nuclear hubs with an average diameter of ∼474 ± 169 nm (**Fig. 3A, 3B, Fig. S8A**), consistent with a previous report(*28*). Quantitative imaging analysis further revealed that BRD4 hubs were relatively stable with a structural half-life of ∼7.5 minutes and a mean lifetime of ∼14.2 min (**Fig. 3C**, **Fig. S8B-C**), on the timescale of transcription bursts.

Multi-color live-cell SIM imaging revealed multiple BRD4 hubs surrounding the *Klf4* enhancer (**Fig**. **3A**). Quantitative 3D center-to-center distance analysis showed that the nearest (first-ranked) BRD4 hub was selectively associated with the enhancer during active transcriptional bursting (median distance ∼290 nm), whereas the second- and third-ranked hubs remained ∼0.8 to ∼1.3μm away (**Fig. 3E, Fig. S8J**). To determine whether this selective association exceeded that expected by chance, we compared each enhancer locus with 20 random positions in the same nucleus. BRD4 hubs were markedly enriched within 300 nm of the enhancer (median 38% vs 1.5% at random positions, **Fig. S8D**), and the nearest hub was significantly closer to the enhancer than to random positions (**Fig. S8E**). Moreover, this spatial enrichment was more pronounced during active transcription (**Fig. S8F**). Live cell imaging demonstrated the most proximal hub persisted for several minutes during bursting (**Fig. 3D, Supplementary Movie S2**) but became spatially uncoupled from the enhancer upon transcriptional inactivation (**Fig. 3A)**. Even in individual long bursts (> 10 min), the most proximal hub can persist for the entire duration of the burst (**Fig. S8G-H**). In contrast, distal hubs showed no appreciable enhancer association and frequently underwent dissolution (**Fig. 3D, Fig. S8I, K, L**). Together, these observations suggest that the distal enhancer is selectively coupled to a single proximal BRD4 hub for transcriptional burst activation.

We next tracked BRD4 hub dynamics during transitions between transcriptional inactive (OFF) and active (ON) states. During the OFF state, BRD4 hubs remained spatially distant from the enhancer, exhibiting large and variable hub-enhancer separations (**Fig. 3F-G, Supplementary Movie S3**). Prior to burst initiation, a proximal BRD4 hub approached the enhancer, with an increased spatial proximity and reduced variability during the burst (**Fig. 3F,H,I, J, Fig. S9A**). Cross-correlation analysis of MS2 intensity and enhancer-hub 3D distance within each trajectory revealed that increased hub proximity preceded the rise in MS2 intensity in ∼80% trajectories, with a median temporal lead of 86 s (**Fig. S9B**).This behavior was unique to the nearest hub, whereas no coordination with bursting was found for more distant hubs (**Fig. S8K-L**). Conversely, burst termination (ON to OFF transition) was characterized by a reciprocal process: the proximal hub progressively dissociated from the enhancer and returned to an OFF-state configuration characterized by increased spatial variability (**Fig. 3G**, **3K-M**). Together, these results reveal a dynamic and reversible spatial association between the spatially proximal BRD4 hub and the *Klf4* enhancer to coordinate transcriptional bursting.

### Distinct mechanisms regulate enhancer-proximal BRD4 hubs (Fig. S10-13)

We next investigated mechanisms underlying the spatial association between BRD4 hubs and the distal enhancer. CRISPR-mediated deletion of the OCT4/SOX2 composite binding site significantly reduced enhancer-associated BRD4 hubs without affecting the total number of nuclear BRD4 hubs (**Fig. S10A-C)**, indicating that enhancer-bound pioneer TFs OCT4 and SOX2 promoted local BRD4 hub association. Notably, such reduction in enhancer-hub association was evident during active transcription (KS p = 0.00018), with no significant difference detected in the OFF state (KS p = 0.19; **Fig. S10D-E**), indicating that enhancer-bound OCT4/SOX2 facilitate BRD4 hub spatial association primarily during transcription.

Because OCT4/SOX2 composite site deletion abolishes local chromatin accessibility(*34*), we next examined whether chromatin remodeling contributes to hub behavior. Inhibiting SWI/SNF ATPase BRG1 markedly decreased chromatin accessibility (**Fig. S10F)** and led to a global reduction of nuclear BRD4 hubs (**Fig. S10G**), accompanied by increased separation between the remaining BRD4 hubs and the *Klf4* enhancer (**Fig. S10H-I**, without altering total BRD4 protein levels (**Fig. S10J**). Similarly, inhibition of BRD4 bromodomains with JQ1 (*51*) or histone acetylation with A-485(*52*) led to a widespread dissolution of BRD4 nuclear hubs (**Fig. S11A-C**), leaving a few enlarged hubs distant from the *Klf4* enhancer (**Fig. S11D-E**) while preserving overall BRD4 abundance (**Fig. S11F**). These results indicate that both chromatin accessibility and chromatin binding are required for BRD4 hub assembly and/or maintenance, in agreement with recent imaging studies(*53*, *54*).

These observations together suggest that enhancer-bound TFs (OCT4 and SOX2) cooperate with chromatin remodeling and modification to establish an accessible and permissive enhancer environment that promotes local BRD4 hub association. Consistent with this model, acute SOX2 depletion significantly reduced chromatin accessibility and the recruitment of both BRG1 and BRD4 to the *Klf4* enhancer and other regulatory regions (**Fig. S12A-F)**.

Finally, we asked whether Mediator, another major burst regulator, influences BRD4 hubs. In contrast to the above perturbations, acute depletion of Mediator core subunit MED14 had little effect on chromatin accessibility, BRD4 chromatin occupancy, enhancer-proximal BRD4 hubs, global hub number, or total BRD4 protein levels (**Fig. S13A-G**). These results suggest a hierarchical relationship in which BRD4 hub-enhancer association occurs downstream of core TF-mediated enhancer activation but is largely independent of Mediator scaffolding.

### Transient enhancer-promoter proximity precedes transcriptional burst initiation (Fig. 4, S14-17)

To determine how the *Klf4* distal enhancer engages the promoter to initiate transcriptional bursting in single living cells, we generated cells with biallelic labeling of the endogenous *Klf4* enhancer and promoter using orthogonal *tetO* and *tetO* mutant arrays(*55*), with the mutant *tetO* array inserted ∼1 kb upstream of the *Klf4* transcription start site (**Fig. 4A, Fig. S14A**). Live-cell imaging revealed two distinct loci in close spatial proximity that underwent highly dynamic cycles of transient approach and separation (**Fig. 4A-B, Fig. S14B),** with both loci detected in ∼96% of frames (**Fig. S15A-B**). The 3D enhancer-promoter distance followed a unimodal distribution, with a mean separation of ∼306 nm (**Fig. 4C**). To account for the apparent separation caused by localization uncertainty (**Fig. S7C**), we operationally defined enhancer-promoter proximity as a measured distance ≤ 120 nm, capturing ∼95% of label pairs whose centroids coincide (Monte Carlo median ∼47 nm, 95th percentile ∼117 nm, Methods). Our current estimate accounts only for localization and registration error and excludes additional positional variance which can potentially arise from the physical size of the genomic labels. Strikingly, we found that the enhancer-promoter contacts lasted on the timescale of seconds and were separated by variable off-contact intervals (**Fig. 4B, Fig. S14C-D**), substantially shorter than transcriptional bursting (∼tens of minutes).

**Fig. 4:**
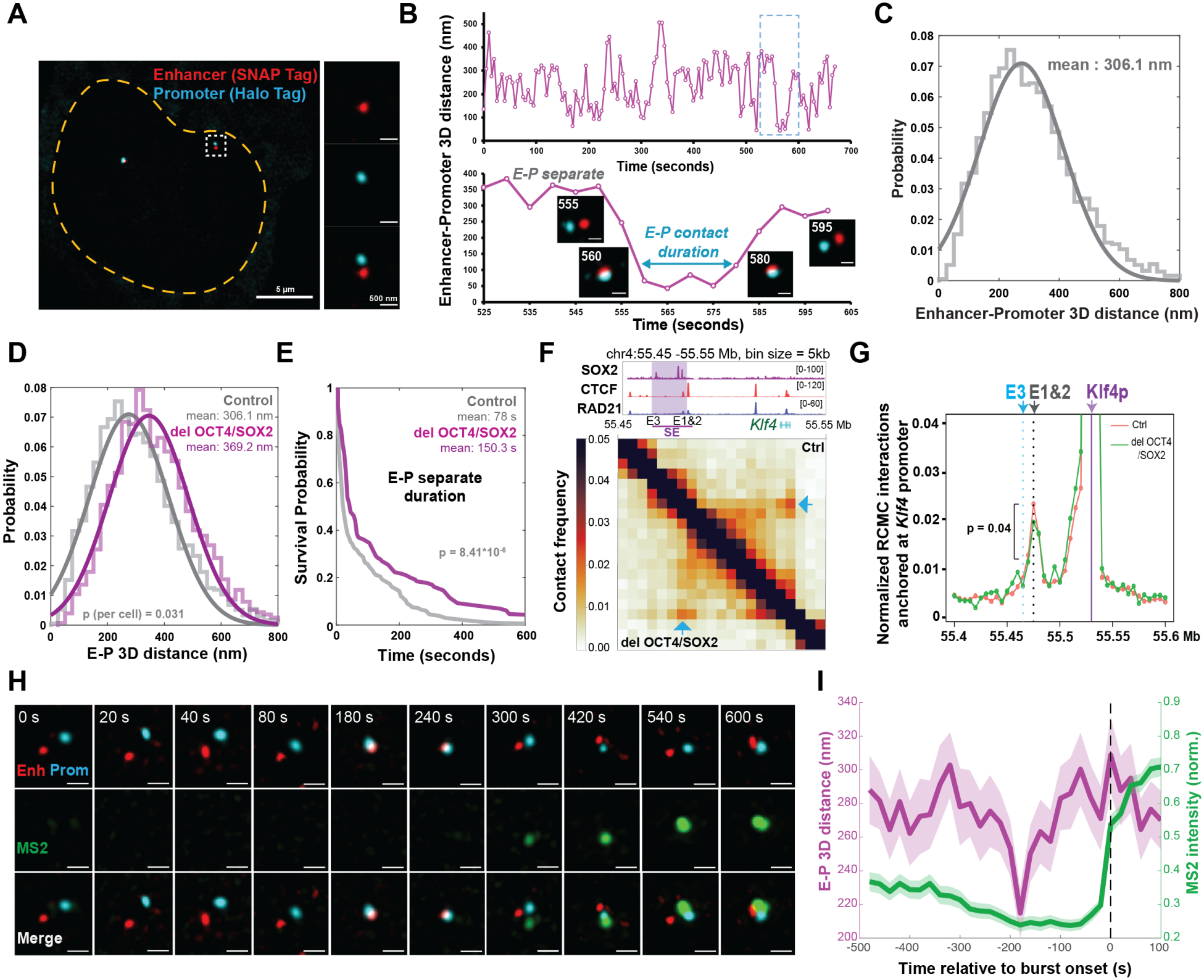
Transient enhancer-promoter proximity procedes transcription bursting. **A)** Representative live-cell image of endogenous labeling of the *Klf4* enhancer (SNAP-tag JF552) and promoter (HaloTag, JF646). Inset shows one enhancer-promoter pair. Scale bars, 5 μm and 500 nm for whole cell and inset images respectively. **B)** Representative trajectory tracking the enhancer-promoter 3D distance over time. The temporal range highlighted by dotted box is expanded below to demonstrate a transient enhancer-promoter contact event. Scale bars, 200 nm. **C)** Probability density function distribution of enhancer-promoter 3D distances (n=3691 measurements from 29 cells). **D)** Overlaid 3D distance probability density functions of parental (3691 measurements from 29 cells) and del OCT4/SOX2 motif-deleted cells (2790 measurements from 19 cells). Statistical significance was assessed using Student’s t-test for per-cell averages. **E)** Survival probability curves of the enhancer-promoter separation in the parental and OCT4/SOX2 motif-deleted cells. KS test was used for statistical comparison. **F)** RCMC contact map for the *Klf4* locus in parental (control, top half) and OCT4/SOX2 motif-deleted (bottom half), **G)** Normalized RCMC interactions anchored at *Klf*4 promoter showing reduced enhancer-promoter interactions following OCT4/SOX2 motif-deletion (green line). Statistical significance was determined using a two-tailed paired t test. **H)** Representative three-color time-lapse imaging showing the dynamic interaction of enhancer (red) and promoter(cyan) preceding the burst (green) initiation. Scale bars, 500 nm. **I)** Temporal trajectories of enhancer-promoter 3D distance and normalized MS2 intensity aligned to burst initiation (n=75 burst initiation trajectories from 46 cells). Data show mean ± SD.

We then examined whether perturbations affecting bursting also alter enhancer-promoter interactions. Deletion of the composite OCT4/SOX2 motif in *cis* significantly increased the 3D enhancer-promoter distance (from ∼306 nm to ∼369 nm) (**Fig. 4D**), reduced contact frequency (**Fig. 4E**), and modestly shortened contact duration (**Fig. S14E**). High-resolution Region Capture Micro-C (RCMC)(*56*) recapitulated chromatin architecture observed in deeply sequenced Micro-C **(Fig. S16A-C)** and confirmed a significant attenuation of *Klf4* enhancer-promoter contact following OCT4/SOX2 motif deletion (**Fig. 4F-G, S16D-E**). To identify which downstream *trans* factors could mediate such enhancer-promoter interactions, we acutely depleted SOX2, MED14, and BRD4, whose perturbation most strongly reduced *Klf4* transcription (**Fig. 2E, S5B**). Surprisingly, depletion of SOX2 or MED14 alone did not measurably alter *Klf4* enhancer-promoter separation or interaction dynamics, as assessed by both live-cell imaging (**Fig. S14F-G**) and RCMC **(Fig. S16F-H**). By contrast, BRD4 depletion partially resembled enhancer disruption (**Fig. S14H**). These results suggest that enhancer-promoter 3D distance and dynamics are regulated by the collective action of multiple enhancer-associated factors rather than a single downstream component.

Because of the temporal mismatch between enhancer–promoter communication (∼seconds) and transcriptional burst (∼tens of minutes) (**Fig. 1D**), we aligned enhancer–promoter trajectories to the inferred time of transcriptional initiation. Based on the estimated RNA polymerase II elongation rates (∼1.5–2.5 kb/min)(*57–59*) and the ∼4 kb genomic distance between the transcription start site and the MS2 insertion cassette, we estimated a ∼100–160 seconds delay between transcription initiation and MS2 signal detection. Notably, time-synchronized analysis revealed a transient decrease (>25%) in enhancer-promoter distance preceding burst onset, with the minimum distance occurring near the predicted initiation time (**Fig. 4H-I, Fig. S17C**). To test whether this transient decrease could arise by chance, we generated two controls by randomizing burst onsets within each trajectory and pairing MS2 with enhancer-promoter traces from other cells. The pre-onset distance minimum was the only feature that fell outside the 95% range of both controls (*p* = 0.039 and *p* = 0.002; Fig. **S17A-B**). Across single bursts, 65% (49/75) were preceded by an enhancer-promoter encounter within 120 nm (median lag ∼200 s to onset; **Fig. S17D-G**).These findings indicate that transient enhancer-promoter proximity, rather than sustained physical contact, precedes transcriptional activation.

### Enhancer-promoter proximity promotes dynamic BRD4 hub positioning, which preferentially associates with the promoter during active burst (Fig. 5, S18-21)

To investigate how BRD4 hubs coordinate enhancer–mediated transcriptional bursting, we developed a four-color live-cell super-resolution imaging platform that simultaneously visualizes BRD4 hubs (protein), the endogenous enhancer and promoter (DNA), and nascent transcripts (RNA) in living cells (**Fig. 5A**).

**Fig. 5:**
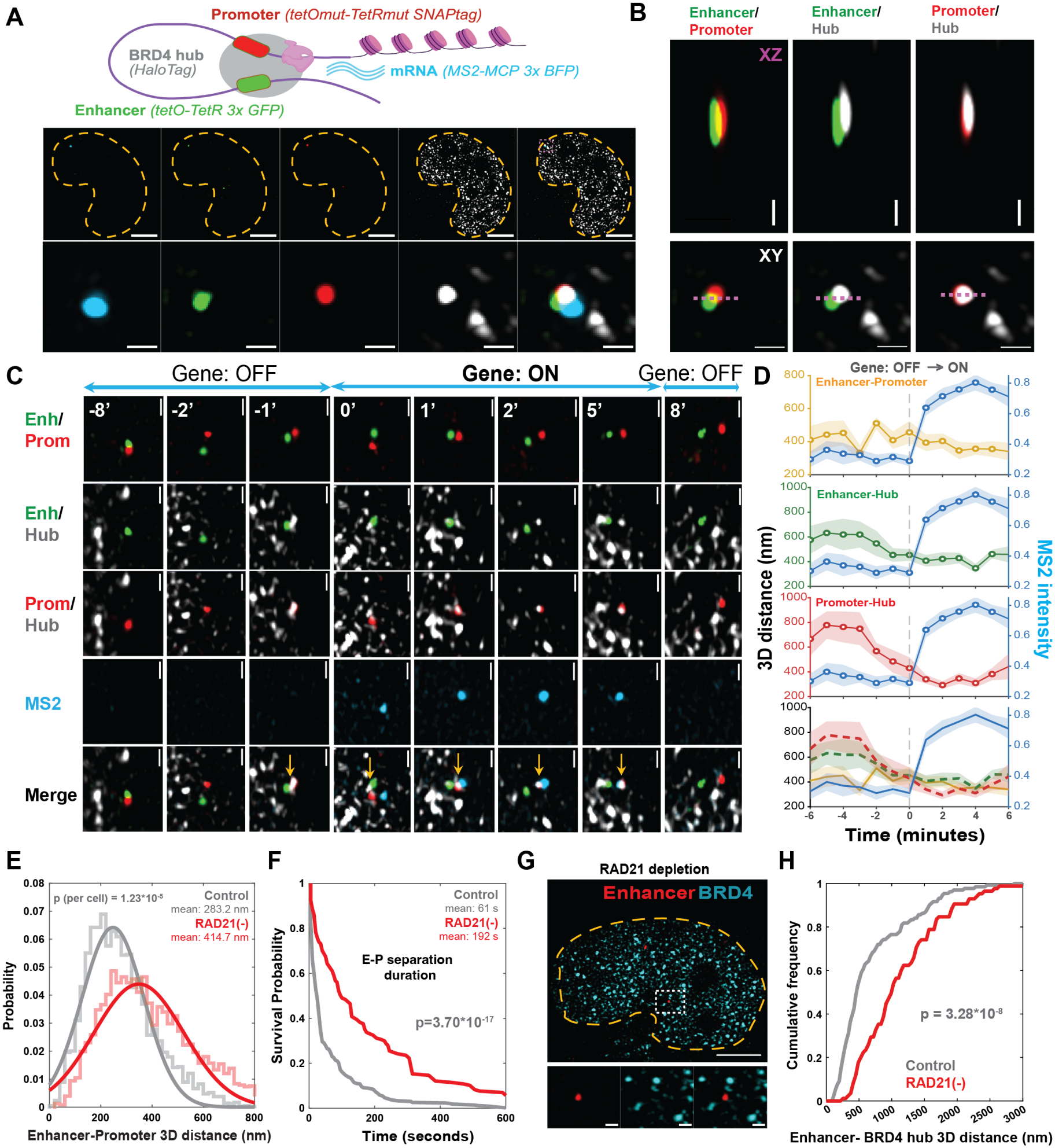
Live-cell super-resolution imaging reveals the spatiotemporal dynamics of distal enhancer, target promoter, and BRD4 hubs during transcription bursting. **A)** Schematic of four-color live-cell labelling strategy for the distal enhancer (tetO-TetR-3x GFP), target promoter (tetOmut-TetRmut-SNAP-Tag), endogenous BRD4 hubs (HaloTag), and nascent transcripts (MS2-MCP-3x BFP). Representative maximum intensity projection showing the enhancer (green), promoter (red), BRD4 (white), and the transcription site (blue). Insets show individual channels with the merged image highlighting their spatial association. **B)** Pairwise associations of 1) enhancer-promoter, 2) enhancer-hub, and 3) promoter-hub visualized in 3D. Lower row is the top view (XY) and top row is the cross-sectional view (XZ). Scale bars, 500 nm. **C)** Representative four-color time course imaging tracking the spatiotemporal association among enhancer/promoter/BRD4 hubs throughout the transcription burst. Arrows indicate the BRD4 hub preferentially associated with the promoter during active bursting. **D)** Pairwise 3D distances averaged over multiple cells during burst initiation (OFF → ON transition), n=24. Paired MS2 intensity (normalized) is plotted along the right axis. Data shows Mean ± SEM. **E)** Probability density distributions of enhancer-promoter 3D distances in parental (4258 measurements from 23 cells) and RAD21 depletion (3851 measurements from 26 cells). **F)** Survival probability curves of the enhancer-promoter separation in parental and corresponding RAD21-depleted cells. **G)** Representative image showing the BRD4 hub organization in RAD21-depleted cells. Inset shows no appreciable BRD4 hub immediately adjacent to the enhancer. **H)** Cumulative frequency distribution of enhancer-BRD4 hub 3D distances in control (n=132) and RAD21-depleted (n= 85) cells. Scale bars, 5 μm and 500 nm for whole-cell and inset images, respectively. Kolmogorov-Smirnov test (two-sided) was performed for statistical analysis.

We first examined the spatial organization of BRD4 hubs relative to the enhancer and promoter. During transcriptionally inactive states, BRD4 hubs were generally separated from both regulatory elements (**Fig. S18A-B**). As transcription became active, BRD4 hubs localized close to both the enhancer and promoter (**Fig. 5A-B, Fig. S18A-B**). We then quantified the pairwise spatial associations of this multimodal architecture. BRD4 hub-enhancer and hub-promoter distances were strongly correlated (r∼0.8, **Fig. S18C**), consistent with a shared BRD4 hub engaging both regulatory elements **(Fig. 5A-B)**. By contrast, neither measurement correlated strongly (r∼0.3) with enhancer-promoter distance **(Fig. S18D-E)**, suggesting that BRD4 hub positioning more closely predicts regulatory activity than enhancer-promoter proximity.

To resolve the temporal sequence of these interactions, we optimized long-term live-cell imaging conditions to continuously follow BRD4 hubs, enhancer, promoter, and nascent transcripts across multiple bursting cycles while minimizing photobleaching, phototoxicity, and the disruption of *Klf4* transcription (**Fig. S19A-E; Methods**). Time-resolved imaging uncovered an ordered sequence of events during bursting initiation. Before transcription, BRD4 hubs remained spatially distant from both enhancer and promoter (**Fig. 5C-D, Fig. S20A**). Following a transient increase in enhancer-promoter proximity, BRD4 hubs dynamically positioned adjacent to the enhancer and promoter (**Fig. 5C-D, Fig. S20A-B**). Upon transcription activation, BRD4 hubs remained more closely and persistently associated with the promoter, while they could transiently separate from the enhancer (**Fig. 5C-D, Fig. S20B-D**). Accompanying burst termination, BRD4 hubs gradually disengaged from the local enhancer-promoter neighborhood, returning the locus to its inactive state **(Fig. 5C, Fig. S20E-F, Supplementary Movie S4)**.

Consistent with this temporal progression, both BRD4 hub-enhancer and BRD4 hub-promoter distances exhibited an inverse relationship (R∼ -0.7) with burst activity during burst initiation and termination (**Fig. S20G-I**). Together, these findings support BRD4 hubs as an intermediate mechanism to temporarily link transient enhancer-promoter communication to sustained transcriptional burst activation.

### Cohesin and enhancer-intrinsic mechanisms cooperatively establish a transcription-permissive chromatin topology

Because transient enhancer-promoter proximity preceded BRD4 hub assembly and burst activation (**Fig. 5D, Fig. S20A**), we next asked how chromatin architecture contributes to this process. Given cohesin’s role in promoting *Klf4* bursting frequency (**Fig. 2D-E**)(*16*, *60*), we acutely depleted cohesin subunit RAD21, which significantly increased the *Klf4* enhancer-promoter 3D distance (∼ 414nm, **Fig. 5E, Fig. S21A, Supplementary Movie S5**), reduced enhancer-promoter contact frequency (**Fig. 5F)**, and increased the separation between BRD4 hubs and *Klf4* enhancer (**Fig. 5G-H**), consistent with a previous live-cell imaging study at the Sox2 locus(*31*). These results indicate that cohesin helps establish a chromatin topology permissive for enhancer-promoter communication and BRD4 hub association.

Because deletion of OCT4/SOX2 binding motif similarly impaired enhancer-promoter communication (**Fig. 4D-E**), we next asked whether enhancer-intrinsic mechanisms and cohesin acted additively or cooperatively. Enhancer deletion did not impact cohesin binding (**Fig. S21B**), whereas cohesin depletion did not alter enhancer accessibility (**Fig.S21C**), indicating mechanistically independent pathways. However, combined perturbation further increased the mean enhancer-promoter distance, indicating functional cooperativity from both pathways (**Fig. S21A, D**). Across all perturbation conditions, enhancer–promoter distance positively correlated with enhancer–BRD4 hub separation. Perturbations that disrupted enhancer-promoter proximity also displaced BRD4 hubs farther from the enhancer, whereas perturbations that preserved enhancer-promoter proximity maintained BRD4 hub association (**Fig. S21E**). Together, these findings suggest that cohesin-mediated chromatin organization and enhancer-intrinsic regulatory mechanisms cooperatively establish a permissive chromatin topology that promotes BRD4 hub association with regulatory chromatin.

### A dynamic hub interaction network relays regulatory information from enhancer to promoter (Fig. 6, S22-23)

Because TFs and associated chromatin remodelers promote BRD4 hub formation (**Fig. S10A-H**) whereas depletion of the Mediator core subunit MED14 does not (**Fig. S13D-E**), we hypothesized that BRD4 hub functions upstream of Mediator recruitment during enhancer activation. To visualize this process, we generated dual CRISPR knock-in cell lines labeling endogenous BRD4 (HaloTag) and MED14 (mScarlet), together with *Klf4* enhancer, promoter, and transcriptional activity (**Fig. 6A**). Despite its much lower nuclear concentration (**Fig. S6B**), MED14 forms locally concentrated hubs (∼452 ± 178 nm diameter)(**Fig. S22A,C**), consistent with previous reports(*27*, *28*, *31*). Live-cell, multicolor imaging revealed substantial spatial colocalization between BRD4 and MED14 hubs: ∼54% of BRD4 hubs colocalized with MED14, while ∼67% of MED14 hubs associated with BRD4 (**Fig. 6A-C**). Like BRD4, several MED14 hubs localize near the *Klf4* enhancer, and this proximity positively correlates with bursting activity (**Fig. S22A,B**), suggesting that both BRD4 and MED14 hubs contribute to a shared higher-order regulatory compartment.

**Fig. 6:**
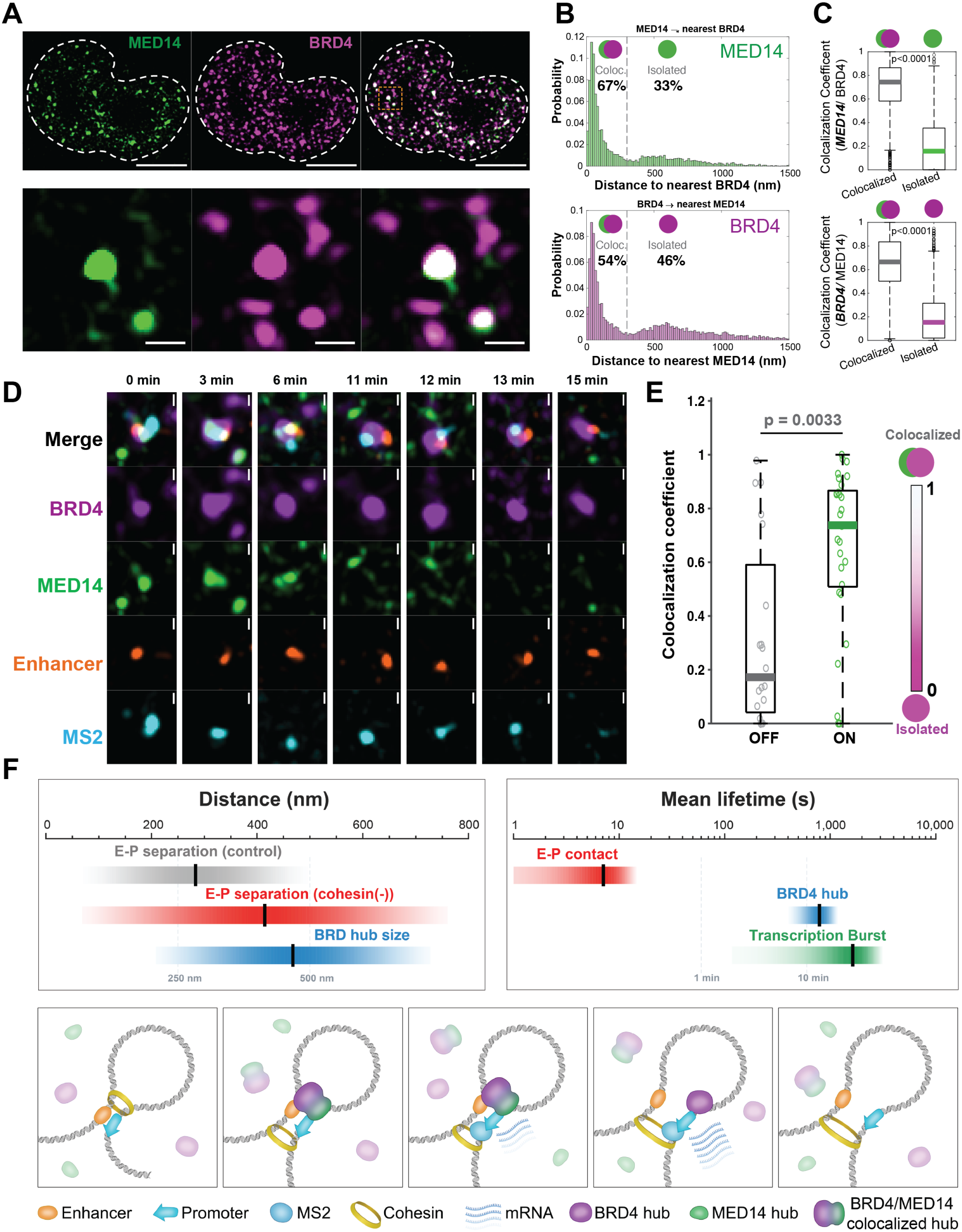
A dynamic hub-relay model of distal enhancer-driven transcription bursting. **A)** Representative live-cell image of endogenous BRD4 (HaloTag) and Mediator (MED14-mScarlet) labeling reveals two distinct populations of hubs: colocalized BRD4-MED14 hubs and isolated BRD4 or MED14 hubs. Inset highlight representative examples. **B)** Quantification of colocalized and isolated BRD4 (4966 hubs from 46 cells) and MED14 (3872 hubs from 46 cells) hub populations. **C)** Degree of BRD4-MED14 colocalization quantified by the Mander’s colocalization coefficient. **D)** Representative four-color timelapse live-cell imaging of BRD4 (magenta) and MED14 (green) hubs near the *Klf4* enhancer (orange) during gene bursting (MS2 blue) demonstrate colocalized hubs proximal to the enhancer during transcriptional bursting. **E)** Quantification of BRD4-MED14 colocalization in the primary transcriptional hub during transcriptional active (ON) and inactive (OFF) states using Manders coefficient (n = 20 for ON and 29 cells for OFF states, Student’s t-test (2-sided) is used for statistical comparison. **F)** BRD4 hubs act as spatiotemporal bridges to sustain transcriptional bursting. Spatial comparison of average enhancer-promoter (E-P) separation, under control and cohesin-depleted conditions, relative to BRD4 hub diameter, demonstrates that a single hub is sufficiently large to span the intervening E-P gap (top left). Temporal comparison of key events show E-P contacts are too short-lived, while BRD4 hubs persist two orders of magnitude longer, closely mirroring the duration of transcription bursts (top right). Proposed mechanistic life cycle of a transcription burst: Cohesin-mediated chromatin looping transiently brings the enhancer proximal to the promoter (i), and the resulting local enrichment of acetylated chromatin mediates assembly of a colocalized BRD4/MED14 hub proximally (ii). The hub bridges the residual gap and licenses Pol II loading to initiate bursting (iii). As MED14 gradually disperses and the enhancer disengages, the BRD4 hub remains anchored to the promoter to sustain RNA output (iv) until eventual hub dissolution terminates the burst (v).

Quantitative imaging analysis further revealed distinct behaviors of the two hub populations. Nearly 87% of bursting cells featured a proximal BRD4 hub (< 1,000 nm), which was associated with increased burst amplitude, compared to ∼66% of bursting cells with a proximal MED14 hub (**Fig. S22D-F**). Before transcription, the most proximal hub to the enhancer (primary) typically contained BRD4 alone. Burst initiation accompanied robust MED14 recruitment and colocalization into the primary BRD4 hub (**Fig. 6D-E, Fig. S23A**), whereas both secondary and tertiary hubs demonstrated low levels of MED14-BRD4 colocalization (**Fig. S23B**). During active bursting, BRD4 hubs remained more closely associated with the promoter-promoter neighborhood, whereas MED14 hubs underwent transient engagement with the enhancer, followed by gradual dissociation (**Fig. S22G-I**). These results indicate a compositional hub transition in which BRD4 forms a relatively stable regulatory scaffold that dynamically recruits the MED14 hub during transcriptional activation.

Despite their frequent colocalization, a significant fraction of BRD4 and MED14 hubs did not colocalize (**Fig. 6B**), and those colocalized hubs showed partial overlap (**Fig. 6C**), indicating organizational and functional heterogeneity. Consistent with their distinct regulatory functions, including pTEFb for BRD4(*61*) and different Mediator subunits for MED14, disruption of BRD4 hubs by JQ1 or inhibition of p300 or BRG1 broadly reorganized the MED14 hub landscape (**Fig. S23C-D**), whereas converse MED14 depletion had little effect on BRD4 hub organization (**Fig. S13D-F**). These results demonstrate that MED14 hubs act downstream of BRD4 hubs, suggesting a directional flow of regulatory information within the hub architecture.

Together, these observations support a model in which the residual 3D space between *Klf4* enhancer and promoter is populated by a dynamic network composed of heterogeneous and functionally distinct transcriptional hubs. Rather than requiring sustained enhancer-promoter contact, this hub network could relay regulatory information from the distal enhancer to the promoter through coordinated and dynamic hub interactions, culminating in RNA polymerase II recruitment and transcriptional bursting (**Fig. 6F**).

## Discussion

In this study, by integrating endogenous genome engineering, multiplexed super-resolution live-cell imaging, and extensive genetic-chemical perturbations, we elucidated the temporal order of molecular events linking the distal enhancer activity to transcriptional bursting. Our findings establish several regulatory principles. First, distal enhancer can regulate multiple features of transcriptional bursting, including burst frequency, duration, and amplitude, extending previous frequency-centric models(*18*, *31*) at the *Sox2* locus to a broader regulatory role of enhancers in shaping nascent transcription. Second, binding of core TFs at the distal enhancer seeds enhancer activation and promotes local transcriptional hub engagement. Third, enhancer-promoter interactions and transcription bursts operate on fundamentally different timescales. Rather than sustained enhancer-promoter contact, relatively stable transcriptional hubs act as a regulatory intermediate that links transient enhancer-promoter communication to prolonged transcriptional activation. Fourth, distal enhancer activity is relayed through a dynamic and hierarchical network of transcriptional hub interactions, which provides a mechanistic framework for enhancer-driven transcriptional bursting.

Our previous work showed that core TFs OCT4 and SOX2 safeguard an accessible chromatin neighborhood that assists binding of additional regulatory factors to the *Klf4* enhancer(*34*, *62*). Together with the endogenous motif deletion experiment presented here, these findings suggest a hierarchical, enhancer-intrinsic mechanism in which TF-enhancer interaction drives a cooperative regulatory program involving chromatin remodeling, histone modification, and the subsequent recruitment and association of transcriptional hubs (e.g., BRD4 and Mediator) to drive distal enhancer-dependent transcription bursting. The DNA-binding and intrinsically disordered activation domains of these TFs (*63*) provide a rich biochemical framework for higher-order regulatory interactions that promote transcriptional hub assembly(*30*). No single factor perturbation fully phenocopies distal enhancer disruption, indicating that distal enhancer function is mediated by a cooperative network of *trans* regulatory factors.

Among these factors, BRD4 most closely recapitulates the *Klf4* distal enhancer activity. Live-cell imaging reveals that endogenous BRD4 assembles into dynamic transcriptional hubs whose proximity to the enhancer is a stronger predictor of transcriptional activity than enhancer-promoter proximity. Our data suggest that transcriptional hubs can bridge these disparate timescales by translating transient enhancer-promoter encounters into sustained transcriptional activity. Transcription bursts last on the order of minutes (∼27.2 min duration for *Klf4*), followed by inactive states that can persist for hours(*23*, *64*). In contrast, the *Klf4* distal enhancer-promoter contact occurs on a timescale of seconds. These orders-of-magnitude differences may explain the weak correlation or uncoupling between enhancer-promoter proximity and gene activation(*18–20*). Instead, the dynamic association of BRD4 hubs with the enhancer, together with their intrinsic minutes-long lifetime and subsequent preferential association with the promoter during transcriptional activation provide a temporal mechanism that couples transient enhancer-promoter communications to sustained transcriptional bursting. Moreover, the physical dimensions of BRD4 hubs (∼470nm) exceed the typical separation between *Klf4* enhancer and promoter (∼306nm) and other reported genes(*18*, *31*), suggesting that a single hub can simultaneously encompass both enhancer and promoter within a shared 3D regulatory space. Because the BRD4 hub radius is comparable to the mean enhancer-promoter 3D distances, a centroid-based enhancer-hub distance of 300nm is compatible with the enhancer residing at or close to the hub boundary. These temporal and spatial features suggest that transcriptional hubs containing BRD4 provide a unified link between distal enhancer activity and transcription bursting. By maintaining a shared 3D regulatory environment, transcriptional hubs may buffer functional consequences of chromatin reorganization. This buffering capacity provides a potential explanation for why cohesin depletion, despite increased enhancer-promoter distance (∼414 nm), produces modest effects on transcription(*9*).

Our live-cell multimodal, super-resolution imaging of transcriptional hubs, enhancer, promoter, and nascent transcripts reveals a temporally ordered sequence of molecular events for distal enhancer action and supports a cyclical hub-relay model of enhancer-promoter communication. First, the distal enhancer and promoter undergo transient spatial proximity preceding burst initiation, likely establishing a permissive chromatin topology with increased local concentration of regulatory chromatin. Second, a local BRD4 hub dynamically associates adjacent to the enhancer-promoter neighborhood, a process initiated by enhancer-bound TFs and further potentiated by chromatin accessibility and histone acetylation, thereby extending current IDR-centered model(*65*). Third, BRD4 hubs dynamically capture and engage the promoter, initiate transcriptional bursting, and remain preferentially promoter-associated during active transcription, while the enhancer can transiently disengage, potentially reflecting BRD4’s roles in both burst initiation and productive elongation. Finally, Mediator hubs are dynamically recruited into BRD4 hubs at burst onset, establishing a directional hierarchy that relays regulatory information from the enhancer to the promoter and facilitates RNA polymerase II-dependent transcriptional bursting. Although promoter-associated mechanisms can also contribute to transcription hub formation, the preferential binding of core TFs at the enhancer, the enhancer’s dominant contribution to *Klf4* transcription (∼90%), and the requirement of enhancer-embedded TF motifs in local BRD4 hub association together support an asymmetrical role in which the *Klf4* distal enhancer serves as the primary regulatory element orchestrating bursting through hierarchical transcriptional hubs.

This work extends previous live-cell imaging studies on the *Sox2* locus, which lacks direct promoter visualization and primarily focuses on downstream regulators (Mediator or RNA polymerase II)(*31*), and also complements earlier studies (*27*, *28*, *31*) by revealing hierarchical organization of transcription hubs during burst activation. While the exact molecular composition of transcriptional hubs may vary among different genes, cell types, and developmental contexts, the regulatory principles uncovered here are likely to represent a general framework for distal enhancer-mediated transcription regulation. Rather than relying on close and stable enhancer-promoter contact, our results support a regulatory relay model in which a dynamic transcriptional hub-centered interaction network transmits enhancer-derived regulatory information to the promoter, thereby sustaining transcription despite transient chromatin communications. Our study provides a unified conceptual framework linking the spatial and temporal features of enhancer action and fundamentally advances our mechanistic understanding of distal enhancer-mediated gene regulation in live metazoans.

## Acknowledgments

We thank Sean Rodgers and Diana Moorman at the Flow Cytometry Core at Lerner Research Institute for assistance with cell sorting and analysis for generating the different edited cell lines used throughout the manuscript. We thank Dr. Huiming Zhao for sharing the unpublished tetO and tetO mutant array constructs. During manuscript preparation, the authors used Claude (Anthropic) for code debugging and documentation, and to assist with language editing and organization. All scientific content, analyses, interpretations, and conclusions were generated and verified by the authors, who take full responsibility for the manuscript. We thank Donald Luse and all members of Xie Lab for critical reading of the manuscript and helpful discussions.

## Author contributions

L.X. conceived and initiated the project. L.X supervised A.J and L.Xiong to design the study. A.J. generated the genome-edited cell lines, established, optimized and performed all multicolor live-cell super-resolution imaging experiments. A.J. also developed all the image analysis pipelines used throughout the study and performed all the quantitative and statistical analysis. L.Xiong. performed and analyzed all genomics experiments. B.H. and S.S. performed flow cytometry experiments to quantify regulatory factor nuclear abundance. B.H. and H.D. assisted with CUT & RUN and performed Western blot experiments. J.B.G and L.D. synthesized the Janelia Fluor dyes/ligands used for live-cell imaging. A.J and L.Xiong prepared the figures. L.X and A.J prepared the original manuscript draft with the input from other authors. Z.J.L, M.H., L.Y., I.T., H.Y., Y.L. contributed to the manuscript discussions. All authors reviewed, edited, and approved the final manuscript.

## Data, code, and materials availability

All data are available in the main text or the supplementary materials. All custom MATLAB codes for image analysis are available at https://github.com/XieLab-LiveGenome/Klf4_transcription_imaging/. Processed live cell imaging data and data plotting codes are archived at Zenodo (https://zenodo.org/records/21843242). Genomics datasets used in this study have been deposited in the Gene Expression Omnibus under accession number GSE338122. Custom codes for genomic data processing are available at https://github.com/XieLab-LiveGenome/NGS-Klf4-analysis. Plasmids generated in this study will be available through Addgene. Cell lines generated in this study are available upon request to the corresponding author.

## Supplementary Materials

Materials and Methods

Figs. S1 to S23

Tables S1 to S8

References S1-S26

Movies S1 to S5

