## Supplementary Materials for "Dynamic Transcriptional Hubs Relay Distal Enhancer Activity to Gene Bursting in Live Cells"

Corresponding author: xiel2@ccf.org


**The PDF file includes:**

Materials and Methods
Supplementary Text
Figs. S1 to S23
Tables S1 to S8
References

**Other Supplementary Materials for this manuscript include the following:**

Movies S1 to S5

### Contents


**Materials and Methods** ... **4**

**1 Cell line editing, culture, and treatments** ... **4-9**

- 1.1 Cell culture ... 4
- 1.2 Endogenously tagged cell line generation ... 4
  - 1.2.1 Live-cell labeling of nascent Klf4 transcription (MS2–MCP) ... 4
  - 1.2.2 Endogenous dTAG–HaloTag knock-in cell lines ... 5
  - 1.2.3 Chromatin labeling of the Klf4 promoter and enhancer cluster ... 7
- 1.3 Small-molecule treatments ... 9

**2 Flow cytometry experiments and analysis** ... **9-11**

- 2.1 FACS sorting in edited cell line generation ... 10
- 2.2 Relative protein expression levels by FACS ... 11

**3 Microscopy experiments and image analysis** ... **11-24**

- 3.1 Cell preparation for microscopy ... 11
- 3.2 Live-cell microscopy ... 11
- 3.3 Image analysis ... 12
  - 3.3.1 Burst kinetics from MS2–MCP imaging ... 12
    - Nuclear segmentation and rigid-body tracking
    - Transcription-site detection and tracking
    - Subpixel localization by 2D Gaussian fitting
    - Spot-intensity quantification
    - Hidden Markov modeling of transcriptional state
    - Burst classification and quantification
  - 3.3.2 Structural dynamics of protein hubs ... 16
    - Nucleus segmentation
    - Hub detection and sub-pixel localization
    - Rigid-body registration
    - Hub tracking
    - Structural lifetime and survival analysis
  - 3.3.3 Enhancer–promoter tracking and kinetics ... 17
    - Track initialization and user inputs
    - Two-dimensional tracking and three-dimensional localization
    - Fit-quality control
    - Nascent-transcription (MS2) readout
    - Enhancer–promoter distance
    - Contact and separation kinetics
  - 3.3.4 Multiplexed tracking of chromatin loci, protein hubs, and MS2 RNA ... 20
    - Three-color assay: enhancer, BRD4 hub, and nascent RNA
    - Four-color assay: enhancer, promoter, BRD4 hub, and nascent RNA
  - 3.3.5 Evaluation of BRD4/MED14 hub colocalization ... 22
    - Nuclear segmentation and hub detection
    - Hub sizing and size filtering
    - Object-based (proximity) colocalization

        Intensity-based colocalization: Manders’ coefficients
        Colocalized-versus-isolated comparison and aggregation

- 3.4 Software and data availability ... 24

**4 Genomics experiments and analysis ... 24-29**

- 4.1 CUT&RUN ... 24
- 4.2 ATAC-seq ... 25
- 4.3 TTchem-seq ... 25
- 4.4 RNA-seq ... 26
- 4.5 Region Capture Micro-C (RCMC) ... 26
- 4.6 Computational analysis ... 28
  - 4.6.1 Sequencing data processing and analysis ... 28
  - 4.6.2 RCMC data analysis ... 29

**Supplementary Figures (Figs. S1–S20) ... 30-49**

**Supplementary movie Captions (Movies S1–S5) ... 50**

**References ... 50-52**

### Materials and Methods

#### 1. Cell line editing, culture and treatments

##### 1.1 Cell culture

All cell lines used in this study are based on JM8 mouse embryonic stem cells (mESCs). Cells were cultured on 0.2% gelatin-coated tissue culture plates in 2i medium consisting of Knockout DMEM (1×) supplemented with 10% fetal bovine serum (FBS), GlutaMAX, MEM non-essential amino acids (NEAA), 2-mercaptoethanol, 100 U/mL penicillin-streptomycin, 100 U/mL leukemia inhibitory factor (LIF), 1 μM MEK inhibitor (PD0325901), and 1.5 μM GSK3β inhibitor (CHIR99021). Cells were maintained at 37 °C in a humidified incubator with 5% $CO_2$.

##### 1.2 Endogenously tagged cell line generation

###### 1.2.1 Live-cell labeling of nascent Klf4 transcription (MS2-MCP RNA labelling)

Nascent transcription at the endogenous Klf4 locus was visualized with the MS2-MCP system. A 24× MS2 stem-loop array was inserted into the 3′ UTR of the endogenous *Klf4* gene by CRISPR-Cas9 HDR (homology-directed repair), so that nascent Klf4 transcripts display 24 MS2 hairpins that are bound co-transcriptionally by the MS2 bacteriophage coat protein (MCP). The resulting Klf4-24x MS2 reporter line served as the common background for all cell lines described throughout the study.

To label the MS2-tagged transcripts, MCP-fluorescent-protein fusions were stably expressed from PiggyBac (PB) transposon vectors. Three spectral variants were generated, all sharing the same architecture: a PB-transposon cassette (flanked by PB terminal repeats) in which a CAG promoter (CMV enhancer-chicken β-actin promoter-chimeric intron) drives an SV40 nuclear localization signal, an HA epitope, a Factor Xa cleavage site, and the MS2 coat protein (MCP) fused in frame to a fluorescent protein, followed by an IRES-linked selection marker. The variants were i) MCP-StayGold (8,663 bp; G418/neomycin selection), ii) MCP-mNeonGreen (8,714 bp; G418/neomycin selection), and iii) MCP- 3x BFP. The nuclear localization signal confines unbound MCP to the nucleus, and the StayGold and mNeonGreen reporters provide the photostability and brightness required for prolonged super-resolution time-lapse imaging. Construct details are summarized in Table S2.

###### Stable line generation and FACS enrichment

*Klf4*-24×MS2 reporter cells were co-transfected with each PB-transposon vector and a hyperactive PiggyBac transposase, and cells were subjected to appropriate selection for 2 days. To minimize unbound nucleoplasmic MCP-fluorescent-protein signal, which raises nuclear background and obscures transcription sites, cells were sorted on a BD FACSAria Fusion for low-to-medium reporter fluorescence; this low-to-medium gated cells was retained and expanded for imaging.

| Variant | Vector size | Promoter / integration | Expressed fusion (N→C) | Fluorophore | Selection |
| --- | --- | --- | --- | --- | --- |
| MCP-StayGold | 8,663 bp | CAG; PiggyBac (PB-TR) | SV40 NLS-HA-MCP-StayGold | StayGold (green; high photostability) | G418 |

| Variant | Vector size | Promoter / integration | Expressed fusion (N→C) | Fluorophore | Selection |
| --- | --- | --- | --- | --- | --- |
| MCP-mNeonGreen | 8,714 bp | CAG; PiggyBac (PB-TR) | SV40 NLS-HA-MCP-mNeonGreen | mNeonGreen (green) | G418 |
| MCP-3×BFP | | CAG; PiggyBac (PB-TR) | SV40 NLS-HA-MCP-3×BFP | BFP (blue; tandem 3×) | |

**Table S1.** PiggyBac MCP-fluorescent-protein labeling constructs for MS2 imaging of nascent Klf4 transcription.

##### 1.2.2 Generation of endogenous dTAG-HaloTag knock-in cell lines (protein labeling and degradation)

To enable acute, reversible, and factor-specific depletion of individual transcriptional regulatory factors, we used CRISPR-Cas9 mediated homology-directed repair (HDR) to fuse an $FKBP12^{F36V}$ (dTAG) degron module in frame to the endogenous BRD4, TAF2, SOX2, CTCF, RAD21, MED14, and MED12 loci. All dTAG knock-ins were generated in the MS2-MCP-mStayGold reporter line established in the preceding section, so that every degron line also reports nascent *Klf4* transcription. SOX2, BRD4, CTCF were tagged at the N terminus, whereas RAD21, MED14, TAF2, and MED12 were tagged at the C terminus. In each case the same modular cassette, the $FKBP12^{F36V}$ degron a HaloTag for live-cell labeling, and a small epitope tag (HA), was knocked into the endogenous locus, so the imaged and degraded protein are the same molecule. Construct-specific details are summarized in Table S2.

###### Donor design

Homology-arm flanked donors were assembled in a pUC backbone. For the N-terminal designs (SOX2, CTCF), the cassette was inserted immediately 3′ of the initiator ATG (for SOX2, 5′ of the second codon), flanked by 5′ and 3′ homology arms spanning the first coding exon. For the C-terminal designs (RAD21, MED14, MED12), the cassette was inserted in frame immediately upstream of the native stop codon; the endogenous 3′ UTR was retained as the right homology arm and the terminal exon (with the preceding intron) served as the left arm. Flexible linkers separated the target coding sequence from the tag (a GDGAGLIN linker in the C-terminal constructs, with an additional $(GGGGS)_3$ spacer at MED14, and a V5 epitope positioned N-terminal to the degron at RAD21 and MED12). The MED14 and MED12 donors were constructed by Gibson assembly from a common backbone and gene-specific homology arms.

###### Genome editing

Single-guide RNAs(sgRNA) targeting sequences flanking each insertion junction were designed and were co-transfected with their corresponding donor (1 µg each of sgRNA and donor) using the Lipofectamine 3000 transfection kit. Transfected cells were subjected to appropriate drug selection for 2 days before sorting for enrichment

#### Clonal isolation

Transfected and selected cells were labeled with the HaloTag ligand (Janelia Fluor JF646), and HaloTag-positive cells were sorted by fluorescence-activated cell sorting (FACS) and plated at sparse density on a gelatin coated 6-well plate for clonal expansion. 24-48 clones were subsequently picked and expanded on 96 well plates for genotyping.

#### Validation and degron function

Correct, in-frame integration and zygosity were confirmed by junction PCR across both homology arms and Sanger sequencing of the edited locus. Fusion-protein expression and the expected mobility shift were verified by Western blot (WB) and by HaloTag labeling. Degron function was validated by treating cells with dTAG-13 (5-100 nM concentration) versus a DMSO vehicle control and quantifying loss of the tagged fusion by WB and live-cell imaging over a time-course of 0-6 hours (Fig. S3).

| RF (gene) | Terminus | Donor / construct | Tag cassette (N→C) | Epitope | Homology arms |
| --- | --- | --- | --- | --- | --- |
| SOX2 *(Sox2)* | N-terminal (after ATG; 5′ of 2nd codon) | pUC_mSox2_Nter_dTAG_Halo_donor — 6,577 bp (circular pUC) | ATG-$FKBP12^{F36V}$-HaloTag-HA | HA | 5′ arm (upstream) / 3′ arm (exon 1) |
| CTCF *(Ctcf)* | N-terminal | mCTCF-genomic-DNA-N-dTAG-Halo — 47,666 bp (genomic-locus context; cassette ~27-28.5 kb) | $FKBP12^{F36V}$-HaloTag (HA presumed) | HA | within native locus |
| BRD4 *(Brd4)* | N-terminal (after start codon) | pUC_N_mBrd4_longHA_dTAG_Halo_donor — 4,983 bp (circular pUC) | ATG–V5–HaloTag–$FKBP12^{F36V}$–$(GGGGS)_3$ | V5 | long 5′ / 3′ arms (LHA / RHA) |
| RAD21 *(Rad21)* | C-terminal (before stop) | pUC_mRad21_Cter_dTAG_Halo_donor — 5,027 bp (circular pUC) | …exon 14-GDGAGLIN-$FKBP12^{F36V}$-HA-HaloTag-V5-STOP | HA + V5 | L = terminal coding exon / R = 3′ UTR |
| MED14 *(Med14)* | C-terminal | pUC-mMed14-dTAG-Halo-donor — 5,897 bp (circular pUC) | …last exon-GDGAGLIN-$(GGGGS)_3$-$FKBP12^{F36V}$-HA-HaloTag-STOP | HA | L = last intron + last exon / R = 3′ UTR |

| **RF (gene)** | **Terminus** | **Donor / construct** | **Tag cassette (N→C)** | **Epitope** | **Homology arms** |
| --- | --- | --- | --- | --- | --- |
| MED12 *(Med12)* | C-terminal | pUC_mMed12_dTAG_Halo — 4,484 bp (circular pUC) | …last exon-GDGAGLIN-V5-$FKBP12^{F36V}$-HA-HaloTag-STOP | V5 + HA | L = last intron + last exon / R = 3′ UTR |
| TAF2 *(Taf2)* | C-terminal (before stop) | pUC_mTAF2_Cter_dTAG_Halo_donor — 5,371 bp (circular pUC) | …last exon–GDGAGLIN–$FKBP12^{F36V}$–HA–HaloTag–V5–STOP | HA + V5 | L = last exon / R = 3′ UTR |

**Table S2.** Endogenous dTAG-HaloTag knock-in constructs for the transcriptional regulators tagged in this study.

##### 1.2.3 Generation of chromatin labelling of the Klf4 gene promoter and enhancer cluster

To visualize enhancer-promoter (E-P) communication at the *Klf4* locus in living cells, the enhancer and promoter were marked with spectrally distinct fluorophores using an orthogonal pair of bacterial *tet* operator (tetO) arrays and their cognate Tet repressor (TetR) fusion proteins. A 96× array of wild-type tetO was knocked 1 kb outside *Klf4* enhancer cluster, and a 96× array of the orthogonal operator variant tetO-4C5G (tetO mutant) was knocked into 1 kb upstream the *Klf4* promoter. Wild-type TetR binds only wild-type tetO, whereas the engineered TetR variant (E37A/P39K, TetR mutant) recognizes only tetO-4C5G, so the two arrays are bound independently and without cross-talk.

Each array was decorated by a TetR-reporter fusion carrying a self-labeling tag or fluorescent protein, and two spectral combinations were used (Table S3). In combination 1, the wild-type enhancer array was bound by TetR-SNAP-tag and the mutant promoter array by TetR(4C5G)-HaloTag; in combination 2, the enhancer array was bound by TetR-3×GFP and the promoter array by TetR(4C5G)-SNAP-tag. SNAP- and HaloTag fusions were labeled with cell-permeable dyes (SNAP and HaloTag ligands: cpJF552 and JF646), and the tandem 3×GFP provided amplified intrinsic signal; the 96-copy arrays concentrate many reporter molecules at each locus, yielding diffraction-limited foci that mark the enhancer and promoter for two-color distance measurements.

###### Reporter expression and imaging conditions

The TetR and TetR mutant fusions were expressed at low levels because the operator specificity of the orthogonal tetO-4C5G/TetR pair is preserved only at low repressor concentrations and elevated expression can produce cross-talk between operator variants. Additionally low expression suppresses unbound nucleoplasmic background and produced high SNR spots. Cells were maintained in complete culture medium in the absence of doxycycline/tetracycline so that the TetR fusions remained bound to their operator arrays throughout imaging.

| Combination | Fusion protein | TetR variant | Operator array (target) | Locus labeled | Detection / dye |
| --- | --- | --- | --- | --- | --- |
| Combination 1 | TetR-SNAP-Tag | TetR (wild-type) | 96× tetO (wild-type) | Klf4 enhancer | SNAP-tag ligand (e.g., JF/SiR-SNAP dye) |
| | TetR(4C5G)-HaloTag | TetR mutant (E37A/P39K; 4C5G-cognate) | 96× tetO-4C5G (mutant) | Klf4 promoter | HaloTag ligand (e.g., JFX dye) |
| Combination 2 | TetR-3×GFP | TetR (wild-type) | 96× tetO (wild-type) | Klf4 enhancer | Intrinsic GFP (tandem 3×) |
| | TetR(4C5G)-SNAP-tag | TetR mutant (E37A/P39K) | 96× tetO-4C5G (mutant) | Klf4 promoter | SNAP-tag ligand |

**Table S3.** Orthogonal TetO/TetR fusion proteins for two-color labeling of the *Klf4* enhancer and promoter.

#### 1.3 Treatments

All small molecules were prepared as stock solutions in DMSO and diluted into culture medium to the indicated final concentrations; an equal volume of DMSO was added as a vehicle control in all experiments.

**Targeted protein degradation (dTAG-13).** To acutely deplete $FKBP12^{F36V}$-tagged factors, cells were treated with the cereblon-recruiting degrader dTAG-13 at 100 nM. For genomics experiments, cells were treated for 3 or 6 h before harvest. For live imaging, dTAG-13 was added directly to the glass-bottom imaging dish to a final concentration of 100 nM, and acquisition was begun 1 h after addition.

**BET bromodomain inhibition (JQ1).** For BRD4-hub and enhancer–promoter (E–P) imaging, cells were treated with the BET bromodomain inhibitor JQ1 at 1 µM for 2–6 h.

**SWI/SNF (BAF) ATPase inhibition (BRM014).** The SMARCA2/SMARCA4 (BRM/BRG1) ATPase inhibitor BRM014 was used at 10 µM for MS2 single-color time-lapse and BRD4-hub imaging experiments.

**p300/CBP inhibition (A-485).** The catalytic p300/CBP acetyltransferase inhibitor A-485 was used at 10 µM for hub-disruption, MS2 single-color time-lapse, and E–P imaging experiments.

**BRD4 degradation (BD-9136).** The selective PROTAC degrader BD-9136 (MedChemExpress, HY-149878) was used at 100 nM for specific BRD4 degradation in E-P imaging experiments.

| Compound | Target / mechanism | Conc. | Duration | Application |
| --- | --- | --- | --- | --- |
| dTAG-13 | CRBN-recruiting degrader of $FKBP12^{F36V}$ (dTAG) | 100 nM | 3 or 6 h (genomics); imaging from 1 h post-addition | Acute degradation of degron-tagged factors |
| JQ1 | BET bromodomain inhibitor | 1 µM | 2–6 h | BRD4-hub and E–P imaging |
| BRM014 | SMARCA2/4 (BRM/BRG1) ATPase inhibitor; SWI/SNF–BAF | 10 µM | 2–6 h | MS2 single-color time-lapse; BRD4-hub imaging |
| A-485 | Catalytic p300/CBP acetyltransferase inhibitor | 10 µM | 2–6 h | Hub disruption; MS2 single-color time-lapse; E–P imaging (p300 inhibition) |
| BD-9136 | selective PROTAC degrader for BRD4 | 100 nM | 3-6 h | E-P imaging post BRD4 degradation |

**Table S4.** Summary of small-molecule treatments.

#### 2. Flow cytometry experiments and analysis

##### 2.1 FACS sorting in edited cell line generation

**Instrument and sample preparation.** Flow cytometry analysis and fluorescence-activated cell sorting (FACS) were performed on a BD FACSAria III (BD FACSDiva 9.0.1 software) fitted with a 100-µm nozzle and operated at 20 psi sheath pressure. Cells were dissociated to a single-cell suspension using 0.05% trypsin and filtered through a cell strainer, prior to sorting.

**Labeling for sorting.** For sorting, cells were incubated with 100 nM HaloTag Janelia Fluor 646 (JF646) ligand or 100 nM SNAP-tag Janelia Fluor 552 (JF552) ligand for 30 min at 37 °C; this comparatively short labeling time was used to limit the buildup of nonspecific staining. Cells were then washed three times in culture medium, resuspended in phenol red–free medium for sorting, and sorted into 5-mL collection tubes.

**Gating and detection.** JF646 was excited with the 640-nm (red) laser and detected at ~670 nm; laser and detector settings for the other fluorophores are given in the Table. The gating hierarchy was cells (FSC-A vs SSC-A) → aggregate exclusion (FSC-H vs FSC-W) → singlets (SSC-H vs SSC-W) → positive fraction. For the dTAG–HaloTag knock-ins, the $JF646^+$ gate was set on an unlabeled control, in which background was ≤0.3%; across the edited pools, $JF646^+$ cells represented ~15% of singlets.

**Sorting.** Cells were sorted in purity mode (yield and purity masks = 32). Sorted pools were expanded, and single-cell clones were subsequently isolated and validated as described above.

| Fluorophore | Type | Reporter / application | Ex/Em (nm, approx.) | Laser / detector |
| --- | --- | --- | --- | --- |
| mStayGold | FP (green) | MCP–mStayGold; MS2 nascent-transcription imaging | ~496 / ~511 | 488 nm (blue); 530/30 |
| HaloTag–JF646 | HaloTag ligand (synthetic dye) | HaloTag fusions (degron factors; TetR–Halo); FACS enrichment of knock-in cells | ~646 / ~664 | 640 nm (red); 670/30 |
| SNAP–JF552 | SNAP-tag ligand (synthetic dye) | SNAP-tag fusions (TetR–SNAP, TetR mutant–SNAP) | ~552 / ~566 | 561 nm (yellow-green); 586/15 |
| TagBFP | FP (blue) | MCP–3×BFP; MS2 imaging | ~402 / ~457 | 405 nm (violet); 450/50 |
| mScarlet | FP (red) | Dual labeling of MED14 (mScarlet) and BRD4 (HaloTag) | ~569 / ~594 | 561 nm (yellow-green); 610/20 |

**Table S5.** Fluorophores used for flow cytometry and live-cell imaging, with detection settings.

#### 2.2 Determination of Relative Protein Expression Levels using FACS analysis:

To compare the relative expression levels of HaloTag-labeled proteins (SOX2, CTCF, BRD4, RAD21, TAF2, MED12, and MED14) in our edited mESC lines, we performed flow cytometry analysis with western blot-based correction factors to account for knockin-mediated expression changes.

**Flow cytometry measurements:** Cells from homozygous HaloTag knockin lines were stained with HaloTag JF646 ligand following standard staining protocols and analyzed by flow cytometry (as described in the previous section) in duplicate biological replicates. Live cells were identified using the LIVE/DEAD Fixable Aqua Dead Cell Stain Kit (Invitrogen, Cat: L34957), and mean fluorescence intensity (MFI) values were recorded for each protein using standard gating practices. Background fluorescence was determined using wild-type mESCs (no HaloTag knockin) stained with HaloTag ligand and subtracted from all measurements.

**Nuclear concentration estimates**: Average nuclear volume of mESCs was first estimated from volumetric SIM images. Using an ellipsoid shape with volume $\pi*L*W*H/6$, we observed an estimated volume of 495 $\mu m^3$ (length L = 18.5 ± 2.36 µm, width W =12.5 ± 1.72 µm and height H = 4.1 ± 0.18 µm). The average number of CTCF molecules per mESC nucleus (~217,200) was obtained from a previous study (*1*). Using such measurements we estimated CTCF concentration to be ~ 727.9 nM. The remaining regulatory factor concentrations were obtained using the relative levels shown in Table S6.

**Normalization and statistical analysis:** All corrected values were normalized to CTCF by dividing each protein's value by CTCF's corrected value within the same replicate, setting CTCF expression to 1.0. Mean relative expression and standard deviation were calculated from the two biological replicates for each protein.

| Regulatory factor | Average (normalized) | S.D. (normalized) |
| --- | --- | --- |
| SOX2 | 2.595 | 0.493 |
| CTCF | 1 | 0.184 |
| BRD4 | 0.544 | 0.102 |
| RAD21 | 0.363 | 0.058 |
| TAF2 | 0.146 | 0.027 |
| MED12 | 0.033 | 0.004 |
| MED14 | 0.011 | 0.004 |

**Table S6**: Regulatory factor nuclear levels (relative to CTCF)

#### 3. Microscopy experiments and Image Analysis

##### 3.1 Cell preparation for microscopy

Cells were grown in glass-bottom 35 mm dishes (Ibidi) or 8-well chambers (Ibidi). Glass surfaces were coated with human biolaminin at a density of 12.5 $\mu g/cm^2$ and incubated for 2 hours at $37^o$ C to promote cell attachment. Prior to plating, Biolaminin was gently aspirated and ~$5 \times 10^4$ cells were seeded onto the glass-bottom dish in 2 mL of complete culture medium. Cells were incubated overnight to allow full attachment. Following cell attachment, the culture medium was replaced with phenol red-free medium (supplemented with 2i) for imaging. Cells expressing HaloTag and/or SNAP-tag fusions were incubated with Janelia Fluor (JF) dyes for 2 hours - HaloTag- JF646 (500 nM) and SNAP Tag - cpJF552 (100 nM), followed by three 5-minute washes. All steps were performed in complete culture medium.

##### 3.2 Live cell microscopy

All live-cell imaging was performed on a Zeiss Elyra 7 SIM microscope fitted with a humidified temperature-controlled incubator. A 63x 1.4 NA oil-immersion objective was used for majority of the imaging. Large field of views for bursting cell population comparisons were acquired through a 20x 0.8 NA air objective. Single timepoint images were acquired in Lattice SIM mode with 13 phases, while multicolor time-lapse imaging was captured through Apotome SIM mode with reduced phases (3-5) to reduce photobleaching and cellular toxicity. Duolink cameras were aligned at the start of all imaging acquisitions. Additionally, Tetraspeck beads were used for finer calibration and cross-channel alignment for each major imaging block. Multicolor imaging was performed using a combination of four laser lines: 405 nm (Peak power 50 mW / used at ~20-40% power) / 488 nm (Peak power 50 mW / used at ~7.5-30% power)/ 561 nm (Peak power 500 mW / used at ~1.5-6% power)/ 642 nm (Peak power 500 mW / used at ~1.5-6% power). All live-cell imaging was conducted in an environmentally controlled chamber maintained at 37°C and 5% $CO_2$. During four-color imaging experiments, ambient oxygen was lowered to 2% to reduce free $O_2$ radicals and preserve cellular health. All structured illumination microscopy (SIM) reconstructions were performed using the standard mode in Zeiss Zen software. All SIM-reconstructed images have an x/y/z voxel size of 31.3 nm × 31.3 nm × 200 nm.

#### 3.3 Image analysis

All image analysis was performed using custom MATLAB pipelines. SIM-reconstructed .czi files were imported directly into MATLAB using the Bio-Formats package. Because multicolor volumetric timelapse acquisitions frequently generated files exceeding 100 GB, large fields of view were manually curated into smaller regions of interest prior to analysis to reduce data loading times and memory overhead.

##### 2.3.1 Burst kinetics from MS2-MCP imaging

All single-color live-cell time-lapse imaging of MS2-MCP-mStayGold-labeled transcription sites was acquired at 3-minute intervals for at least 6 h. The 488-nm laser power was held constant at 10% with an exposure time of 50 ms across all transcription imaging experiments (Fig. 2, Fig. S3). For each field of view, a maximum-intensity projection (MIP) was generated across the z-stack at every time point, yielding a two-dimensional time series $I(x, y, t)$. The transcription burst analysis pipeline comprised the following steps: (i) segmentation and rigid-body tracking of nuclei across the imaging period in each FOV; (ii) detection of approximate transcription site (TS) positions in the initial frame by local maximum (peak) detection; (iii) correction of TS coordinates for nuclear translation and rotation using the per-frame rigid-body transforms from step (i), followed by tracking of each TS across the imaging period by nearest-neighbor linking with a search radius of 100 pixels (~3 μm); (iv) subpixel localization of the TS centroid by 2D Gaussian fitting; (v) extraction of the mean TS intensity within a 10-pixel circular mask centered on the localized centroid at each time point, yielding a TS intensity trajectory; (vi) inference of active and inactive promoter states from each trajectory using a two-state hidden Markov model (HMM); and (vii) extraction of burst kinetic parameters (ON duration, OFF duration, and burst amplitude).

Because systematic dTAG-mediated degradation of regulatory factors (RFs) is expected to reduce transcriptional bursting, we needed to distinguish bona fide degradation-induced loss of bursting from the intrinsic cell-to-cell heterogeneity in basal bursting activity, specifically, the presence of non-bursting cells in the population. To this end, we restricted the dTAG-treated analysis cohort to cells that exhibited bursting activity within the first 10 frames (~30 min) of imaging, ensuring that every analyzed cell had baseline bursting activity at the onset of the time course. Any subsequent loss of bursting could therefore be attributed to RF degradation rather than to baseline transcriptional inactivity. The identical gating criterion was applied to the uninduced control population to maintain matched cohorts for downstream comparison.

| Perturbation category | # of cells (control) | # of cells (treatment) | # of bursts (control) | # of bursts (treatment) |
| --- | --- | --- | --- | --- |
| BRD4 | 67 | 41 | 500 | 175 |
| MED14 | 52 | 38 | 355 | 116 |
| MED12 | 71 | 37 | 434 | 159 |
| SOX2 | 53 | 49 | 340 | 279 |
| TAF2 | 14 | 20 | 96 | 110 |
| RAD21 | 42 | 36 | 250 | 129 |
| CTCF | 21 | 22 | 174 | 152 |
| P300i | 70 | 35 | 390 | 188 |
| BRG1i | 70 | 56 | 390 | 215 |
| del OCT4/SOX2 | 25 | 25 | 189 | 192 |

**Table S7:** Sample size information for transcription burst imaging

#### Nuclear segmentation and rigid-body tracking

We used the diffuse nuclear MCP signal for nuclear segmentation, as there was no dedicated nuclear label. In each frame, the nucleus was segmented with Cellpose (*2*) using the pretrained nuclei model (CPU; nuclear diameter 400 pixels or ~12 µm). Because the nuclear signal was faint, each frame was preprocessed prior to segmentation by clipping intensities at the 98th percentile to suppress bright hubs, rescaling to [0, 1], contrast-stretching while saturating the lower 5% and upper 1% of pixels, median filtering ($5 \times 5$) to remove puncta, and gamma correction ($\gamma = 0.4$) to lift dim mid-tones. The preprocessed frame was downsampled ($\times 0.3$) for segmentation, and the resulting label image was restored to full resolution by nearest-neighbor interpolation to preserve integer label identities. Objects smaller than $10^4$ pixels were discarded, and each retained nuclear mask was expanded by a 10-pixel Euclidean distance-transform dilation so that peripheral transcription sites (TS) were fully enclosed; labels were then renumbered sequentially.

Segmented nuclei were followed through the time course by centroid proximity. In each frame, candidate nuclei above threshold area ($\geq 2 \times 10^4$ pixels) were retained to exclude debris, mitotic fragments, and partially segmented objects, and the candidate whose centroid lay closest in Euclidean distance to the tracked nucleus's centroid in the preceding frame was assigned as its successor, provided that the inter-frame displacement did not exceed a threshold distance (100 pixels ~3 µm). For each frame, the shape and orientation of the nuclear mask was also recorded for rotational correction to the TS site co-ordinates downstream.

#### Transcription-site detection and tracking

For each nucleus, the approximate position of a transcription site within the initial frames was determined by peak calling with the brightest peak being selected as a seed coordinate for automated tracking downstream. Each transcription site was tracked independently across all frames using an adaptive search-region scheme seeded by its first-frame coordinate. In frame $t$, a circular region of interest (ROI) of radius $R$ was placed at the site's position (first corrected for the nucleus translational and rotational motion) in the previous frame, and candidate spots were identified within this ROI with a threshold local intensity maximum above 25% of the frame's maximum intensity. Local maxima were detected with the Crocker-Grier feature-finding algorithm (*3*), which identifies pixels that are strictly greater than or equal to all eight nearest neighbors, suppresses peaks closer than a specified separation by retaining only the brightest within each neighborhood, and discards peaks within the specified separation distance of the image boundary. Among all retained candidates within the ROI, the brightest local maximum was assigned as the transcription site. The search radius was adaptive: when a spot was successfully detected, the next frame was searched within 30 pixels (~1 µm); when no spot exceeded threshold, the site position was held at its previous value and the search region for the next frame was widened to 60 pixels (~2 µm) to detect potential spots in subsequent frames. This allowed the tracker to bridge transient drops below detection threshold (e.g., during OFF periods) without losing the trajectory.

#### Subpixel localization by 2D Gaussian fitting

The precise sub-pixel center and apparent size of each detected spot were obtained by fitting a two-dimensional Gaussian with a constant background offset to the pixels within a circular ROI (radius $r_{\text{mask}}$) centered on the candidate peak. The intensity model was

$$I(x, y) = A \cdot \exp\{ -[ (x - x_0)^2 / (2\sigma_x^2) + (y - y_0)^2 / (2\sigma_y^2) ] \} + B,$$

where $A$ is the peak amplitude above background, $(x_0, y_0)$ the spot center, $\sigma_x$ and $\sigma_y$ the Gaussian widths along each axis, and $B$ the constant background offset. The six parameters $\theta = (A, x_0, y_0, \sigma_x, \sigma_y, B)$ were estimated by nonlinear least squares (trust-region-reflective algorithm; MATLAB lsqcurvefit), minimizing the sum of squared residuals over the pixels within the fitting mask $\Omega$:

$$\hat{\theta} = \arg\min_{\theta} \Sigma_{(x,y) \in \Omega} [ I_{\text{obs}}(x, y) - I(x, y; \theta) ]^2.$$

The offset was initialized to the median pixel value of the ROI ($B_0 = \text{median}(I_{\Omega})$) and the amplitude to the peak value above this median ($A_0 = I_{\text{peak}} - B_0$). Parameters were bounded as $A \geq 0$; $(x_0, y_0)$ within $\pm r_{\text{mask}}$ of the initial center; and $\sigma_{\text{min}} \leq \sigma_x, \sigma_y \leq r_{\text{mask}}$, with $\sigma_{\text{min}} = 0.7$ pixels set near the diffraction-limited PSF width and the upper bound preventing unphysically broad fits. The refined center $(\hat{x}_0, \hat{y}_0)$ was used to update the tracked position for the next frame, and the apparent spot size was recorded as $w = (\hat{\sigma}_x + \hat{\sigma}_y) / 2$.

#### Spot-intensity quantification and photobleaching correction

The instantaneous transcriptional signal at each tracked site was quantified as the mean pixel intensity within a fixed-radius circular aperture (radius = 10 pixels ~ 300 nm) centered on the tracked spot position, giving the raw intensity trajectory $I_j(t)$ for cell $j$.

To correct for global photobleaching over the time series, the standard deviation of all pixel intensities in each frame, $s(t) = \text{SD}(\{I(x, y, t)\})$, was used as a proxy for the bulk fluorophore signal, which decays with photobleaching. Each spot trajectory was rescaled to the first frame:

$$I_j^{\text{corr}}(t) = I_j(t) \cdot s(t_1) / s(t),$$

where $t_1$ is the first frame. The photobleaching-corrected trajectories $I_j^{\text{corr}}(t)$ were used for hidden-state inference (below).

#### Hidden Markov Modeling of Transcriptional States

Each photobleaching-corrected single-cell intensity trajectory was idealized into discrete transcriptional states using a variational Bayesian hidden Markov model (vbHMM), implemented via the vbFRET computational package (*4*). The underlying mathematical architecture of this package operates robustly on any generic one-dimensional time series, so we repurposed the algorithm to segment the MS2 fluorescence intensity, $I_{\text{corr}}(t)$, treating it as the primary continuous observable reflecting the instantaneous rate of nascent RNA production.

The statistical model assumes that at each discrete time point $t$, the system occupies a hidden state $z_t \in \{1, \ldots, K\}$, where $K$ represents the total number of accessible transcriptional states. The temporal evolution of these states is governed by a first-order Markov chain characterized by the transition probability matrix, where the probability of switching from state $i$ to state $k$ is defined as $a_{ik} = P(z_t = k \mid z_{t-1} = i)$. The observable MS2 intensity emissions for a given state are modeled as Gaussian distributions:

$$I_{\text{corr}}(t) \mid (z_t = k) \sim \mathcal{N}(\mu_k, \lambda_k^{-1})$$

where $\mu_k$ is the state-specific mean intensity and $\lambda_k$ is the state-specific precision (the reciprocal of the variance, defined as $\lambda_k = 1/\sigma_k^2$).

Rather than relying on traditional maximum-likelihood point estimates, which are highly susceptible to overfitting in noisy biological datasets, vbFRET approximates the full posterior distribution over both the model parameter set - $\{\pi, a_{ik}, \mu_k, \lambda_k\}$, where $\pi$ denotes the initial state probabilities, and the hidden-state sequence itself. This approximation is achieved using the variational Bayesian expectation-maximization (VBEM) algorithm. By maximizing a variational lower bound on the marginal likelihood (often referred to as the Evidence Lower Bound, or ELBO), the VBEM approach inherently penalizes unnecessary model complexity. This formulation simultaneously prevents overfitting and autonomously infers the most probable number of discrete transcriptional states $K$ directly from the data structure, avoiding the need for *a priori* manual thresholding.

For each trajectory, a two-state model (K=2) was fit to capture the promoter's ON and OFF states. Each fit used up to 500 random restarts of the algorithm. Each restart ran for a maximum of 5,000 iterations and stopped early if the score improved by less than a threshold of $10^{-12}$. The solution with the best overall score was kept.

Standard statistical assumptions (priors) were applied to the model's initial states, transitions, and signal outputs. The most likely sequence of hidden states was then extracted to create an idealized trajectory, where each time point is assigned to either the lower emission level (OFF) or the higher emission level (ON). This idealized two-state sequence was used for all downstream burst analysis. The two idealized emission levels were mapped to a binary transcriptional-state sequence, with the lower level assigned OFF (0) and the higher level assigned ON (1).

#### Burst classification and quantification

From the binary ON/OFF sequence of each trajectory, contiguous runs of ON and OFF frames were identified by run-length encoding. Bursts (ON runs) and inter-burst intervals (OFF runs) that touched the first or last frame of the trajectory were excluded as censored events, since their true durations cannot be determined. Burst and interval durations were reported in minutes as (run length in frames) × $\Delta t$ (imaging interval).

For each trajectory, the per-cell baseline intensity $I_0$ was defined as the mean signal $I(t)$ over the $n_{\text{off}}$ frames assigned to the OFF state:

$\boldsymbol{I_0 = (1/n_{\mathrm{off}}) \sum I(t)}$, summed over all OFF frames.

For a burst spanning frames $t_1$ to $t_2$ (duration $\underline{n = t_2 - t_1 + 1}$ frames), two quantities were computed. The burst size $S$, representing the time-integrated transcriptional output above baseline, was

$\boldsymbol{S = \Delta t \sum [I(t) - I_0]}$, summed from $t = t_1$ to $t_2$,

and the burst amplitude $A$, representing the mean signal above baseline during the burst, was

$\mathbf{A = S / (n \cdot \Delta \boldsymbol{t})}$

Per-cell averages of ON duration, OFF duration, burst size, and burst amplitude were computed across all complete bursts in each trajectory, and pooled distributions across all cells were used for population-level comparisons between conditions.

##### 2.3.2 Structural dynamics of protein hubs

To quantify the structural lifetimes of fluorescently labeled protein hubs individual nuclei were imaged as super-resolution structured-illumination (SR-SIM) timecourses, and hubs were detected, registered, and tracked over time within a single segmented nucleus. Maximum-intensity projections of each $z$-stack yielded a two-dimensional time series $I(x, y, t)$. The full pipeline, nuclear segmentation, hub detection, rigid-body registration, frame-to-frame linking, and survival analysis, was implemented in MATLAB (MathWorks).

Nucleus segmentation was performed as described in the previous section

###### Hub detection and sub-pixel localization

Within each nuclear mask, candidate hubs were detected as local intensity maxima exceeding three times the mean nuclear intensity (threshold = 3 x mean nuclear intensity). Frames were first pre-smoothed with a Gaussian filter ($\sigma = 1$ pixels); local maxima were then identified with pkfnd (minimum peak separation 25 pixels) and refined to sub-pixel accuracy with the companion centroid routine (fitting window 5 pixels), both from the Crocker-Grier feature-finding framework(*3*). Detections whose refined centers fell outside the nuclear mask were rejected.

###### Rigid-body registration

To remove whole-nucleus motion before tracking, hub coordinates were transformed into a common reference frame defined by the median nuclear centroid $c_{\mathrm{ref}}$ and the median nuclear orientation $\theta_{\mathrm{ref}}$ across the timecourse. The per-frame translation was computed from the 5-frame median-smoothed centroid trajectory $\tilde{c}(t)$:

$$\mathrm{shift}(t) = c_{\mathrm{ref}} - \tilde{c}(t).$$

A rotation correction $\Delta\theta(t)$, derived from the principal-axis orientation of the nuclear mask, was applied only when it was both substantial ($|\Delta\theta| > 3°$) and well-defined (mask eccentricity > 0.6); this gating prevents spurious rotation estimates for near-circular nuclei whose orientation is poorly determined. Each hub coordinate was translated by $\mathrm{shift}(t)$ and, where the rotation gate was satisfied, rotated by $-\Delta\theta(t)$ about $c_{\mathrm{ref}}$.

#### Hub tracking

Registered hub coordinates were linked between consecutive frames by global nearest-neighbor assignment, formulated as a linear assignment problem and solved with MATLAB's matchpairs (*5*). The assignment cost was the Euclidean distance between a track's last position and each candidate detection; assignments with displacement exceeding 45 pixels were forbidden. Unassigned detections initiated new tracks (births). A track that failed to link in a given frame was retained for up to one frame (memory = 1) to bridge single-frame detection gaps before being terminated.

#### Structural lifetime and survival analysis

For each hub track, the structural lifetime was defined as

$$\tau = ( t_{\text{last}} - t_{\text{first}} + 1 ) \cdot \Delta t,$$

where $t_{\text{first}}$ and $t_{\text{last}}$ are the first and last frames in which the hub was detected. Tracks present in the first frame (left-censored) or the last frame (right-censored) were treated as censored, since one or both endpoints were unobserved. The structural-lifetime distribution was compiled from fully uncensored tracks—those for which both formation and dissolution were observed within the timecourse.

To incorporate right-censored tracks, a Kaplan-Meier product-limit estimate of the survival function was computed:

$$S(t) = \prod_{t\_i \leq t} ( 1 - d_i / n_i ),$$

where $d_i$ is the number of dissolution events observed at lifetime $t_i$ and $n_i$ the number of tracks still at risk (left-censored tracks excluded). The structural lifetime half-life was taken as the lifetime at which $S(t) = 0.5$.

#### 3.3.3 Enhancer-promoter tracking and kinetics

Enhancer-promoter (E-P) communication was measured in living cells by simultaneously tracking three fluorescently labeled loci: the enhancer (SNAP-JF552), the promoter (Halo-JF646), and the nascent transcription site reported by the MS2-MCP system. For each cell, a full *z*-stack and its maximum-intensity projection (MIP) were acquired at every time point and imported with Bioformats; lateral and axial voxel sizes were taken from the CZI metadata. Two-dimensional detection was first performed on the MIP for speed, and each detected locus was then localized in three dimensions by fitting the corresponding *z*-stack volume. All analysis was implemented in MATLAB (MathWorks).

##### Track initialization and user inputs

Tracking was seeded by peak calling on the first frame, which returned the seed coordinates and per-channel detection-sensitivity parameters. For every pair, the enhancer was designated the reference locus and tracked first; the promoter was tracked second, with its search seeded from the reference position in each frame. The end of the analyzed window was set manually: maximum-intensity projections were inspected frame by frame, and the last frame at which both loci remained unambiguously visible was recorded as the stop frame and supplied as a user input. Frames beyond the stop frame were excluded.

#### Two-dimensional tracking and three-dimensional localization

Locus positions were updated in two stages at every time point: a fast two-dimensional detection on the MIP that propagated the trajectory from one frame to the next, followed by a sub-voxel three-dimensional refinement on the corresponding *z*-stack volume. The same two-step procedure was applied to all three channels (enhancer, promoter, and MS2 site); only the detection sensitivity and the search radius differed.

To improve detectability of dim puncta, each MIP frame of the locus channel was first denoised by adaptive contrast stretching, with a channel-specific stretch parameter $m$ supplied by the auto-initialization routine.

A relative intensity threshold $T = m \cdot \max(I)$ was set as a fixed fraction of the brightest pixel in the current frame, which automatically compensates for slow global intensity changes (due to photobleaching). Candidate spots were then identified as local intensity maxima exceeding $T$ using pkfnd with a minimum peak separation of 3 pixels(*3*).

To enforce temporal continuity, candidate peaks were retained only if they fell within a search radius $R_{\text{search}}$ of the previous frame's locus position $(x_{t-1}, y_{t-1})$, i.e.

$$\sqrt{[(x_t - x_{t-1})^2 + (y_t - y_{t-1})^2]} \leq R_{\text{search}},$$

with $R_{\text{search}}$ = 30, 25, and 20 pixels for the reference locus, the seeded locus, and the MS2 site, respectively. The dimmer locus was seeded from the reference locus's refined position in the same frame, exploiting the expected spatial proximity of the two loci to constrain its search. Among the gated candidates, the pixel with the highest intensity was selected as the spot in that frame.

A 17 × 17-pixel ROI (half-width 8 pixels) was cropped around the integer-pixel position of the selected peak, clipped to the image boundaries when the peak lay close to an edge. A six-parameter two-dimensional Gaussian with a constant background offset was then fit to this ROI by nonlinear least squares (trust-region-reflective algorithm; MATLAB lsqcurvefit), using the model

$$I(x, y) = A \cdot \exp\{ -[ (x - x_0)^2 / (2\sigma_x^2) + (y - y_0)^2 / (2\sigma_y^2) ] \} + B,$$

where $(x_0, y_0)$ is the spot center, $\sigma_x$ and $\sigma_y$ the Gaussian widths, $A$ the peak amplitude, and $B$ the background offset. The local fit coordinates were then mapped back to the global image frame to yield the sub-pixel locus position $(\hat{x}_t, \hat{y}_t)$. Fitting on a small ROI rather than the full frame both accelerates convergence and isolates the spot from neighboring puncta and structured background.

Using the refined two-dimensional position $(\hat{x}_t, \hat{y}_t)$ together with the axial position $\hat{z}_{t-1}$ from the previous frame as an initial guess, the locus was then localized in three dimensions by fitting an anisotropic three-dimensional Gaussian with constant background to the local *z*-stack volume (radius 10 pixels in $x, y$; routine fit_Gaussian3D):

$$I(x, y, z) = A \cdot \exp\{ -[ (x - x_0)^2 / (2\sigma_x^2) + (y - y_0)^2 / (2\sigma_y^2) + (z - z_0)^2 / (2\sigma_z^2) ] \} + B,$$

yielding the refined three-dimensional center $(x_0, y_0, z_0)$, which was converted to physical units using the voxel spacing. The two-step design—fast adaptive 2D propagation followed by 3D sub-voxel refinement—exploits the speed of MIP-based detection while preserving full three-dimensional localization precision for distance measurements. If pkfnd returned no candidates within the gated search region, the previous frame's position was carried forward and rescue fitting was attempted (see below).

#### Fit-quality control

Each three-dimensional fit was scored by its coefficient of determination $R^2$. When no spot was detected in a frame, or when the fit from the tracked position was poor ($R^2 \leq 0.2$), the locus was re-localized by re-fitting over a wider region centered on the previous frame's position, rescuing the trajectory through transient detection failures.

#### Nascent-transcription (MS2) readout

At each time point the MS2 transcription site was localized in the MS2-MCP channel (search seeded from the reference-locus position) and its intensity quantified as the mean signal within a fixed circular aperture (radius 5 pixels) centered on the fitted site; when no MS2 spot was detected, the site was scored as absent and the intensity sampled at the promoter position. The resulting MS2 intensity trajectory was idealized into ON/OFF transcriptional states using the same variational Bayesian hidden Markov model described above (vbFRET;(*4*)), and the two-state idealization was converted to a binary ON/OFF sequence. Intensities were additionally min-max normalized per trajectory for visualization.

#### Enhancer-promoter distance

The instantaneous three-dimensional E-P separation was computed from the fitted locus centers as

$$d(t) = \surd[\, (x_{\mathrm{E}} - x_{\mathrm{P}})^2 + (y_{\mathrm{E}} - y_{\mathrm{P}})^2 + (z_{\mathrm{E}} - z_{\mathrm{P}})^2 \,],$$

and reported in nanometers. A two-dimensional (lateral) separation was also computed analogously from the $x$, $y$ coordinates for reference. The 3D E-P distance traces, compiled across cells and conditions, were the input to the contact-kinetics analysis below.

#### Chromatic correction

Channel-to-channel chromatic offsets were measured using 200 nm TetraSpeck fluorescent microspheres mounted on a glass slide. Each bead carries dyes spanning all imaging channels and therefore reports the position of a single physical object in every channel, so bead size does not affect the measured offset. Bead fields were acquired with the same objective (Apochromat 63×/1.4 NA), immersion medium (Immersol 518F), filters, axial range and z-step (200 nm) as the live-cell movies. Bead centroids were localized in 3D in each channel with the same Gaussian fitting routine used for chromatin loci and hubs. Matched bead coordinates were used to determine the 3D offset of each channel relative to a common reference channel, and all locus and hub coordinates were transformed into the reference frame before distances were computed.

#### Localization precision and definition of the E-P contact threshold.

Three-dimensional localization precision was characterized for each laser line from drift-corrected trajectories of immobilized multispectral beads (Fig. S7B; Table S8). For the two channels primarily used in E-P imaging, the single-locus precision (1 s.d.) was $\sigma_x$ = 13.0 nm, $\sigma_y$ = 14.0 nm, $\sigma_z$ = 37.3 nm at 561 nm and $\sigma_x$ = 10.5 nm, $\sigma_y$ = 10.3 nm, $\sigma_z$ = 44.7 nm at 642 nm, reflecting the expected anisotropy of SIM, in which axial precision is limited by the elongated point-spread function and the 200 nm z-sampling. Because the instantaneous E-P separation is computed from two independently localized loci, the precision of each component of the separation vector is the quadrature sum of the two single-locus precisions, giving $\sigma_{\Delta x} \approx 16.7$ nm, $\sigma_{\Delta y} \approx 17.4$ nm and $\sigma_{\Delta z} \approx 58.2$ nm. The root-mean-square localization contribution to the measured 3D separation is therefore ≈ 63 nm and is dominated by the axial term, whereas the lateral-only contribution is ≈ 24 nm. Consequently, two loci in true physical contact will still register a non-zero 3D distance, a baseline further inflated by the genomic offset between each fluorescent array and its target element. Using Monte Carlo sampling to estimate this non-zero 3D distance for coincident loci, we calculated a median apparent separation of 47.16 nm and a $95^{th}$ percentile of 116.6 nm.

We therefore established a proximity threshold ($d_c$) of 120 nm, which captures ≈ 95% of genuinely coincident configurations and caps the false-negative rate from localization scatter, predominantly driven by axial uncertainty, at ≈ 5%. Crucially, this 120 nm proximity threshold lies 2- to 4-fold below the biological spatial scales it must discriminate against: average E-P separation ~300 nm; average BRD4 hub diameter ~ 460 nm. Consequently, the threshold comfortably exceeds measurement noise while remaining sufficiently stringent to avoid scoring generic spatial proximity as physical contact.

All contact- and separation-kinetic comparisons used in the analysis of enhancer-promoter communication, were made between conditions imaged and analyzed identically, so that $d_c$ enters as a common reference rather than an absolute physical contact distance.

| Laser line | X loc. error (nm) | Y loc. error (nm) | Z loc. error (nm) | 2D loc. error (nm) | 3D loc. error (nm) |
| --- | --- | --- | --- | --- | --- |
| **405** | 12.9 | 12.9 | 31.0 | 18.2 | 36.0 |
| **488** | 10.2 | 11.5 | 36.8 | 15.4 | 39.9 |
| **561** | 13 | 14 | 37.3 | 19.1 | 41.9 |
| **642** | 10.5 | 10.3 | 44.7 | 14.7 | 47.1 |

**Table S8:** Localization error characterization across laser lines

#### Contact and separation kinetics

E-P contact dynamics were inferred from the compiled distance traces by applying a physical proximity threshold $d_c = 120$ nm. At each time point, the pair was classified as in contact when $d(t) < d_c$ and as separated otherwise. Maximal runs of consecutive in-contact frames defined individual contact episodes, and maximal runs of consecutive separated frames defined separation episodes; episode durations were obtained by multiplying the run length by the frame interval ($\Delta t = 5$ s) and pooled across all trajectories within a condition.

For each condition, the empirical survival functions of the contact-duration and separation-duration distributions were computed , where $S(\tau)$ is the fraction of episodes lasting longer than $\tau$. In parallel, the pooled E-P 3D distance distribution for each condition was represented as a probability-normalized histogram (25-nm bins) and fit with a Gaussian to summarize the characteristic separation.

Differences between control and perturbation conditions were assessed for both contact-duration and separation-duration distributions using the two-sample Kolmogorov-Smirnov test ($\alpha = 0.05$).

##### 3.3.4 Multiplexed tracking of chromatin loci, protein hubs and MS2 RNA

To relate protein-hub proximity to enhancer-promoter (E-P) communication and transcriptional output, chromatin loci, the BRD4 protein hub (hub), and the nascent RNA reported by MS2-MCP were localized simultaneously in three dimensions over time and placed in a common physical coordinate frame. Two implementations of increasing complexity were used: a **three-color** assay tracking the enhancer, the BRD4 hub, and nascent RNA; and a **four-color** assay that additionally tracks the promoter. Both share the same locus and MS2 tracking and three-dimensional localization machinery (Section 2.3.3) and the same hub-detection logic; they differ in the number of chromatin loci tracked and in how hubs are searched and assigned. The three-color assay is described first, and the four-color extension is built on top of it.

###### Three-color assay: enhancer, BRD4 hub, and nascent RNA

Three channels were acquired as paired full *z*-stacks and maximum-intensity projections (MIP): nascent RNA (MS2-MCP), the enhancer (SNAP-JF552), and the BRD4 hub (JF646), at a lateral voxel size of 0.0313 µm. The enhancer locus was tracked through the timecourse using the two-stage procedure described in Section 2.3.3, adaptive contrast stretching, pkfnd detection within a search region centered on the previous position, a six-parameter 2D Gaussian fit on a local ROI, and three-dimensional sub-voxel refinement by fitting an anisotropic 3D Gaussian to the *z*-stack volume—with $R^2$-gated rescue fitting and axial-jump correction. The MS2 site was localized in the MS2 channel seeded from the enhancer position, its intensity quantified within a fixed circular aperture (radius 5 pixels), and the resulting trajectory idealized into ON/OFF transcriptional states with the variational Bayesian hidden Markov model (vbFRET;(*4*)).

The BRD4-hub channel was segmented per frame. After contrast-stretch denoising, an intensity threshold that adapts to frame brightness was computed from the standard deviation of the hub-channel pixel intensities:

$$T_{\mathrm{c}}(k) = N_0 \cdot \sigma_{\mathrm{I}}(k) \,/\, \sigma_{\mathrm{I}}(k_0),$$

where $\sigma_{\mathrm{I}}(k)$ is the standard deviation of the hub-channel intensities in frame $k$, $k_0$ the reference (start) frame, and $N_0$ a baseline nuclear-intensity constant; scaling by $\sigma_{\mathrm{I}}(k)/\sigma_{\mathrm{I}}(k_0)$ compensates for global intensity changes (e.g., photobleaching) across the movie. The frame was binarized at $m \cdot T_{\mathrm{c}}$ ($m = 3$), connected components smaller than 10 pixels were removed, and the binary mask was multiplied back onto the raw image to yield a masked intensity image retaining only candidate hubs.

Hubs were detected and localized relative to the enhancer position. Starting from a small disk around the enhancer, the search radius was expanded in fixed increments until at least one candidate exceeded the detection threshold (pkfnd, threshold $m \cdot T_{\mathrm{c}}$). Each candidate was fit with a 2D Gaussian to obtain its lateral footprint—size taken as the geometric mean of the fitted widths, $s = \sqrt{(\sigma_{\mathrm{x}}\sigma_{\mathrm{y}})}$, aspect ratio $\mathrm{AR} = \max(\sigma_{\mathrm{x}}, \sigma_{\mathrm{y}}) \,/\, \min(\sigma_{\mathrm{x}}, \sigma_{\mathrm{y}})$, and brightness from the fitted amplitude—and was localized in three dimensions by an anisotropic 3D Gaussian fit to the hub *z*-stack. Candidates were ranked by their 3D distance to the enhancer and accepted greedily nearest-first, subject to a minimum inter-hub separation of 500 nm so that the retained hubs are spatially distinct. If fewer than three distinct hubs were found within the initial disk, the search continued outward in concentric annular rings. The three nearest distinct hubs were assigned as the primary, secondary, and tertiary hubs.

From the fitted coordinates, instantaneous 3D (and lateral 2D) separations were computed in nanometers between the enhancer and the MS2 site (when transcription was ON), between the enhancer and each of the three hubs, and between the MS2 site and the primary hub, using the Euclidean distance in nm

$$d = \sqrt{[\, (\Delta x)^2 + (\Delta y)^2 + (\Delta z)^2 \,]} \times 1000.$$

#### Four-color assay: enhancer, promoter, BRD4 hub and nascent RNA

The four-color assay extends the three-color scheme by tracking a fourth channel—the promoter—so that the enhancer, the promoter, the BRD4 hub, and nascent RNA are followed together (channels: MS2 at 405 nm, enhancer at 488 nm, promoter at 561 nm, hub at 642 nm). The enhancer-tracking, MS2 readout, and hub-detection (adaptive thresholding, binarization, size filtering) steps are identical to the three-color assay; the following describes only what is added or modified.

The promoter was tracked with the same two-stage detect-and-fit procedure as the enhancer, with its per-frame search seeded from the enhancer position in the same frame (exploiting their expected proximity) and a smaller lateral search radius. When a poor 3D fit was obtained, the promoter was re-localized from the enhancer's current 3D position over a wider region.

Because four-color acquisition lowers per-channel signal, frames in which no punctum was detected for a locus were skipped (the previous position estimate was carried forward and the frame marked as missing), missing frames were subsequently filled by linear interpolation along each coordinate, and the axial-jump correction threshold was relaxed relative to the three-color assay to accommodate the longer effective frame interval.

In the four-color assay, the hub closest to a given chromatin locus is the quantity of interest, so the hub search returns a single nearest hub per anchor. As before, the search radius is expanded until a candidate is found, and each candidate is fit with a 2D Gaussian; here the fit is scored by its coefficient of determination,

$$R^2 = 1 - \mathrm{SS}_{\mathrm{res}} / \mathrm{SS}_{\mathrm{tot}}, \quad \mathrm{SS}_{\mathrm{res}} = \Sigma\, (I - \hat{I})^2, \quad \mathrm{SS}_{\mathrm{tot}} = \Sigma\, (I - \bar{I})^2,$$

evaluated over the fitting patch. When the fit is acceptable ($R^2 \geq 0.2$), the Gaussian center is refined in three dimensions as above. When the fit is poor ($R^2 < 0.2$)—typical for irregular or merging hubs that are poorly approximated by a Gaussian—the routine falls back to a model-free estimate: the lateral position is taken from an intensity-weighted centroid (cntrd), and the axial position from the intensity-weighted centroid of the $z$-profile at that pixel,

$$z_0 = \Sigma_z\, z \cdot I(z) / \Sigma_z\, I(z).$$

Each retained hub is reported with its 3D position, size, brightness, $R^2$, and distance to the anchoring locus. The search was run twice per frame: anchored to the enhancer (giving the enhancer-associated hub) and, when the promoter was successfully localized, anchored to the promoter (giving the promoter-associated hub).

In addition to the E-P separation, matched and cross 3D/2D distances were computed in nanometers: enhancer-to-enhancer-hub and promoter-to-promoter-hub (matched), as well as enhancer-to-promoter-hub and promoter-to-enhancer-hub (cross), allowing the spatial relationship of each locus to its own and to the partner locus's nearest hub to be tracked over time.

##### 3.3.5 Evaluation of BRD4/MED14 hub colocalization

Spatial colocalization between BRD4 and MED14 hubs (hubs) was evaluated from two-color super-resolution images using two complementary measures: an object-based proximity test on detected hub centroids and an intensity-based overlap analysis using Manders' colocalization coefficients. Hubs were detected and sized independently in each channel within segmented nuclei, classified as colocalized or isolated, and the two readouts compared between these populations. MED14 (mScarlet, 561 nm channel) and BRD4 (HaloTag JF646, 642 nm channel) maximum-intensity projections were analyzed at a lateral pixel size of 0.0313 µm.

###### Nuclear segmentation and hub detection

Nuclei were segmented with Cellpose ((*2*); nuclear diameter 400 pixels) on the BRD4 channel, yielding one labeled mask per nucleus. Hubs were then detected separately in each channel and assigned to nuclei. For each nucleus, a detection threshold was set adaptively from the mean intensity within the (undilated) nuclear mask,

$$T_{\text{det}} = c \cdot \mu_{\text{nuc}}, \quad c = 3,$$

where $\mu_{\text{nuc}}$ is the mean intensity of that channel within the nucleus. To capture hubs lying at or just beyond the nuclear boundary, the mask was dilated by 10 pixels (the threshold itself being computed from the undilated interior), and local intensity maxima exceeding $T_{\text{det}}$ were detected within the dilated region using pkfnd (minimum peak separation 15 pixels;(*3*)). Peaks falling outside the dilated mask were rejected, and the retained peaks were refined to sub-pixel centroids with the intensity-weighted centroid routine cntrd (21-pixels window).

###### Hub sizing and size filtering

Each detected hub was sized on a local, background-subtracted region of interest. The local background and its variation were estimated in a surrounding region (radius 20 pixels) and subtracted from the ROI, with negative values clipped to zero. Individual hub sizes were computed using the Feret diameter, obtained by Otsu-thresholding the normalized ROI, retaining the central connected component, and averaging the maximum and minimum Feret diameters,

$$D_{\text{Feret}} = ( F_{\text{max}} + F_{\text{min}} ) / 2.$$

Aspect ratios were recorded from both the Gaussian widths and the Feret diameters. Objects with a 2D-Gaussian FWHM below 200 nm were discarded as noise, leaving a filtered set of hubs per channel, each annotated with its refined centroid, size descriptors, and parent nucleus.

###### Object-based (proximity) colocalization

Pairwise Euclidean distances were computed between all MED14 and BRD4 hub centroids. For each hub, the distance to its nearest partner-channel hub, $d_{\text{NN}}$, was found, and the hub was classified as colocalized when this distance fell within a fixed proximity cutoff based on a previous study,

$$d_{\text{NN}} \leq d_{\text{c}}, \quad d_{\text{c}} = 300 \text{ nm},$$

and as isolated otherwise. We chose this physical threshold based on a previous study (*6*). This yielded, for each channel and for each nucleus, the fraction of colocalized hubs (MED14→BRD4 and BRD4→MED14) and the full distribution of nearest-neighbor distances. The same proximity criterion was applied within each nucleus to label individual hubs as colocalized or isolated for the population comparisons below.

##### Intensity-based colocalization: Manders' coefficients

Intensity overlap was quantified for each hub using Manders' colocalization coefficients (*7*). Colocalization was evaluated locally using the following approach: $\mathbf{\Omega}$ denotes the set of pixels in a square ROI of 10 × 10 pixels (~310 × 310 nm) centered on the hub, restricted within the parent nuclear mask. $I_{\mathrm{MED14}}(x)$ and $I_{\mathrm{BRD4}}(x)$ denotes the background-corrected intensities at pixel $x$ in the two channels. A pixel was counted as carrying partner signal if its intensity exceeded a per-nucleus threshold. Defining the above-threshold pixel sets within the ROI as

$$\Omega_{\mathrm{BRD4}} = \{ x \in \Omega : I_{\mathrm{BRD4}}(x) > T_{\mathrm{BRD4}} \},$$

$$\Omega_{\mathrm{MED14}} = \{ x \in \Omega : I_{\mathrm{MED14}}(x) > T_{\mathrm{MED14}} \},$$

the two coefficients are the fraction of a channel’s total ROI intensity that falls on partner-positive pixels:

$$M_{\mathrm{MED14}} = \sum_{x \in \Omega_{\mathrm{BRD4}}} I_{\mathrm{MED14}}(x) \; / \; \sum_{x \in \Omega} I_{\mathrm{MED14}}(x)$$

$$M_{\mathrm{BRD4}} = \sum_{x \in \Omega_{\mathrm{MED14}}} I_{\mathrm{BRD4}}(x) \; / \; \sum_{x \in \Omega} I_{\mathrm{BRD4}}(x)$$

Both coefficients range from 0 (no overlap) to 1 (all of that channel’s intensity lies on partner-positive pixels for that hub ROI). The measure is directional rather than symmetric: $M_{\mathrm{MED14}}$ measures how much of the MED14 signal is BRD4-positive. $M_{\mathrm{BRD4}}$ measures how much of the BRD4 signal is MED14-positive.

##### Colocalized-versus-isolated comparison and aggregation

Using the proximity classification, hubs were partitioned into colocalized and isolated populations, and their Manders coefficients were compared both pooled across all nuclei and averaged per nucleus. For each nucleus the analysis recorded hub counts per channel, the colocalized and isolated fractions, the mean $M_1$ (MED14) and $M_2$ (BRD4) of each population, and the size (Gaussian FWHM, radial FWHM, Feret) and nearest-neighbor distance distributions, enabling per-image and across-condition aggregation.

##### Software and data availability

All image analysis was performed with custom MATLAB scripts. Local-maximum spot detection used pkfnd from the Crocker-Grier MATLAB particle-tracking framework (Blair and Dufresne); subpixel localization used lsqcurvefit (MATLAB Optimization Toolbox). Hidden-state idealization used the vbFRET package (*4*). All custom MATLAB codes for image analysis are available at https://github.com/XieLab-LiveGenome/Klf4_transcription_imaging/. Processed live cell imaging data and data plotting codes are archived at Zenodo (DOI: 10.5281/zenodo.21843242).

### 4 Genomics experiments and analysis

#### 4.1 CUT & RUN

CUT & RUN was performed using the EpiCypher CUTANA$^{tm}$ ChIC/CUT&RUN Kit (v6) with minor modifications. A step-by-step protocol was described here: https://www.epicypher.com/wp-content/uploads/cut-and-run-kit-manual_v6.pdf. Briefly, $5 \times 10^5$ cells per reaction were harvested, washed in PBS and resuspended in 100 $\mu L$ of room-temperature (RT) Wash buffer. Cells were added to 10 μL of activated Concanavalin A-coated magnetic beads and incubated for 10 min at RT. The bead-bound cells were collected on a magnetic rack and then resuspended in 50 μL cold f buffer containing ~0.5 μg of primary antibody and incubated overnight at 4°C on a nutator. Primary antibodies used for CUT&RUN were directed against RAD21 (Abcam, catalog no. ab154769), BRD4 (Bethyl Laboratories, catalog no. A301-985A50), and BRG1 (ABclonal, catalog no. A2117).

Following primary antibody incubation, the bead-bound cells were washed twice in 200 μL of cold Cell Permeabilization Buffer. Cells were then resuspended in 50 μL of Cell Permeabilization Buffer supplemented with 2.5 μL in-house purified pAG-MNase (stock concentration:1.5 mg/ml) and incubated for 10 minutes at RT. After two additional washes with Cell Permeabilization Buffer, targeted chromatin digestion was initiated by the addition of 1 μL 100 mM Calcium Chloride to 50 μL of Permeabilization Buffer and incubated on a nutator at 4°C for 2 hours to allow antibody-directed pAG-MNase cleavage. The reaction was stopped by adding 33 μL Stop Buffer. The samples were incubated at 37°C for 10 minutes to release the cleaved chromatin fragments. The resulting DNA was purified using DNA purification beads at a 1.8x volumetric ratio and eluted in 17 μL of 0.1X TE buffer.

Sequencing libraries were constructed from purified CUT&RUN DNA using the NEBNext Ultra II DNA Library Prep Kit, with specific modifications to retain sub-100 bp fragments. During the end-preparation step, 30 minutes at 20°C followed by 60 minutes at 50 °C were used. To prevent over-amplification, optimal PCR cycles (typically 12-14) were determined by pre-amplification qPCR. The following PCR conditions were used to favor amplification of small fragments: 98 °C 30s, 12-14 cycles of (98 °C 10s, 65 °C 20s annealing/extension), 65 °C 5 min. Final libraries were purified using a 1.2x ratio of AMPure XP beads. Library quality, concentration, and size were assessed on an Agilent TapeStation 4150. Libraries were pooled and sequenced on the Illumina NovaSeq X Plus platform using 150 bp paired-end reads.

#### 4.2 ATAC-seq

ATAC-seq was performed as described previously with minor modifications (*8*). Briefly, mESCs were dissociated into a single-cell suspension using Trypsin, and $5 \times 10^4$ viable cells were harvested per reaction. Cells were pelleted by centrifugation and resuspended and nuclei were isolated by lysis in ATAC-Resuspension Buffer (10 mM Tris-HCl pH 7.4, 10 mM NaCl, 3 mM $MgCl_2$, 0.1% NP-40, 0.1% Tween-20, and 0.01% Digitonin) on ice for 3 minutes, followed by centrifugation to collect the nuclear pellet.

Chromatin tagmentation was immediately performed by resuspending the nuclear pellet in a 50 μL transposition reaction mixture containing 25 μL 2x TD buffer, 0.5 μL transposase, 18.5 μL PBS, 0.5 μL 1% digitonin, 0.5 μL 10% Tween-20 and 5 μL H2O. The final transposase concentration was 80 nM. The reaction was incubated at 37 °C for 30 minutes in a thermomixer with agitation at 1000 RPM. Tagmented DNA was subsequently purified using the Zymo DNA Clean & Concentrator-5 kit according to the manufacturer’s instructions.

Sequencing libraries were constructed using purified DNA and amplification PCR was performed using Nextera primers and NEBNext High-Fidelity PCR Master Mix. Optimal PCR cycles were determined by a test qPCR, and typically fewer than 12 cycles were used. The final libraries were purified using the Zymo DNA Clean & Concentrator-5 kit. Library concentration was determined using a Qubit Fluorometer, and samples were pooled in equimolar ratios. The size distribution of the final pooled library was assessed on an Agilent TapeStation 4150. Sequencing was performed by Novogene on an Illumina NovaSeq X Plus platform using 150 bp paired-end reads.

##### 4.3 $TT_{chem}$-seq

$TT_{chem}$-seq was conducted as described with minor modifications (*9*, *10*). Briefly, approximately $1 \times 10^7$ cells were cultured in 10-cm dishes to 70-80% confluency and metabolically labelled with 1 mM 4-thiouridine (4sU) for 15 min at 37 °C. After labelling, cells were rapidly harvested, and total RNA was extracted using TRIzol reagent (Thermo Fisher Scientific), followed by chloroform extraction and isopropanol precipitation. RNA concentration was measured using the Qubit RNA BR Assay Kit.

To enable absolute quantification, internal RNA spike-ins were added to total RNA at a ratio of 12 ng per 100 μg of total RNA prior to fragmentation. Spike-in preparation followed established protocols (Schwalb et al., 2016). RNA fragmentation was performed via alkaline hydrolysis. Specifically, 20 μL of 1 M NaOH was added to a 100 μL RNA solution, followed by a 20-minute incubation on ice. The reaction was neutralized and purified using Micro Bio-Spin P-30 gel column (Bio-Rad) according to the manufacturer’s instructions.

Fragmented 4sU-labeled RNA was biotinylated using MTSEA biotin-XX linker at a final concentration of 0.1 mg/ml. Biotinylated nascent RNA was enriched using the μMACS Streptavidin Kit (Miltenyi Biotec) according to the manufacturer’s instructions. Sequencing libraries were then prepared from the purified 4sU-RNA using the NEBNext Ultra II RNA Library Prep Kit. PCR cycles were determined via qPCR to prevent over-amplification, with 6-10 cycles typically required. Library quality, concentration, and fragment size distribution were analyzed using an Agilent TapeStation 4150. Libraries were pooled and sequenced by Novogene on an Illumina NovaSeq X Plus platform (paired-end, 150 bp).

##### 4.4 RNA-seq

Cells were cultured under standard conditions until reaching approximately 70-80% confluency. Cells were washed once with cold PBS and harvested directly in TRIzol reagent (Thermo Fisher Scientific) according to the manufacturer’s instructions. Total RNA was purified via chloroform phase separation and isopropanol precipitation. RNA pellets were washed with 75% ethanol, air-dried briefly, and resuspended in nuclease-free water. RNA concentration was measured using the Qubit RNA BR Assay kit.

For each sample, 1 μg of total RNA was used as input for RNA-seq library preparation. Polyadenylated mRNA was enriched using the NEBNext Poly (A) mRNA Magnetic Isolation Module (New England Biolabs). Purified mRNA was fragmented and used for first- and second-strand cDNA synthesis. Strand-specific libraries were then generated using the NEBNext Ultra II RNA Library Prep Kit according to the manufacturer’s protocol, including end repair, adaptor ligation, size selection, and PCR enrichment. Final libraries were pooled and sequenced on an Illumina NovaSeq X Plus platform (paired-end, 150 bp).

##### 4.5 Region Capture Micro-C (RCMC)

RCMC experiment was performed in two stages: a standard Micro-C library generation followed by hybridization-based capture of the region of interest (*11*, *12*). Cells were counted using a LUNA-II automated cell counter, and $1 \times 10^7$ cells were harvested for each sample. Cells were crosslinked with freshly prepared 1% formaldehyde for 10 minutes at room temperature. The reaction was quenched with Tris-HCl (pH 7.5) to a final concentration of 0.375M. To further stabilize long-range chromatin interactions, cells were subjected to a second crosslinking step with 3 mM freshly prepared disuccinimidyl glutarate (DSG) for 45 min at room temperature. After a second quench step and PBS washes, cells were aliquoted into technical replicates of $5 \times 10^6$ cells, snap-frozen in liquid nitrogen, and stored at -80°C until use.

Chromatin was fragmented using Micrococcal Nuclease (MNase). To determine the optimal chromatin digestion condition, we performed a five-point MNase titration using 5-60 units per $1x10^6$ cells. A concentration of ~20 U/$10^6$ cells was identified as optimal condition, yielding a distribution of 80-90% mononucleosomes and 10-20% dinucleosomes. To account for minor variations in cell counting, a pilot digestion was performed on a $1 \times 10^6$ cell aliquot for each sample before scaling to the remaining $4 \times 10^6$ cells.

For Micro-C library construction, nuclei were isolated in Micro-C Buffer #1 (50 mM NaCl, 10 mM Tris-HCl pH 7.5, 5 mM MgCl2, 1 mM CaCl2, 0.2% NP-40 and 1 x Protease Inhibitor Cocktail) for 20 minutes on ice. Mnase digestion was carried out at 37 °C for 10 minutes with shaking (1,000 RPM) and digestion was stopped by the addition of 4 mM EGTA and heat inactivation at 65 °C for 10 minutes. To generate ligation-compatible chromatin ends, MNase-digested chromatin was incubated with T4 polynucleotide kinase in end-repair buffer (1 x NEBuffer 2.1, 2 mM ATP, 5 mM DTT) at 37 °C for 15 minutes and then treated with Klenow Fragment for 15 min at 37 °C. Chromatin ends were labelled with biotin-dATP and biotin-dCTP (66 nM each) at room temperature for 45 minutes. Following heat inactivation and washing, proximity ligation was performed by T4 DNA ligase at 25 °C for 2.5 hours. Non-ligated ends were removed by treating Exonuclease III for 15 minutes at 37 °C.

After reverse crosslinking, DNA was purified via phenol-chloroform-isoamyl alcohol extraction and Zymo spin-column chromatography. Dinucleosomal DNA fragments of approximately 250-400 bp were isolated via low-melting agarose gel purification. Biotinylated junctions were then immobilized on Dynabeads Streptavidin C1 beads, and on-bead sequencing library construction was performed using the NEBNext Ultra II DNA Library Prep kit. PCR cycle numbers were optimized via qPCR and gel-quantification to maximize complexity while minimizing PCR duplicates, with typically 9-10 cycles used.

To capture for the *Klf4* region, 80-mer biotinylated DNA probes were designed by Twist Bioscience to tile the 500-kb interval spanning the *Klf4* locus on mouse chromosome 4 (chr4:55.2-55.7 Mb, mm10). Pools of 10-16 Micro-C libraries, corresponding to 1.5-2.0 μg total library DNA, were hybridized to the custom probe panels in the presence of Universal Blockers and Mouse Cot-1 DNA following the Twist Bioscience’s Standard Hybridization Target Enrichment v2 protocol. Hybridization was performed at 70 °C for 16 hours. Captured DNA fragments were isolated using the streptavidin beads and amplified with eight post-capture PCR cycles using Equinox Library Amp Mix (Twist Bioscience). Final RCMC libraries were assessed on an Agilent TapeStation 4150 and sequenced on the Illumina NovaSeq X Plus platform (paired-end, 150 bp).

#### 4.6 High-throughput sequencing

All sequencing libraries were submitted to Novogene and sequenced on an Illumina NovaSeq X Plus platform using paired-end 150-bp reads.

#### 4.7 Computational analysis

##### 4.7.1 Sequencing data processing and computational analysis

Paired-end 150-bp reads were generated for all sequencing assays. Raw sequencing reads were first assessed for read quality and adaptor sequences were removed using Cutadapt (v4.2) (*13*). Trimmed reads were mapped to the mouse reference genome (mm10) using STAR (2.7.10b) (*14*) for RNA-seq and TT-seq. For TT-seq, reads were additionally mapped to spike-in reference sequences to enable spike-in-based normalization when global shift happens. ATAC-seq and CUT&RUN reads were aligned using Bowtie2 (v2.5.2) (*15*) with the ‘--local’ and ‘--no-discordant’ options to allow sensitive local alignment while retaining properly paired fragments. Resulting alignments were processed using SAMtools (v1.18) (*16*). Unless otherwise stated, downstream analyses were restricted to properly paired reads using -f 2 and reads with mapping quality $\geq 7$ using -q 7.

For RNA-seq and TT-seq, gene-level count matrices were generated using HTSeq-count (v2.0.2) (*17*). For RNA-seq, reads overlapping annotated exons were counted using exon features (-t exon). For TT-seq, reads were quantified across the full gene annotations to capture nascent transcription signal distributed across both exonic and intronic regions. Count matrices were loaded into R and differential expression analysis was performed using the R package DESeq2 (v1.40.1) (*18*) using negative-binomial generalized linear models as implemented. Genes with an adjusted p-value < 0.01 and an |log2 fold change| >= 0.76 were considered significantly differentially expressed. For *Klf4* expression quantification in TT-seq data, spike-in normalization was additionally applied using the internal RNA spike-in reads to correct for global differences.

For ATAC-seq, open chromatin regions were identified from filtered paired-end alignments using MACS2 (v2.2.7.1) (*19*) with paired-end BAM input (-f BAMPE), the moue genome size option ( -g mm), and the default peak-calling threshold of -q 0.0001. Peak sets were used to define candidate accessible chromatin regions for downstream quantitative analysis. Fragment counts over ATAC-seq peak regions were quantified using HTSeq-count, and differential accessibility analysis was performed using DESeq2.

For CUT&RUN datasets, filtered paired-end alignments were used to generate normalized genome-wide coverage profiles for visualization of protein occupancy at loci of interest. Coverage tracks were normalized by the total number of mapped reads. CUT&RUN bigWig files were visualized in IGV genome browser (*20*), with analyses focused on Klf4-associated enhancers. For genome-wide global analyses, regions marked by SOX2 occupancy were used as representative pluripotency-associated enhancers. Publicly available SOX2 CUT&RUN data with IgG input generated from mESC cultured under 2i conditions were downloaded from GSE224292, and SOX2 peaks were called using Sparse Enrichment Analysis for CUT&RUN (SEACR, v1.3) (*21*) with default parameters.

All normalized coverage tracks were generated from filtered BAM files in bigWig format using the GenomicAlignments(v1.36.0) and GenomicRanges packages (v1.52.0) in the R/Bioconductor environment (*22*, *23*). Coverage tracks were generated in a strand-specific manner for TT-seq and RNA-seq, and in an unstranded manner for ATAC-seq and CUT&RUN assays. For TT-seq, DESeq2 size factors were used for normalization, and spike-in normalization was additionally applied where indicated.

##### 4.7.2 RCMC data analysis

Paired-end 150-bp reads were generated for RCMC libraries, and valid RCMC contract read pairs were obtained using the HiC-Pro pipeline (v3.1.0) (*24*). Briefly, paired reads were aligned independently to the mm10 reference genome using Bowtie2 in ‘very sensitive’ mode. Read pairs with multi-alignments, low mapping quality, singleton alignments, invalid ligation products, and PCR duplicates were discarded according to the HiC-Pro filtering workflow. All remaining valid pairs were retained for downstream analysis.

To focus the analysis on the captured Klf4 locus and we followed a previously established RCMC normalization strategy (*11*), we used pairtools (v0.3.0) (*25*) to retain read pairs in which both mates mapped within the *Klf4* captured region. The following command line was used:

```
pairtools select "(chrom1 == 'chr4' and pos1 >= 55200000 and pos1 <= 55700000) and (chrom2 == 'chr4' and pos2 >= 55200000 and pos2 <= 55700000) "
```

These filtered pairs were converted to .cool format at 100-bp bin size, and multi-resolution .mcool files were generated using Cooler (v0.10.2) (*26*) for downstream analyses. To enable quantitative comparison across experimental conditions, such as control and dTAG-treated samples, contact matrices were downsampled to comparable sequencing depth based on number of valid pairs using FAN-C (v0.9.28) (*27*) with fanc hic –downsample command.

For quantitative analyses, two independent commonly used normalization methods were applied: Iterative Correction and Eigenvector decomposition (ICE) and VC-SQRT normalization, using FAN-C with fanc hic -n -m ICE or fanc hic -n -m VC-SQRT, respectively. Results from both normalization approaches were compared side-by-side to ensure that the observed changes in chromatin contacts were not dependent on a single normalization strategy. Final normalized contact matrices were visualized at 5-kb resolution via fancplot.

Virtual-4C analyses were performed by extracting normalized contact profiles from 5-kb resolution matrices. Viewpoint-centered interaction profiles were plotted using Klf4 promoter as the anchor and across the Klf4 locus to visualize changes in contacts between Klf4 enhancers and promoter. For statistical analysis, observed/expected-normalized contacts were used to enable robust comparison of interaction strength. Statistical significance for Klf4 enhancer-promoter interactions was assessed using a paired Student’s t test across four 5-kb bins spanning the full Klf4 super-enhancer region from E1 to E3.

Genomic distance-decay curves, representing expected contact frequency as a function of genomic distance, were calculated from normalized matrices using the fanc expected command. To assess biological reproducibility among RCMC libraries, sample correlation matrices were generated using HiCExplorer (v3.7.6) (*28*) hicCorrelate at 10-kb resolution using raw contact matrices. To benchmark RCMC against publicly available Micro-C data, we used a previously published deeply sequenced mESC Micro-C dataset, and preprocessed .mcool files were downloaded from GSE130275.

### Supplementary Figures

#### Fig. S1.

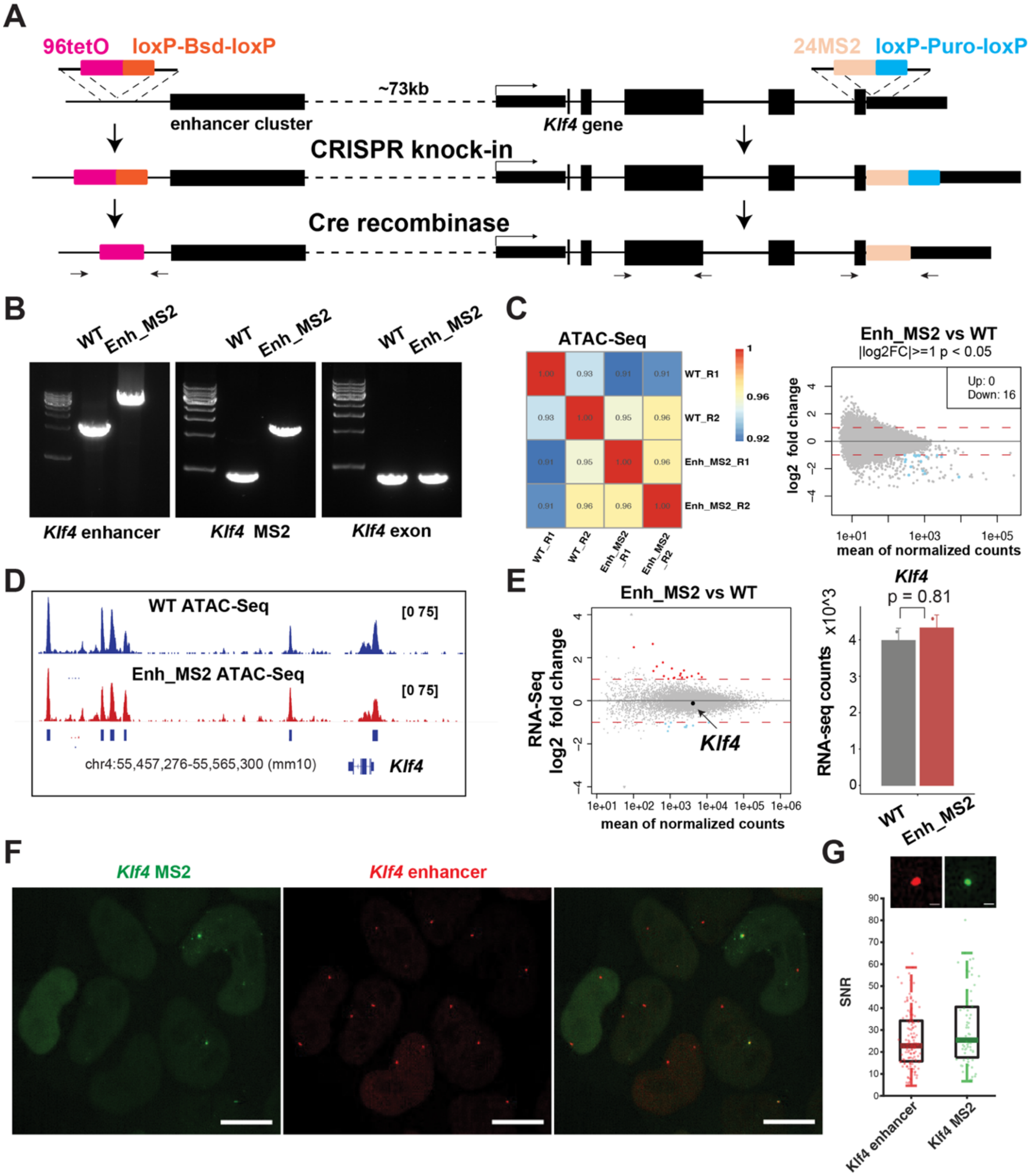



**Fig. S1: Endogenous labelling of the enhancer cluster and the transcription site Klf4 pluripotency gene**: **A)** Schematic showing 96 copies of the *tetO* array inserted 5 kb upstream of the enhancer cluster, and 24 copies of MS2 stem-loops inserted into the 3′ UTR of the *Klf4* gene, **B)** PCR genotyping to validate the insertion of tetO arrays and MS2 arrays, insertions did not impoact the Klf4 exon region, **C-D**) ATAC-seq analyses demonstrating no impact on chromatin accessibility due to enhancer/MS2 labelling, **E)** RNA-seq analyses showing no significant changes in transcription of the *Klf4* gene and genome-wide due to enhancer/MS2 labelling, N=2 replicates, **F)** Representative image showing live cell visualization of the Klf4 enhancer using TetR SNAPTag (JF552 SNAP ligand) fusion protein, and Klf4 transcription sites with MCP-mStaygold, scale bars: 5 µm, **G)** Inset showing the enhancer and TS spots, along with quantification of SNR over n= 50 cells.

### Fig. S2.

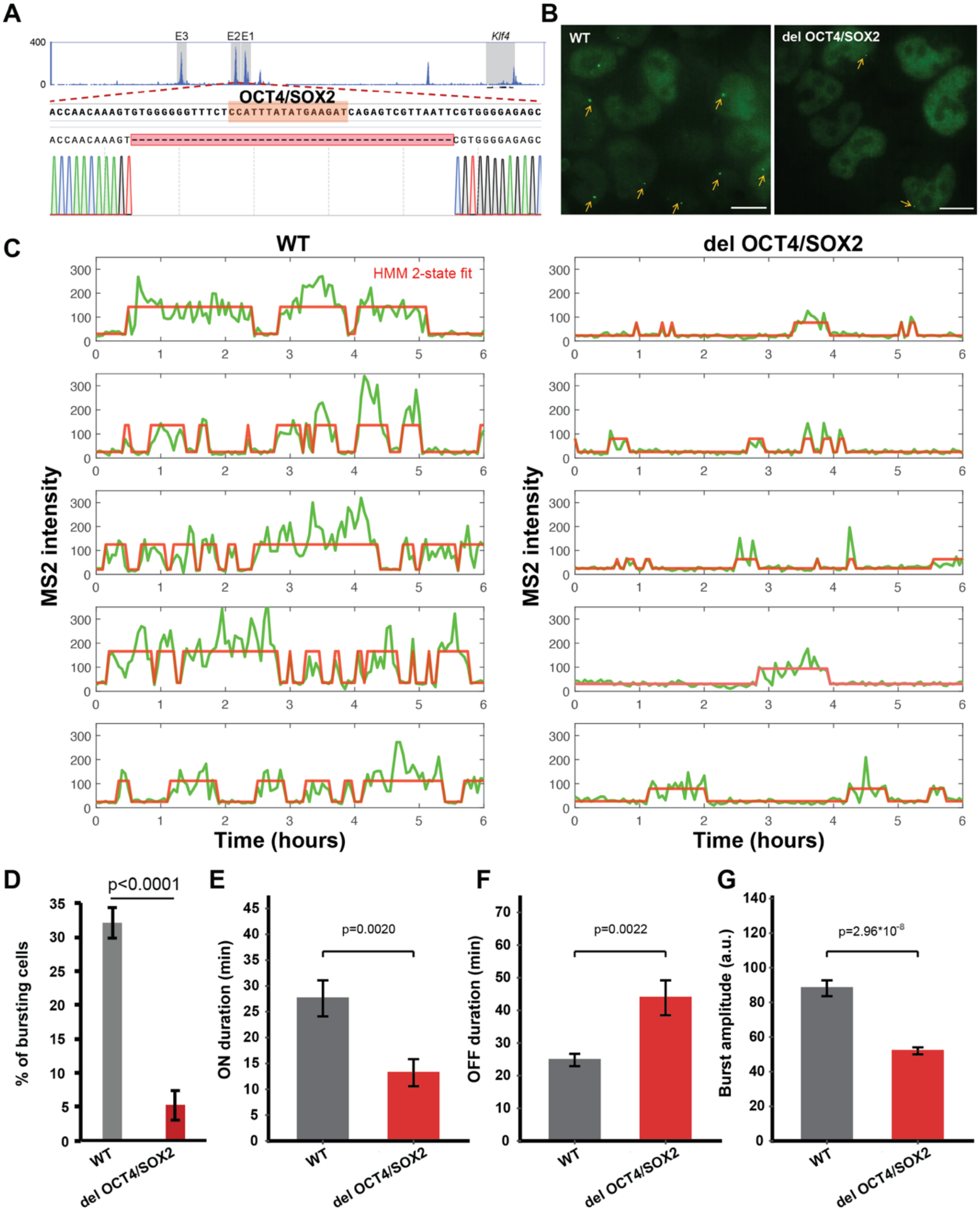


**Fig. S2: Deletion of the OCT4/SOX2 binding motif within the enhancer cluster reduces transcription**: **A)** Schematic showing editing of the Klf4 enhancer cluster, specifically a small (40 bp) OCT4/SOX2 binding motif deletion at enhancer 2, validation of the motif deletion using Sanger sequencing, **B)** Representative images showing reduced occurrence of bursting cells in del OCT4/SOX2 condition compared to WT cells , **C)** Representative temporal profiles of transcription bursting corresponding to the WT and del OCT4/SOX2 categories, **D)** Quantification of the bursting population reduction in del OCT4/SOX2 cells, WT: 189 bursting in 584 total cells, del OCT4/SOX2: 23 bursting in 439 total cells, Cell counts were pooled from 4 FOVs per genotype. **E,F,G**) Ensemble cell-averaged ON durations **(E)**, OFF durations **(F),** and **G)** burst amplitudes of the WT and del OCT4/SOX2 populations, sample size information in Table S7

**Fig. S3.**

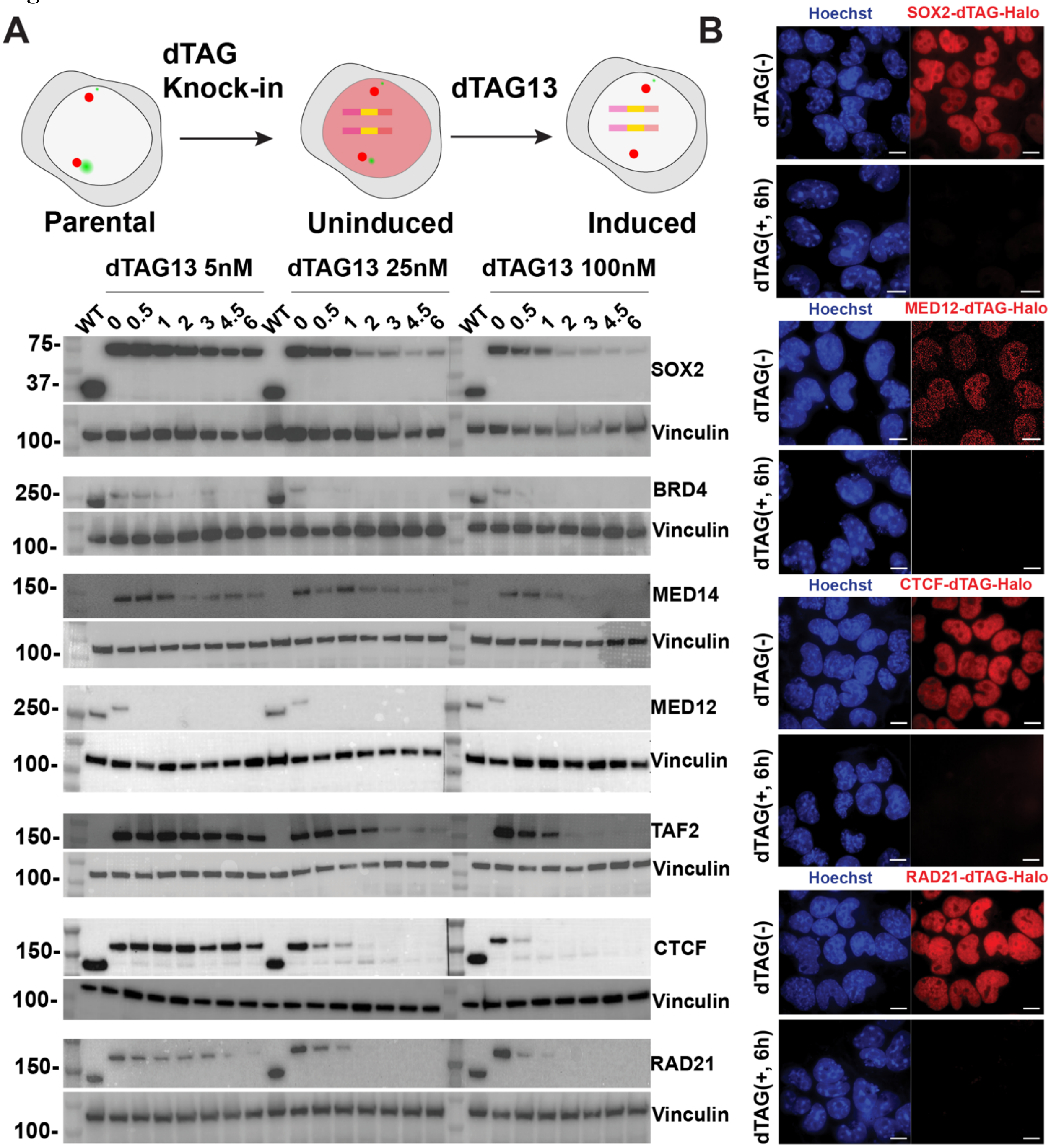


**Fig. S3: A dTAG degron approach for fast degradation of key regulatory factors**: **A)** Western Blot analysis demonstrating the fast degradation (few hours) kinetics of different regulatory factors under different concentrations of dTAG (5-100 nM), **B)** Representative images of uninduced and dTAG treatment conditions demonstrating highly potent protein degradation

### Fig. S4.

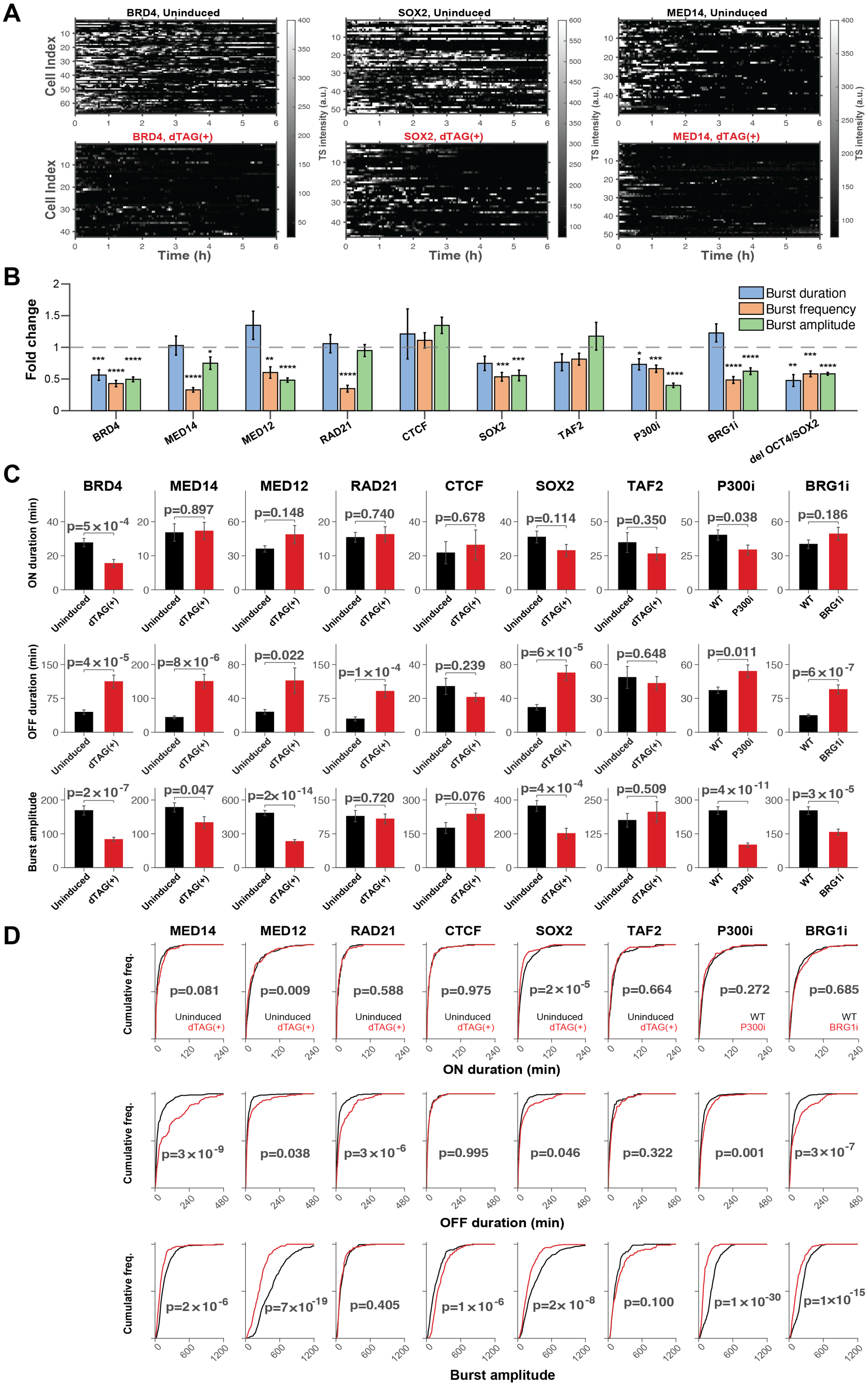

A
BRD4, Uninduced
SOX2, Uninduced
MED14, Uninduced
BRD4, dTAG(+)
SOX2, dTAG(+)
MED14, dTAG(+)
Cell Index
Time (h)
TS intensity (a.u.)
B
Fold change
Burst duration
Burst frequency
Burst amplitude
BRD4
MED14
MED12
RAD21
CTCF
SOX2
TAF2
P300i
BRG1i
del OCT4/SOX2
C
BRD4 MED14 MED12 RAD21 CTCF SOX2 TAF2 P300i BRG1i
ON duration (min)
$p=5\times10^{-4}$
p=0.897
p=0.148
p=0.740
p=0.678
p=0.114
p=0.350
p=0.038
p=0.186
Uninduced dTAG(+)
WT P300i
WT BRG1i
OFF duration (min)
$p=4\times10^{-5}$
$p=8\times10^{-6}$
p=0.022
$p=1\times10^{-4}$
p=0.239
$p=6\times10^{-5}$
p=0.648
p=0.011
$p=6\times10^{-7}$
Uninduced dTAG(+)
WT P300i
WT BRG1i
Burst amplitude
$p=2\times10^{-7}$
p=0.047
$p=2\times10^{-14}$
p=0.720
p=0.076
$p=4\times10^{-4}$
p=0.509
$p=4\times10^{-11}$
$p=3\times10^{-5}$
Uninduced dTAG(+)
WT P300i
WT BRG1i
D
MED14 MED12 RAD21 CTCF SOX2 TAF2 P300i BRG1i
Cumulative freq.
p=0.081
p=0.009
p=0.588
p=0.975
$p=2\times10^{-5}$
p=0.664
p=0.272
p=0.685
Uninduced dTAG(+)
WT P300i
WT BRG1i
0 120 240
ON duration (min)
Cumulative freq.
$p=3\times10^{-9}$
p=0.038
$p=3\times10^{-6}$
p=0.995
p=0.046
p=0.322
p=0.001
$p=3\times10^{-7}$
0 240 480
OFF duration (min)
Cumulative freq.
$p=2\times10^{-6}$
$p=7\times10^{-19}$
p=0.405
$p=1\times10^{-6}$
$p=2\times10^{-8}$
p=0.100
$p=1\times10^{-30}$
$p=1\times10^{-15}$
0 600 1200
Burst amplitude

**Fig. S4: Differential regulation of transcription burst dynamics under regulatory factor degradation**: **A)** Live-cell traces of the TS intensity corresponding to uninduced and dTAG treatment are shown for different regulatory factors. **B)** Normalized burst kinetics after each perturbation, burst duration (ON time), burst frequency (1/OFF time) and burst amplitude, each normalized to its own control (dashed line, fold change = 1). Controls: uninduced cells for the dTAG lines, unedited parental line for P300i and BRG1i, and del OCT4/SOX2. Bars, mean ± SEM of per-cell averages. Two-sided Welch's t-test on per-cell values: $*p < 0.05$, $**p < 0.01$, $***p < 0.001$, $****p < 0.0001$, **C)** Ensemble cell-averaged ON durations, OFF durations**,** and burst amplitudes for uninduced and corresponding degradation of regulatory factors, Student’s t-test (2-sided) with Welch’s correction is used for statistical comparison. **D)** Cumulative frequency for ON time (duration), OFF time (1/frequency) and Burst amplitude distributions for the uninduced and dTAG cell populations, Kolmogorov-Smirnov test (two-sided) test was performed for statistical comparison between pooled populations. Compiled sample size information is provided in Table S7.

### Fig. S5.

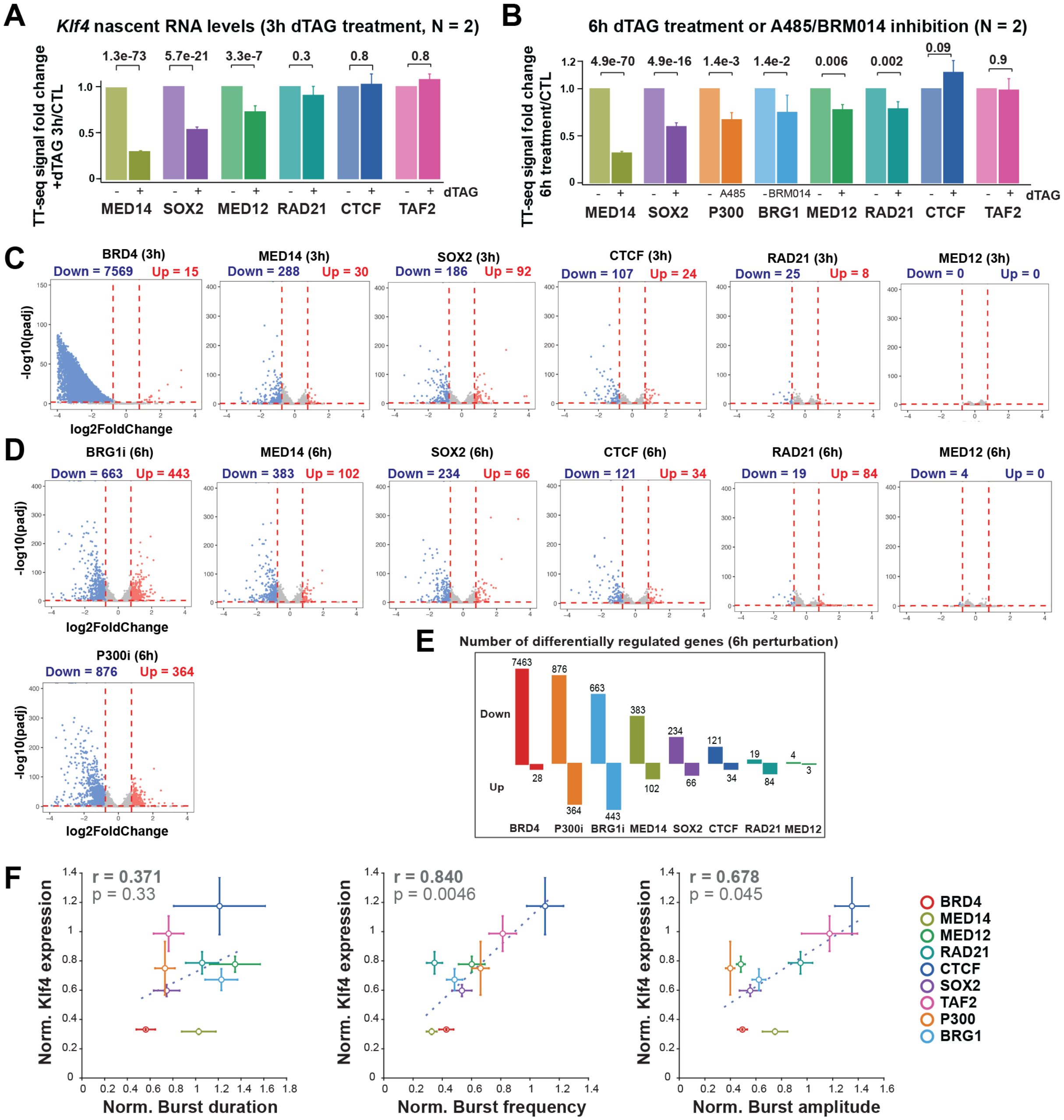


**Fig. S5: TT-seq measures genome-wide nascent RNA transcription following systematical perturbation of regulatory factors: A,B)** Changes in *Klf4* nascent RNA levels after perturbations of distinct classes of factors at 3 and 6 hours, N=2 independent replicates. **C,D,E)** Differentially expressed gene analyses for each perturbation at 3 **(C)** and 6 hours **(D),** shown by volcano and bar plots **(E)**. **C)** Normalized burst duration (ON duration), burst frequency (1/OFF duration) and burst amplitude correlated with *Klf4* nascent transcription fold change. Burst parameters are normalized with respect to the uninduced population values for the same category.

**Fig. S6.**

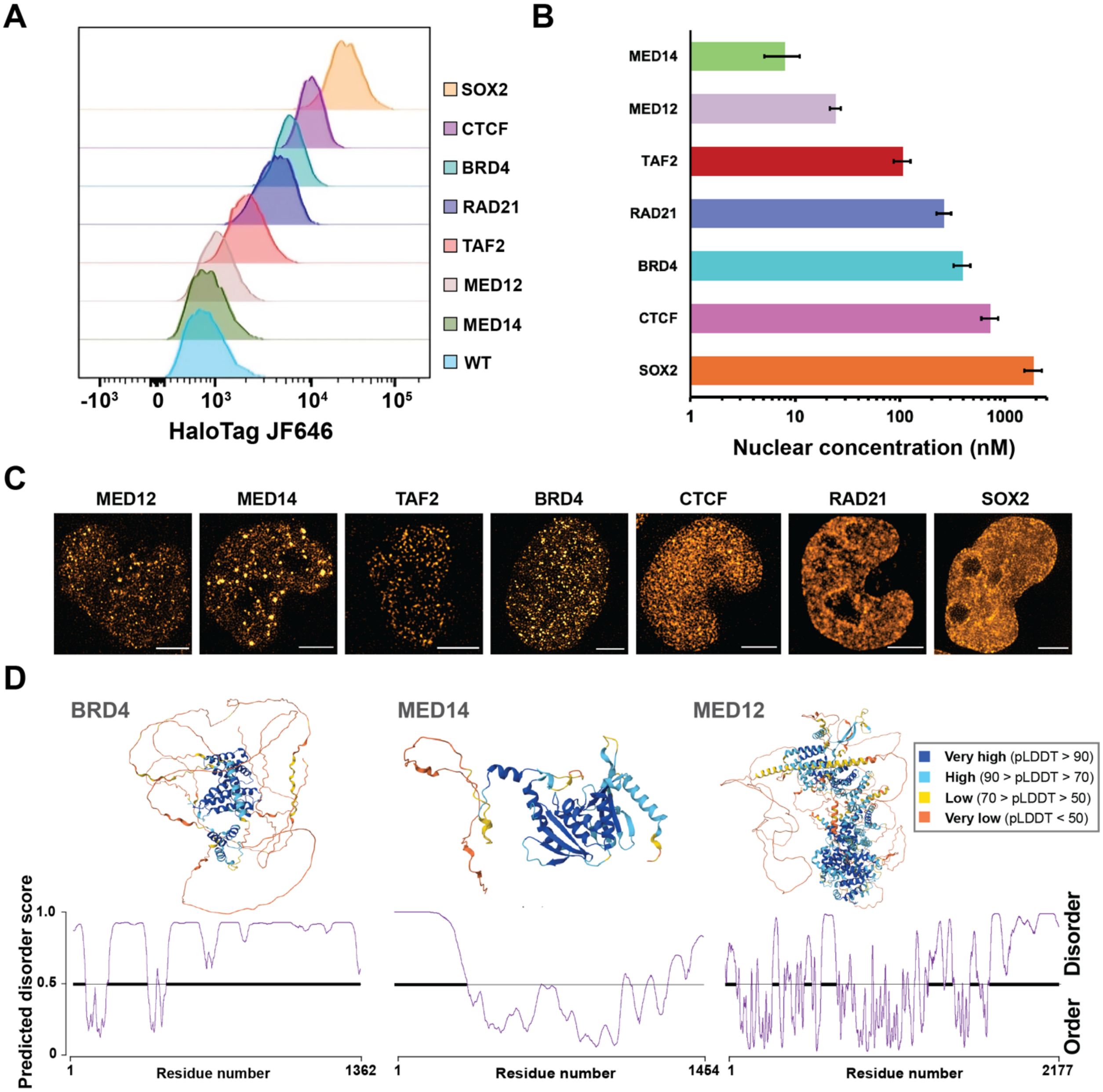


**Fig. S6: Nuclear concentration and spatial organization of key regulatory factors, A)** Intensity profiles of HaloTag ligand JF646 stained cells under flow cytometry , WT refers to the parental cell line, **B)** Conversion of nuclear intensities to RF nuclear concentration (CTCF is used as the normalization category), N=2 independent replicates, **C)** Representative images showing RF nuclear organization in live cells, nuclear concentration increases towards right, with the spatial organization transitioning from puncta-like to more diffuse , **D)** BRD4, MED14 and MED12 protein structure and disorder prediction by AlphaFold, Intrinsically disordered regions (IDRs) are marked through pLDDT (Predicted Local Distance Difference Test) scores.

### Fig. S7.

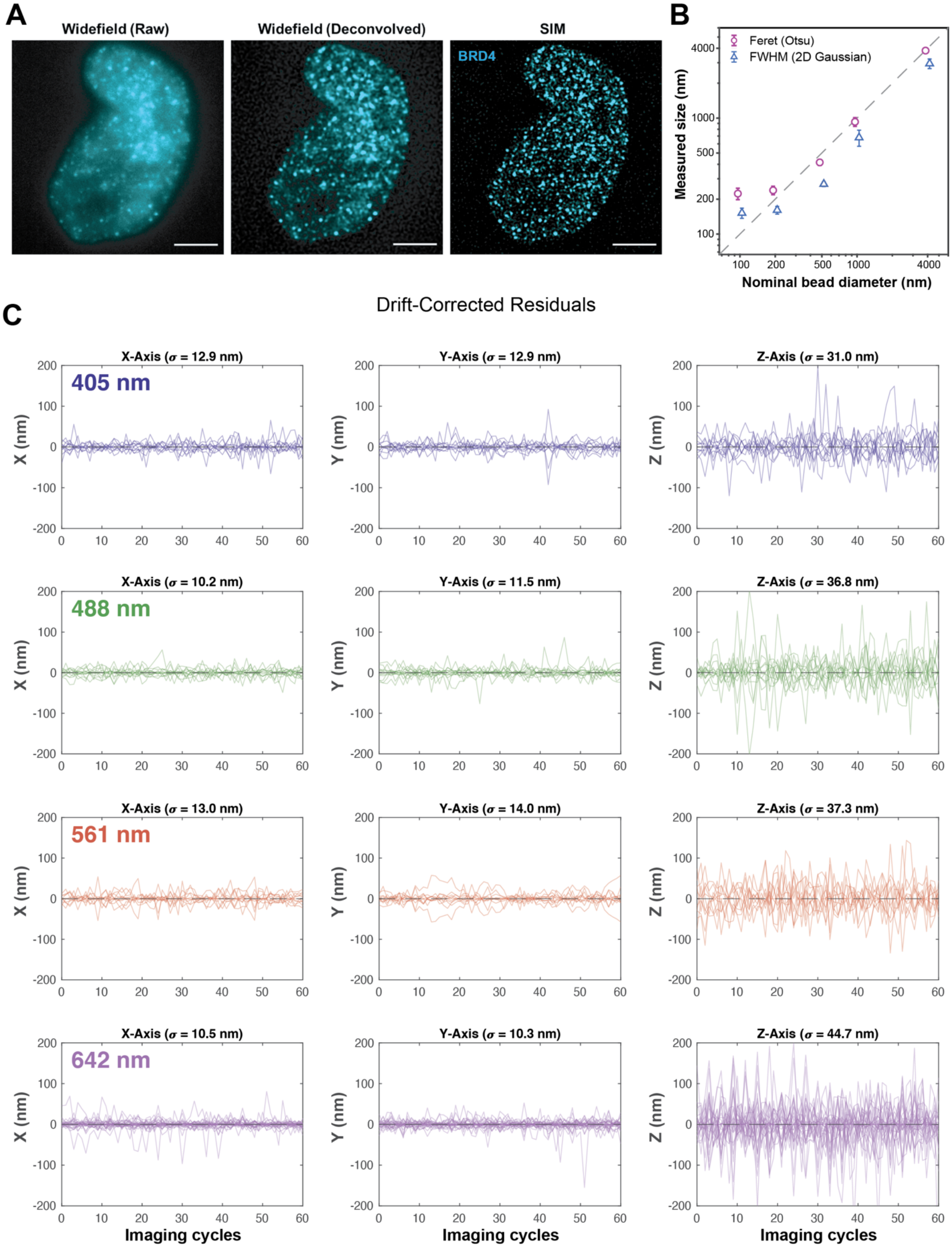



**Fig. S7: Structured Illumination microscopy (SIM) detects and resolves nanoscale hubs , A)** Comparison of BRD4 labelled imaging (maximum intensity projections) under widefield, widefield-deconvolved and SIM reconstruction**. B)** Comparison of measured bead sizes (range 100 nm -4 µm) using SIM and 2 size metrics (Feret diameters and FWHM), **C)** Localization error characterization in x, y and z axes using multispectral beads after drift correction, >10 beads are tracked for each wavelength.

### Fig. S8.

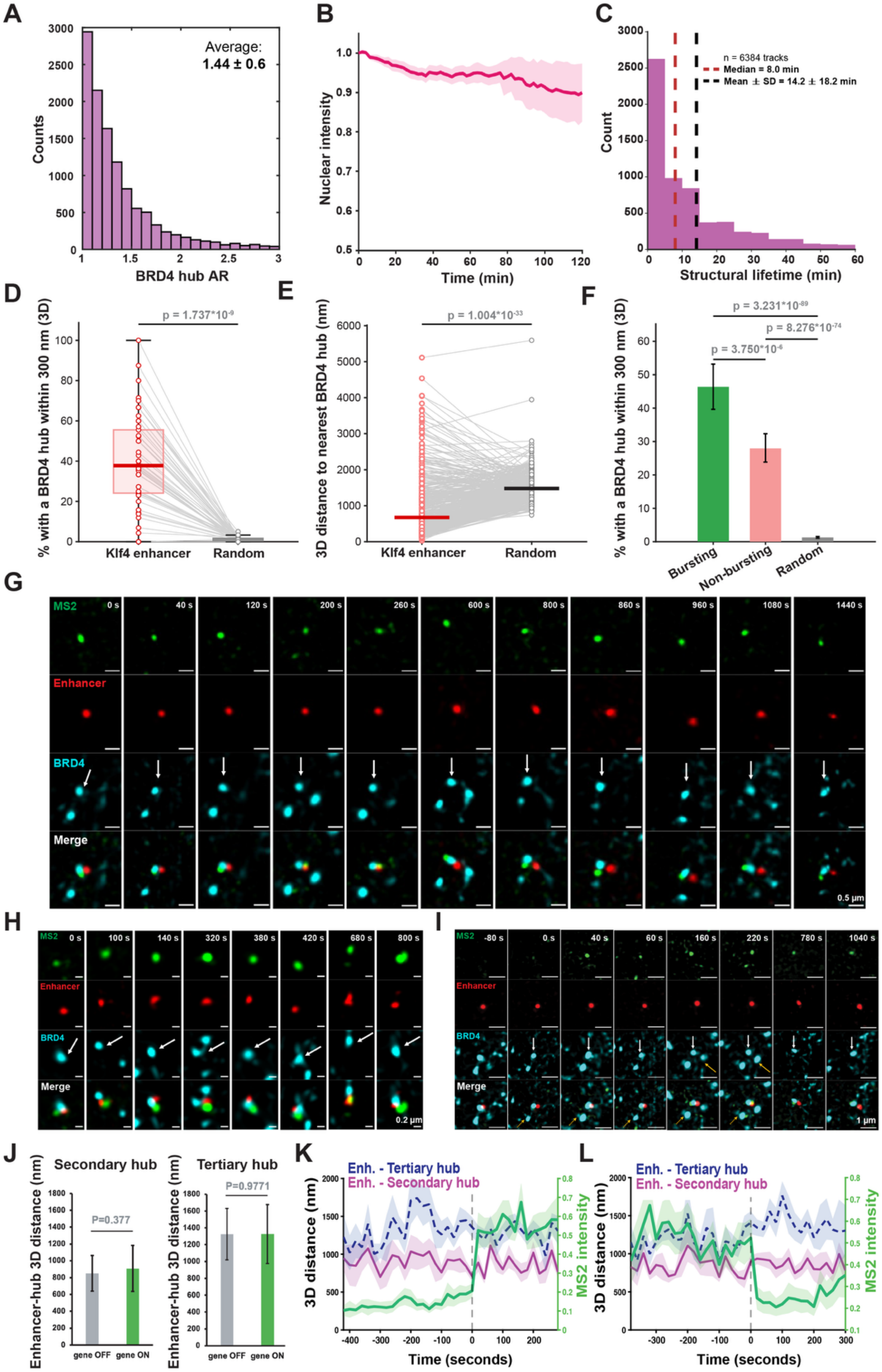


A
Counts
3000
2500
2000
1500
1000
500
0
1
1.5
2
2.5
3
BRD4 hub AR
Average:
1.44 ± 0.6
B
Nuclear intensity
1.0
0.9
0.8
0.7
0.6
0.5
0
20
40
60
80
100
120
Time (min)
C
Count
3000
2500
2000
1500
1000
500
0
0
10
20
30
40
50
60
Structural lifetime (min)
n = 6384 tracks
Median = 8.0 min
Mean ± SD = 14.2 ± 18.2 min
D
% with a BRD4 hub within 300 nm (3D)
100
80
60
40
20
0
p = $1.737*10^{-9}$
Klf4 enhancer
Random
E
3D distance to nearest BRD4 hub (nm)
6000
5000
4000
3000
2000
1000
0
p = $1.004*10^{-33}$
Klf4 enhancer
Random
F
% with a BRD4 hub within 300 nm (3D)
60
50
40
30
20
10
0
p = $3.231*10^{-89}$
p = $8.276*10^{-74}$
p = $3.750*10^{-6}$
Bursting
Non-bursting
Random
G
MS2
Enhancer
BRD4
Merge
0 s
40 s
120 s
200 s
260 s
600 s
800 s
860 s
960 s
1080 s
1440 s
0.5 µm
H
MS2
Enhancer
BRD4
Merge
0 s
100 s
140 s
320 s
380 s
420 s
680 s
800 s
0.2 µm
I
MS2
Enhancer
BRD4
Merge
-80 s
0 s
40 s
60 s
160 s
220 s
780 s
1040 s
1 µm
J
Secondary hub
Enhancer-hub 3D distance (nm)
1800
1600
1400
1200
1000
800
600
400
200
0
P=0.377
gene OFF
gene ON
Tertiary hub
Enhancer-hub 3D distance (nm)
1800
1600
1400
1200
1000
800
600
400
200
0
P=0.9771
gene OFF
gene ON
K
Enh. - Tertiary hub
Enh. - Secondary hub
3D distance (nm)
2000
1500
1000
500
0
MS2 intensity
0.8
0.7
0.6
0.5
0.4
0.3
0.2
0.1
0
-400
-300
-200
-100
0
100
200
Time (seconds)
L
Enh. - Tertiary hub
Enh. - Secondary hub
3D distance (nm)
2000
1500
1000
500
0
MS2 intensity
0.8
0.7
0.6
0.5
0.4
0.3
0.2
0.1
-300
-200
-100
0
100
200
300
Time (seconds)

**Fig. S8: Proximal and distal BRD4 hubs exhibit altered spatiotemporal dynamics, A)** Histogram showing distribution of the aspect ratios (AR) of individual hubs, n=11765 hubs from 170 cells. **B)** Normalized BRD4 nuclear intensity tracked over time, normalization was done with respect to the intensity at start. **C)** Histogram distribution of structural lifetimes of single hubs, red and black vertical lines indicate median and mean, respectively, n=6384 single hub tracks over 14 cells. **D)** BRD4 hubs are enriched at the *Klf4* enhancer relative to random nuclear positions. Each enhancer locus was compared with 20 random positions distributed uniformly within the nuclear volume of the same cell. Percentage of enhancer loci and random positions with a BRD4 hub within 300 nm, per FOV. Lines connect paired values, box plots show median and interquartile range. n = 50 FOVs from N=4 independent experiments; p-value uses a two-sided Wilcoxon signed-rank test. **(E)** Comparison of mean 3D distance from the enhancer, or from that cell’s random positions, to the nearest BRD4 hub, per cell. n = 406 cells from 50 FOVs generated from N=4 independent experiments. P-value uses a two-sided Wilcoxon signed-rank test. **F)** Percentage of enhancer loci in bursting and non-bursting cells, and of random positions, with a BRD4 hub within 300 nm. n = 220 bursting loci, 451 non-bursting loci, 8,120 random positions. Error bars show 95% CI; two-sided Fisher's exact test used for p-values. **G-I**) Three representative image sequences show persistence of enhancer-proximal BRD4 hub (shown by white arrows) for long burst (over 10 minutes or 600 s). I) While the primary (most proximal) hub remains associated with the enhancer/gene locus to drive bursting, secondary and tertiary hubs (yellow solid and dashed arrows respectively) can demonstrate birth and dissolution events mid-bursting during burst initiation and active bursting. **J)** Comparison of average enhancer-hub 3D distance between inactive (OFF, n=461 measurements over 27 cells) and bursting (ON, n=442 measurements over 27 cells) states, for secondary and tertiary hubs respectively, data is shown as Mean +/- SD , Student’s t-test (2-sided) is performed for statistical comparison. **K, L)** Distal (secondary and tertiary) hubs do not demonstrate any detectable spatial trend during both burst initiation, n=13 cells (**K**) and burst termination, n=14 cells (**L**).

### Fig. S9.

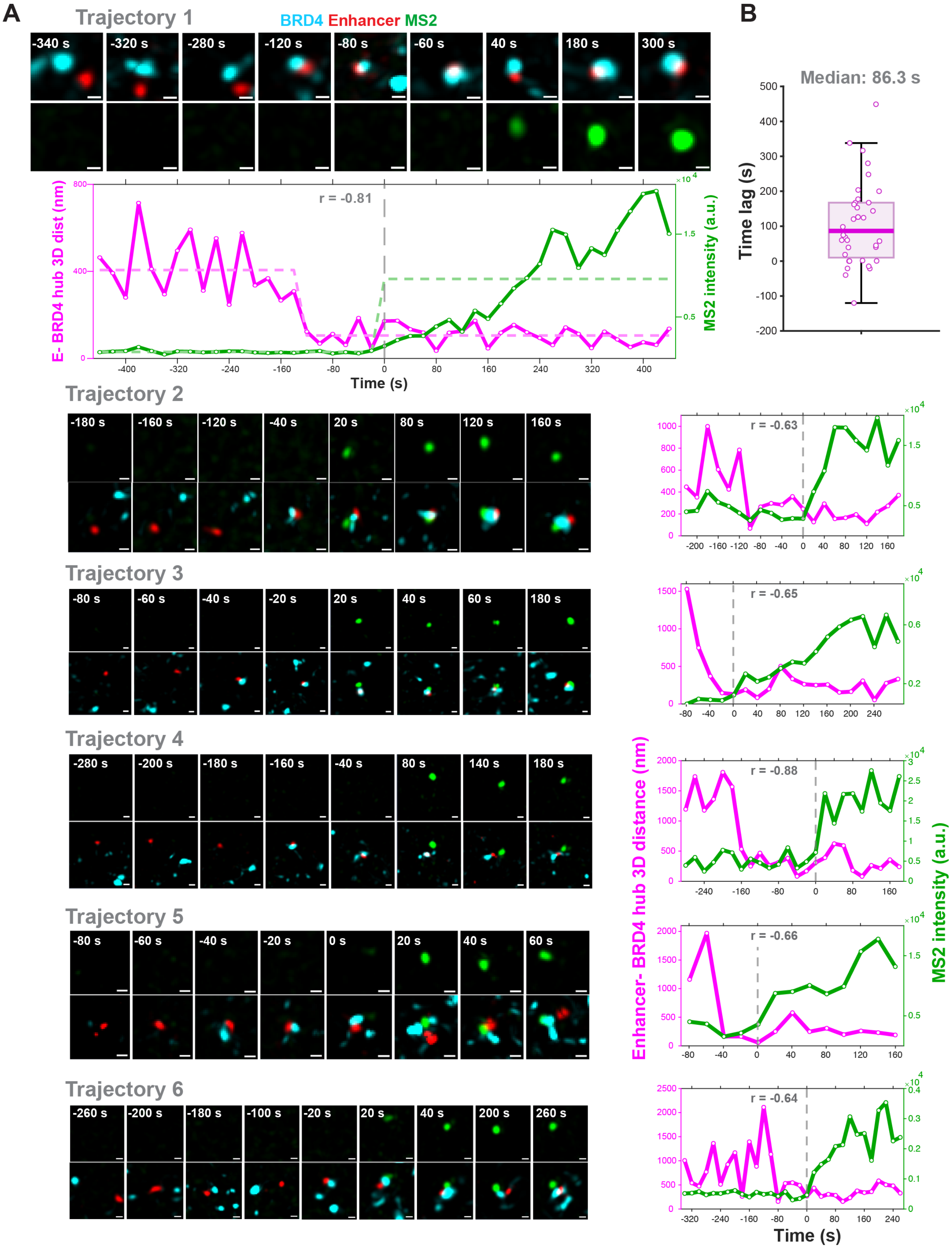


A
Trajectory 1
BRD4 Enhancer MS2
-340 s
-320 s
-280 s
-120 s
-80 s
-60 s
40 s
180 s
300 s
E- BRD4 hub 3D dist (nm)
800
400
0
r = -0.81
×10^4
1.5
0.5
MS2 intensity (a.u.)
-400 -320 -240 -160 -80 0 80 160 240 320 400
Time (s)
B
Median: 86.3 s
Time lag (s)
500
400
300
200
100
0
-100
-200
Trajectory 2
-180 s
-160 s
-120 s
-40 s
20 s
80 s
120 s
160 s
r = -0.63
1000
800
600
400
200
0
×10^4
1.5
0.5
-200 -160 -120 -80 -40 0 40 80 120 160
Trajectory 3
-80 s
-60 s
-40 s
-20 s
20 s
40 s
60 s
180 s
r = -0.65
1500
1000
500
0
×10^4
0.6
0.2
-80 -40 0 40 80 120 160 200 240
Enhancer- BRD4 hub 3D distance (nm)
MS2 intensity (a.u.)
Trajectory 4
-280 s
-200 s
-180 s
-160 s
-40 s
80 s
140 s
180 s
r = -0.88
2000
1500
1000
500
0
×10^4
3
2.5
2
1.5
1
0.5
0
-240 -160 -80 0 80 160
Trajectory 5
-80 s
-60 s
-40 s
-20 s
0 s
20 s
40 s
60 s
r = -0.66
2000
1500
1000
500
0
×10^4
1.5
0.5
-80 -40 0 40 80 120 160
Trajectory 6
-260 s
-200 s
-180 s
-100 s
-20 s
20 s
40 s
200 s
260 s
r = -0.64
2500
2000
1500
1000
500
0
×10^4
0.4
0.3
0.2
0.1
0
-320 -240 -160 -80 0 80 160 240
Time (s)

**Fig. S9: Enhancer-BRD4 hub proximity precedes transcriptional burst onset in single cells. (A)** Six representative trajectories imaged at 20-s intervals: BRD4 (cyan), enhancer (red), MS2 (green). For each trajectory, image rows show the merged BRD4/enhancer channels and the MS2 channel at the times shown, relative to burst onset. Plots show the enhancer–BRD4 hub 3D distance (magenta, left axis) and MS2 intensity (green, right axis), with burst onset marked by the dashed line. r, Trajectory 1: dashed lines, two-state step fits. Scale bars, 200 nm. Pearson correlation between the two traces after shifting them by that trajectory's lag **(B)** Time lag between enhancer–hub approach and MS2 rise in each trajectory, taken as the lag at the peak of the cross-correlation between the two time series. Positive values indicate the hub approach precedes the MS2 rise. Boxplot shows median and interquartile range.

### Fig. S10.

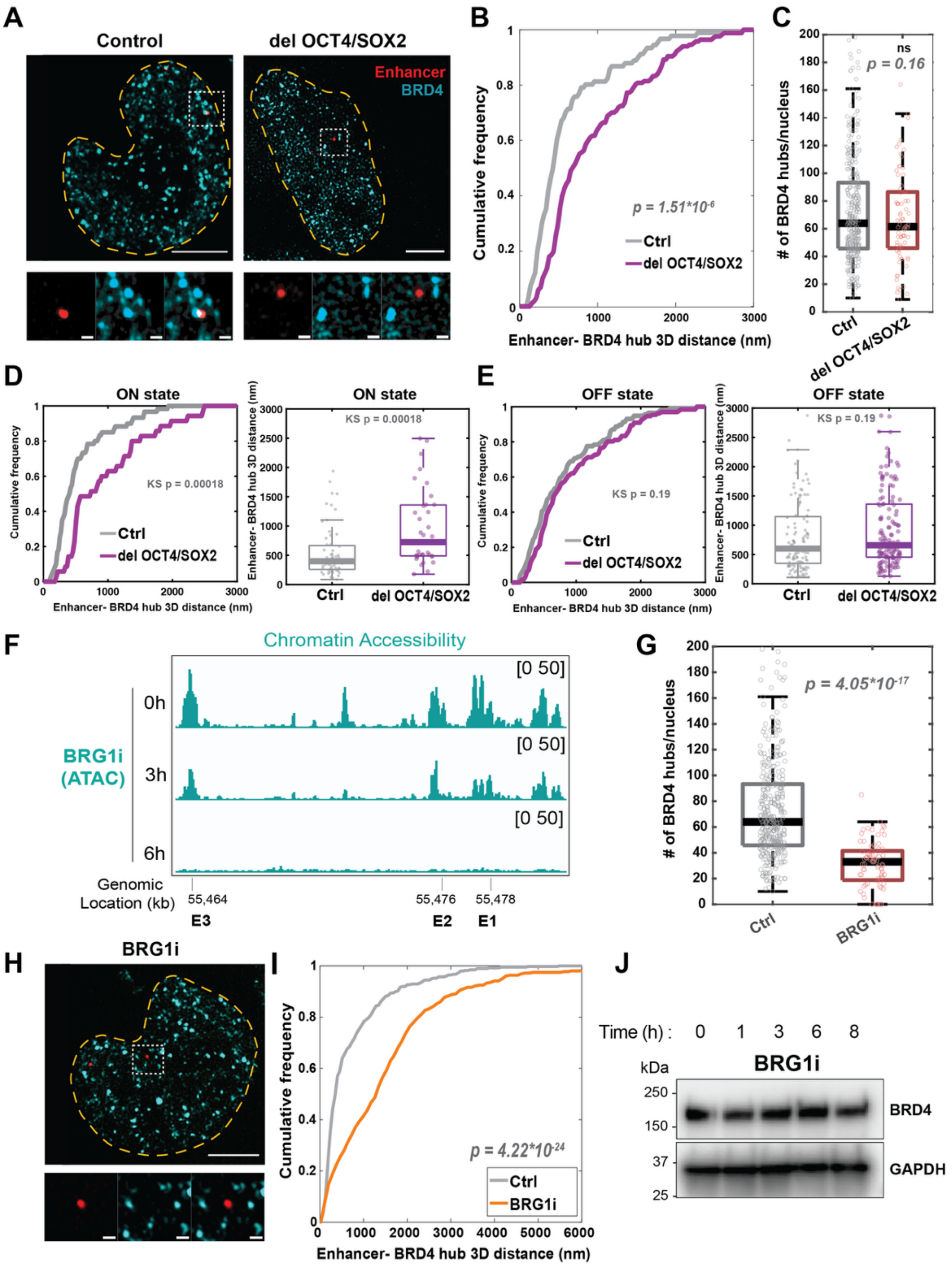



**Fig. S10: Spatial association between BRD4 hubs and enhancer is dependent on chromatin accessibility**, **A)** Representative images comparing the BRD4 hub landscape between the WT and the del OCT4/SOX2 cells, insets demonstrate reduced presence of BRD4 hubs in the vicinity of the enhancer **, B)** Cumulative frequency of enhancer- BRD4 hub 3D distance demonstrate significant increase for the del OCT4/SOX2 cells, n = 87 and 172 for WT and del OCT4/SOX2 respectively, **C)** Global BRD4 hub count between WT (n=357 cells) and the del OCT4/SOX2 cells (n=76 cells) shows no change**, D)** Genome browser view showing changes in chromatin accessibility at the *Klf4* enhancers following BRG1 inhibition, measured by ATAC-seq, **E)** Global BRD4 hub count demonstrates significant reduction post BRG1 inhibition (n=77 cells), **F)** Representative image comparing the BRD4 hub distribution after 3h of BRG1 inhibition, inset shows no BRD4 hubs proximal to the enhancer, **G)** Cumulative frequency of enhancer- BRD4 hub 3D distance show significant increase with BRG1 inhibition (n=397 cells for control, n=358 cells for BRG1 inhibition), **H)** Western Blot analysis shows no change in BRD4 protein level with BRG1 inhibition, Scale bars represent 5 µm and 500 nm for all whole cell and inset images respectively.

### Fig. S11.

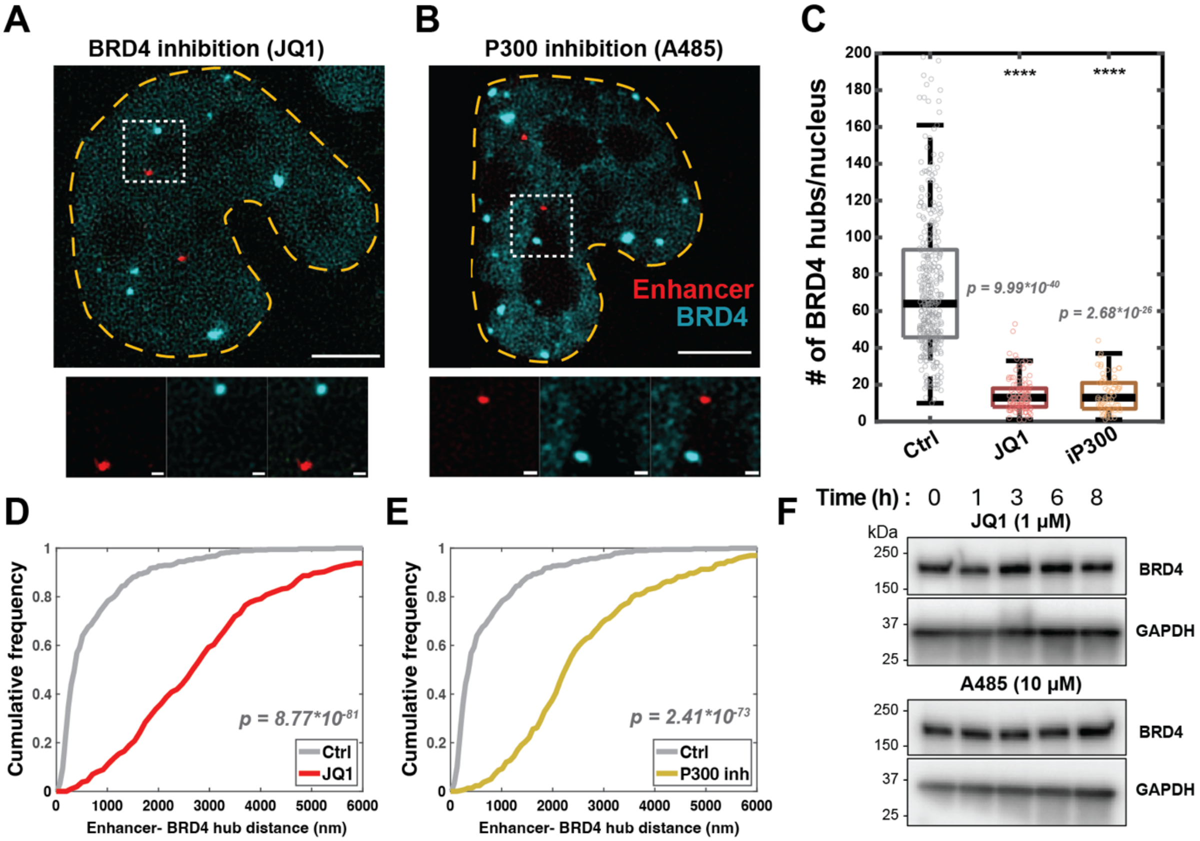


**Fig. S11: Histone acetylation regulates global BRD4 hub landscape, A, B)** Representative image showing disruption of the global BRD4 hub landscape through 1) inhibition of BRD4 binding to acetylated histones (JQ1, A) and 2) reduction in acetylated histones (p300/CBP inhibition through A485 treatment, **B**) , insets show drastically large distances between the enhancer and the nearest BRD4 hub. **C)** Drastic reduction of nuclear hub count following BRD4 (n=108 cells) and P300 inhibition (n=67 cells), Student’s t-test (2-sided) performed with respect to control population. **D,E)** Cumulative frequency distribution show highly significant increase in enhancer- BRD4 hub 3D distance for both JQ1 and A485 treatment (n= 370 cells for JQ1 and 299 cells for A485 treatment). Kolmogorov-Smirnov test (two-sided) was performed for statistical comparison. **F)** Western Blot analysis at different timepoints (0,1,3,6 and 8h) following treatment with JQ1 and A485 shows no change in BRD4 protein level. Scale bars represent 5 µm and 500 nm for all whole cell and inset images respectively.

### Fig. S12.

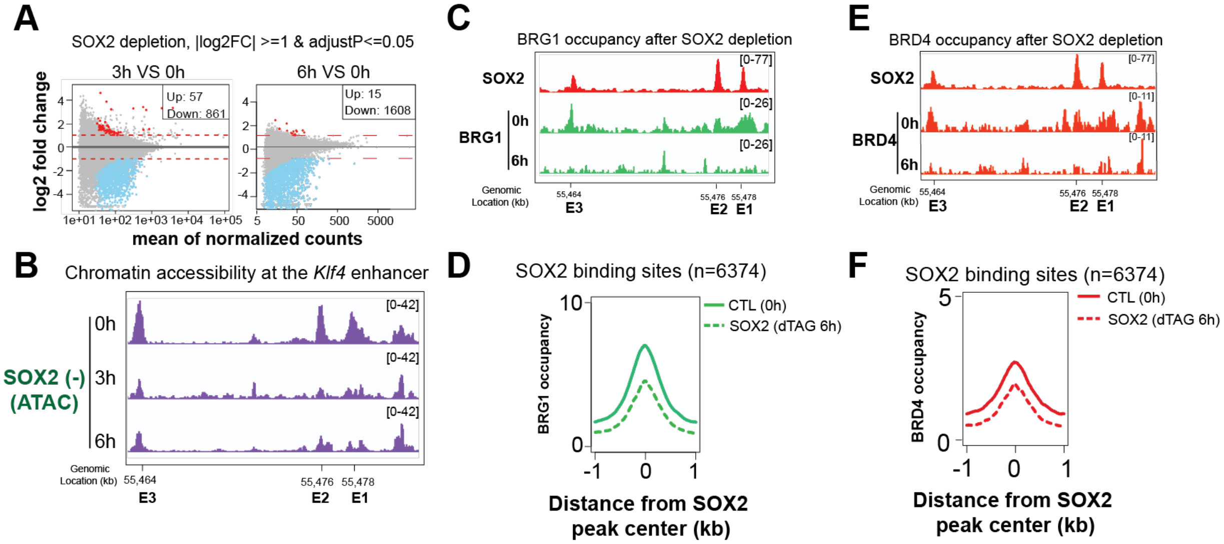


**Fig. S11: Changes in chromatin accessibility and BRD4 occupancy after perturbations of SOX2, A)** MA plot showing increased or decreased open chromatin regions after SOX2 depletion (3 and 6 hours). **B)** Genome browser view of accessibility changes at the *Klf4* enhancer after SOX2 depletion. **C,D)** Genome browser view and aggregated metagene plot showing loss of BRG1 binding after SOX2 depletion, at the *Klf4* enhancer (**C**) and pluripotency enhancers marked by SOX2 across genome (**D**). **E,F)** Similar as in C), but for BRD4 occupancy after SOX2 depletion at the *Klf4* enhancer (**E**) and across the genome (**F**) .

### Fig. S13.

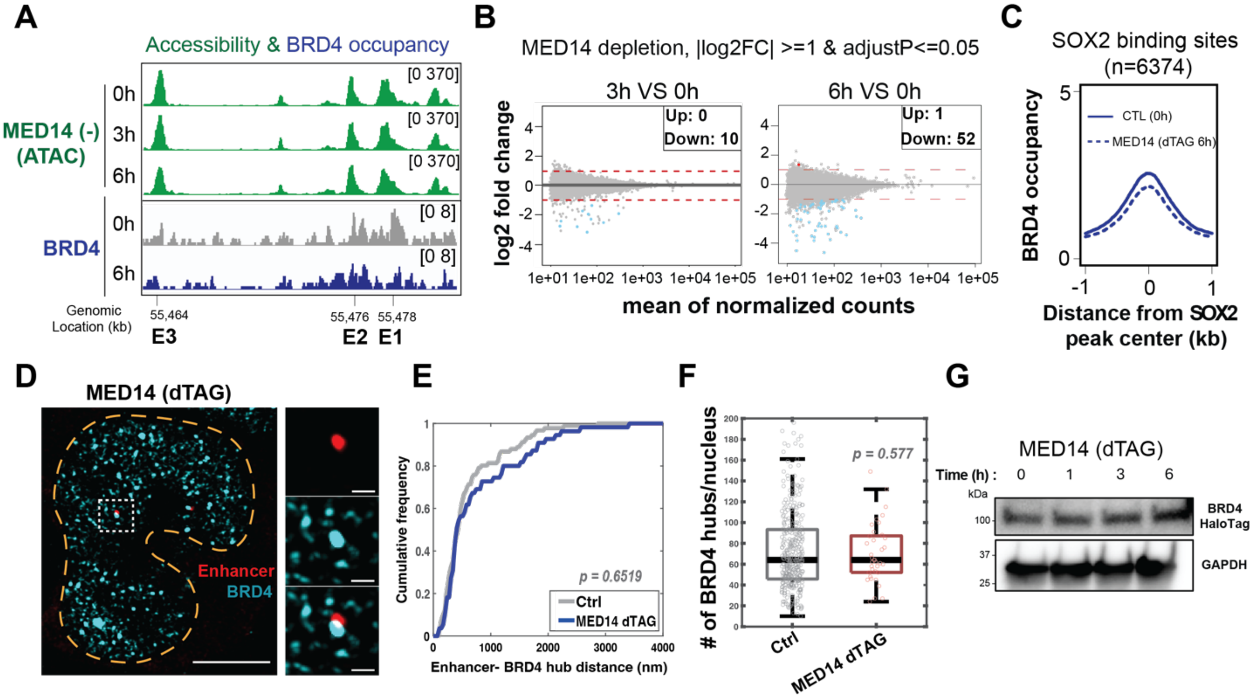


**Fig. S12: Disruption of Mediator complex has no effect on BRD4 occupancy and hub formation**, **A)** Impact of MED14 depletion on chromatin accessibility (ATAC-seq) and BRD4 occupancy (CUT & RUN) at the *Klf4* enhancer. **B)** MA plot showing increased or decreased open chromatin regions after MED14 depletion (3 and 6 hours). **C)** Aggregated metagene plot showing binding of BRD4 at pluripotency enhancers marked by SOX2 across genome before and after MED14 depletion. **D)** Representative image and inset shows BRD4 hubs are maintained globally and locally near the enhancer following MED14 depletion (n=55 cells). **E)** Cumulative frequency distribution show no change in enhancer- BRD4 hub 3D distance after MED14 depletion, Kolmogorov-Smirnov test (two-sided) was performed for statistical comparison. **F)** Global BRD4 hub count remains unchanged after MED14 depletion (n=37 cells). **G)** BRD4 HaloTag level is unchanged after MED14 depletion (0- 6 h). Scale bars represent 5 µm and 500 nm for all whole cell and inset images respectively.

### Fig. S14.

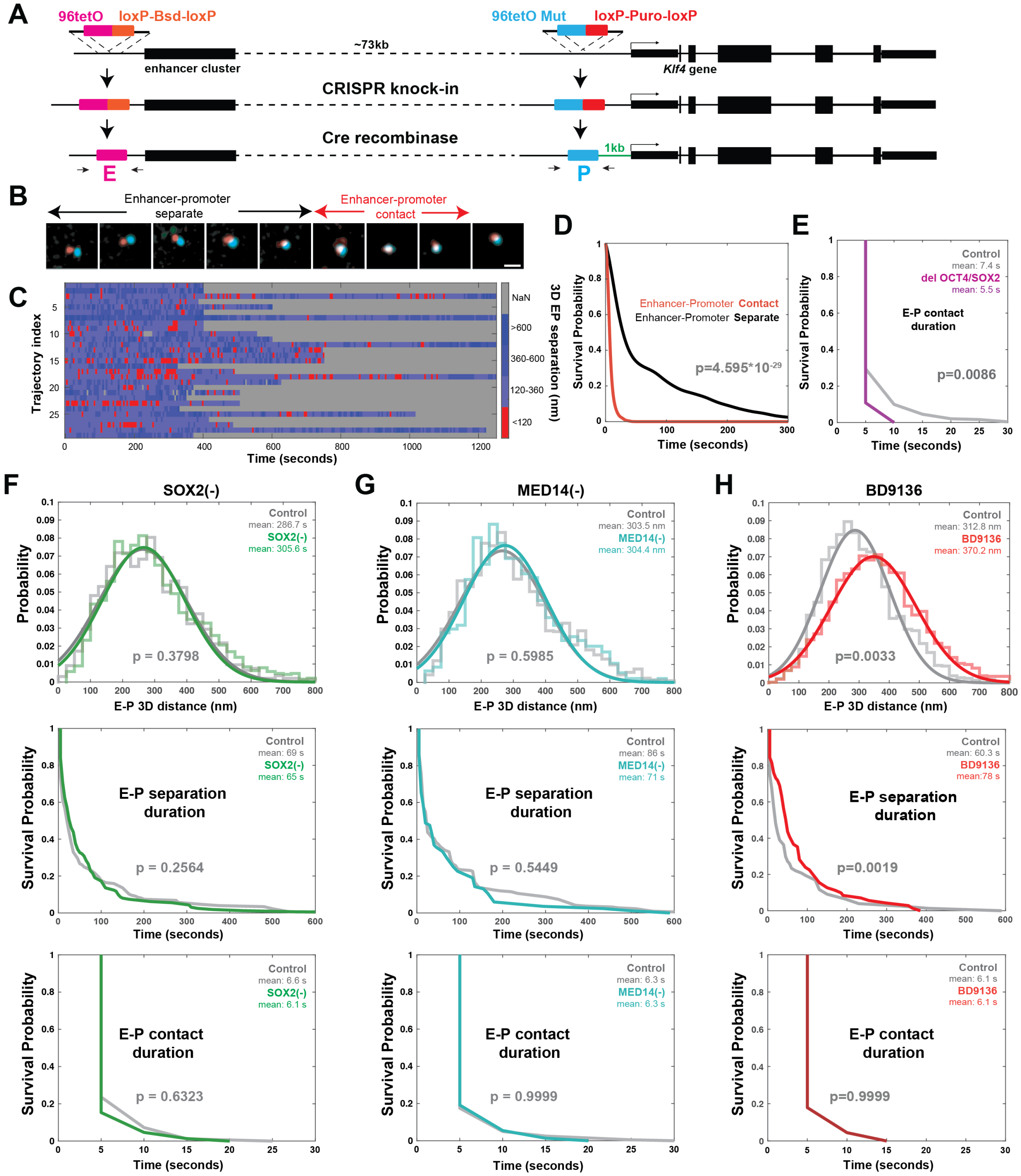


**Fig. S14: Live cell visualization of Klf4 enhancer and promoter reveals highly transient dynamics A)** Schematic of the dual labelling of the Klf4 enhancer and Klf4 promoter using tetO and tetO mutant arrays (96 copies each) , the overall genomic distance between the two labels is 73 kb. **B)** Representative timelapse images showing time-dependent spatial proximity (separate to contact), scale bars represent 500 nm. **C)** Time-resolved 3D distance trajectories (n=29 cells) are segmented using a physical proximity threshold (120 nm) and color-coded according to distance levels, red - <120 nm, light blue: 120-360 nm, dark blue: 360-600 nm and > 600 nm. Gray regions indicate trajectory have ended. **D)** Comparison of E-P contact duration and E-P separation duration (n=190 E-P contact events over 29 cells). **E)** Comparison of E-P contact duration between WT and del OCT4/SOX2 categories. **F,G,H)** Comparison of E-P 3D distance, E-P separation duration and E-P contact duration for SOX2 depletion (F, control: n=1978 E-P distance measurements over 11 cells, SOX2(-), n=1906 measurements over 12 cells), MED14 depletion (G, control, n= 2152 E-P distance measurements over 19 cells, MED14(-): n=941 measurements over 11 cells) and BD9136 treatment (control: n = 2795 E-P measurements over 32 cells, treatment: n=3052 measurements over 46 cells). Kolmogorov-Smirnov test (two-sided) was performed for statistical comparison.

### Fig. S15.

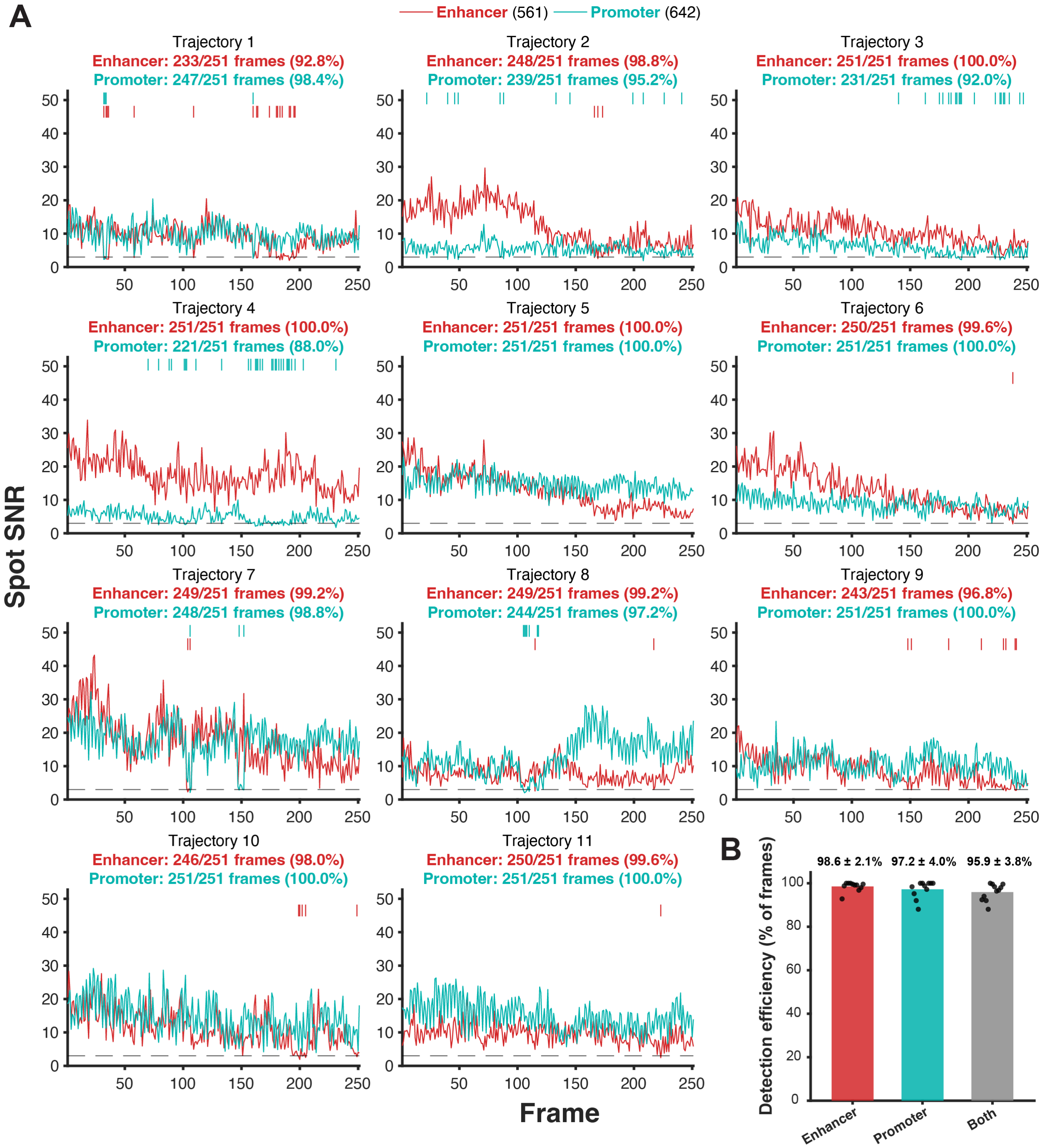


**Fig. S15: Characterization of detection efficiency of the chromatin labels: A)** Spot signal-to-noise ratio (SNR) of the enhancer (561 nm, red) and promoter (642 nm, cyan) labels in 11 trajectories of 251 frames each, imaged at 5-s intervals (> 20 minutes imaging duration). A spot was counted as detected when SNR $\geq 3$ (dashed line). Tick marks above each trace show the frames where that label was not detected. **B)** Percentage of frames in which the enhancer, the promoter, or both labels were detected. Bars, mean ± SD; dots, individual trajectories (n = 11).

### Fig. S16.

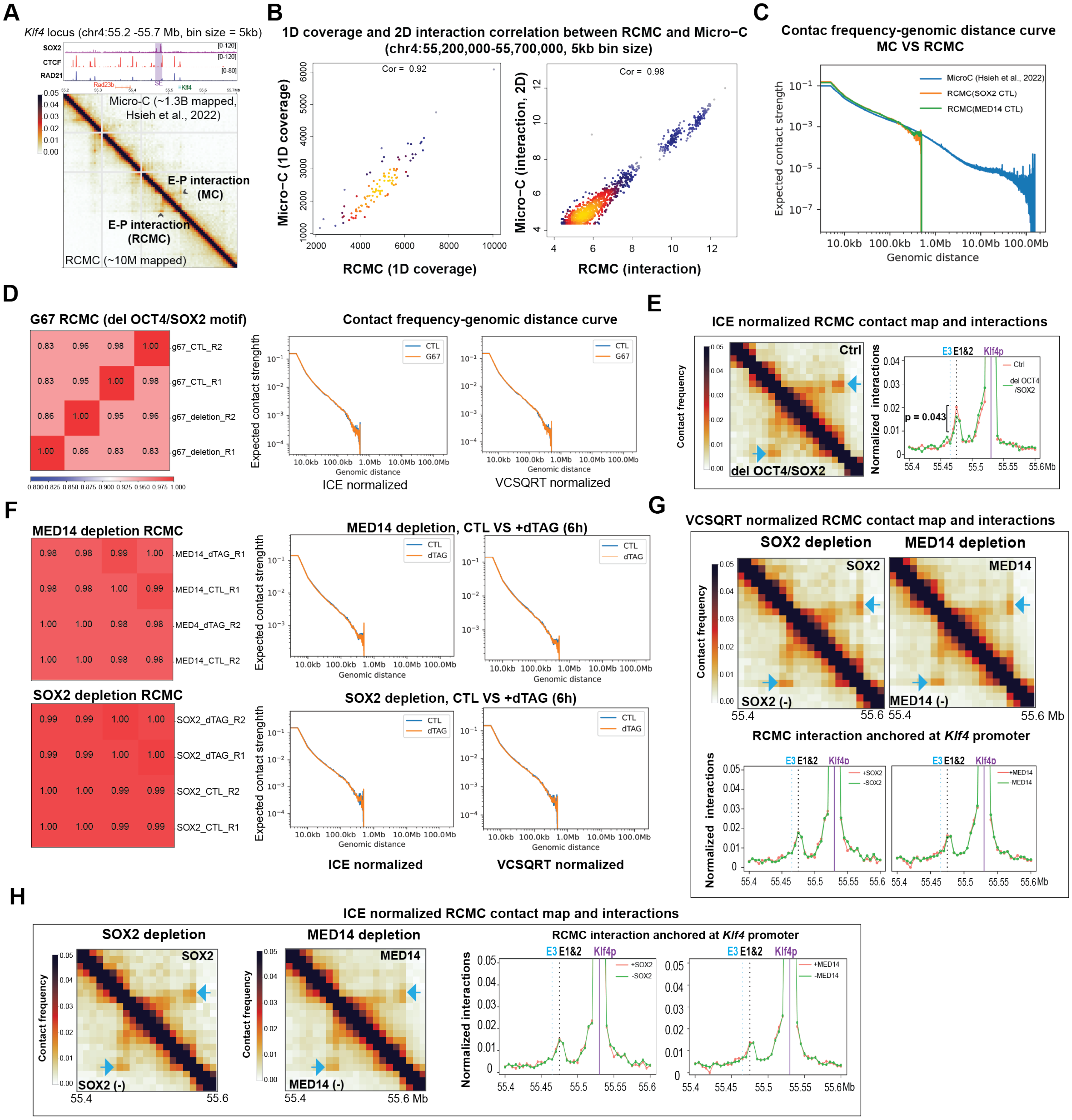


**Fig. S16: RCMC analyses following OCT4/SOX2 motif deletion and SOX2 or MED14 degradation, A)** Comparison of RCMC contact map generated in this study (bottom half) with the deepest available Micro-C dataset (top half), **B)** Correlation analyses between RCMC and Micro-C, including 1D coverage and 2D contact correlations, **C)** Contact probability as a function of genomic distance for RCMC and public Micro-C datasets, **D)** Replicates correlations and contact probability decay curves for WT control and OCT4/SOX2 motif deletion RCMC datasets, **E)** ICE-normalized RCMC contact map for the WT and OCT4/SOX2 motif deletion samples, together with normalized RCMC interactions anchored at the *Klf4* promoter, **F, G, H**) Similar RCMC analyses as in **D**) and **E),** respectively after MED14 and SOX2 degradation.

### Fig. S17.

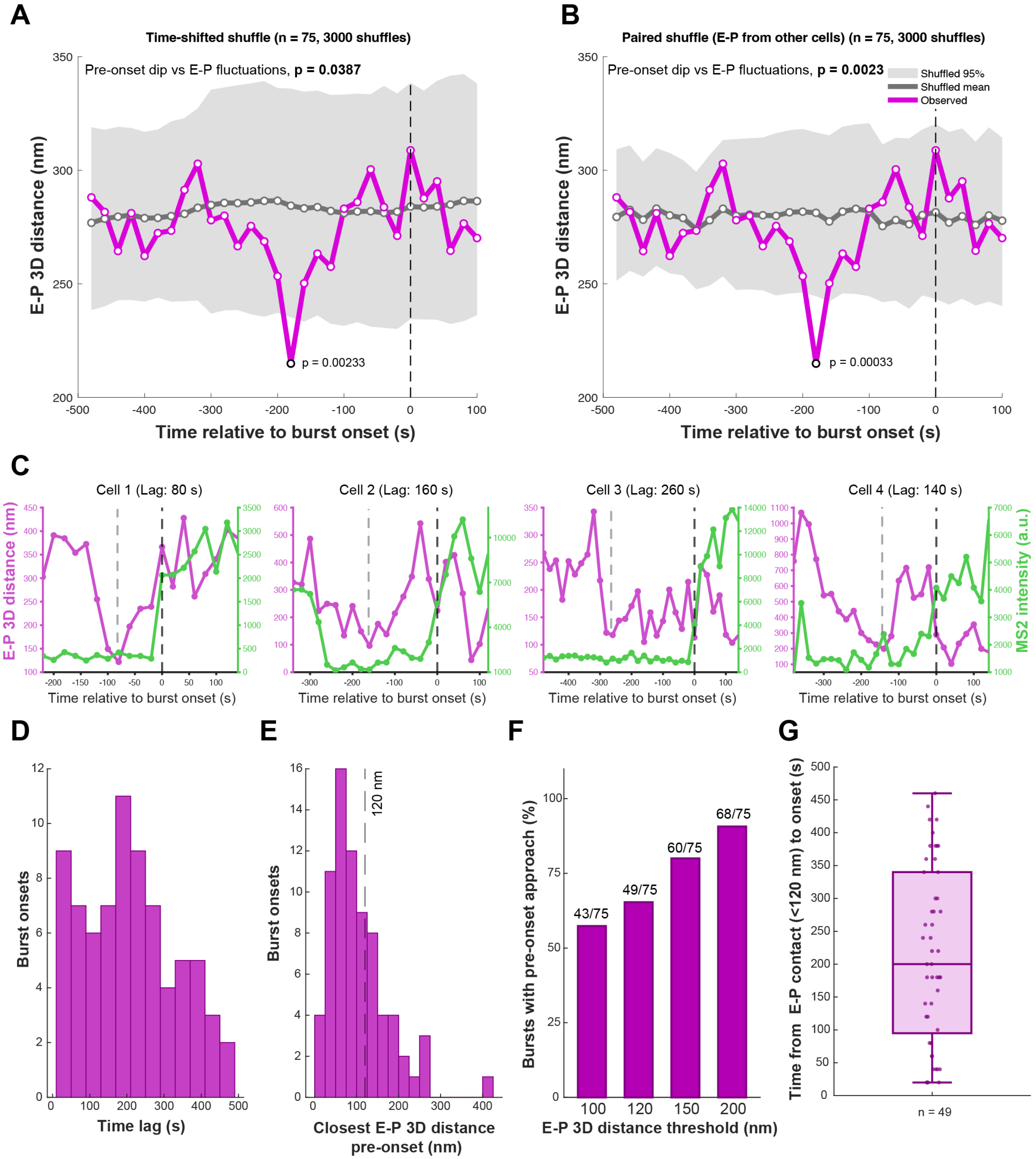

A
Time-shifted shuffle (n = 75, 3000 shuffles)
Pre-onset dip vs E-P fluctuations, p = 0.0387
p = 0.00233
E-P 3D distance (nm)
350
300
250
200
-500 -400 -300 -200 -100 0 100
Time relative to burst onset (s)
B
Paired shuffle (E-P from other cells) (n = 75, 3000 shuffles)
Pre-onset dip vs E-P fluctuations, p = 0.0023
Shuffled 95%
Shuffled mean
Observed
p = 0.00033
E-P 3D distance (nm)
350
300
250
200
-500 -400 -300 -200 -100 0 100
Time relative to burst onset (s)
C
E-P 3D distance (nm)
MS2 intensity (a.u.)
Cell 1 (Lag: 80 s)
450 400 350 300 250 200 150 100
3500 3000 2500 2000 1500 1000 500 0
-200 -150 -100 -50 0 50 100
Time relative to burst onset (s)
Cell 2 (Lag: 160 s)
600 500 400 300 200 100 0
10000 7000 4000 1000
-300 -200 -100 0 100
Time relative to burst onset (s)
Cell 3 (Lag: 260 s)
350 300 250 200 150 100 50
14000 12000 10000 8000 6000 4000 2000 0
-400 -300 -200 -100 0 100
Time relative to burst onset (s)
Cell 4 (Lag: 140 s)
1100 1000 900 800 700 600 500 400 300 200 100
7000 6000 5000 4000 3000 2000 1000
-300 -200 -100 0 100
Time relative to burst onset (s)
D
Burst onsets
12 10 8 6 4 2 0
0 100 200 300 400 500
Time lag (s)
E
Burst onsets
16 14 12 10 8 6 4 2 0
120 nm
0 100 200 300 400
Closest E-P 3D distance pre-onset (nm)
F
Bursts with pre-onset approach (%)
100 75 50 25 0
43/75
49/75
60/75
68/75
100 120 150 200
E-P 3D distance threshold (nm)
G
Time from E-P contact (<120 nm) to onset (s)
500 450 400 350 300 250 200 150 100 50 0
n = 49

**Fig. S17: Transient enhancer-promoter proximity precedes transcriptional burst onset**. **A, B)** Data is generated from three-color imaging of enhancer, promoter and MS2 at 20-s intervals. All traces are aligned to burst onset ($t = 0$, dashed line), defined as the first frame with detectable MS2 signal. $n = 75$ burst onsets. Mean burst-aligned E-P 3D distance (magenta) compared with two shuffled null distributions (3,000 shuffles each). **A)** Time-shifted null: each trajectory's onset time is circularly shifted to a random position within the same trajectory. **B)** Paired null: each burst onset is paired with an E-P trajectory from a different cell. Grey band represents the pointwise 95% envelope of the shuffles; dark grey line is the shuffled mean. The upper p values in each plot test whether a pre-onset dip this deep arises anywhere in the −300 to −20 s window in the shuffled data; the dip is the baseline mean (−480 to −320 s) minus the trace minimum. The lower p value (shown near the dip) tests the −180 s time point alone against the shuffled values at that same time point. **C)** Four representative single-cell traces: E-P 3D distance (magenta, left axis) and MS2 intensity (green, right axis). The grey dashed line marks the closest pre-onset E-P encounter; "Lag" is the time from that encounter to burst onset. **D)** Histogram showing times from the closest pre-onset E–P encounter to burst onset. **E)** Distribution of the closest pre-onset E-P 3D distance for each burst ($n = 75$). Dashed line, 120 nm contact threshold. **F)** Fraction of bursts preceded by an E–P approach closer than each distance threshold (100, 120. 150 and 200 nm). **G)** Median lag for bursts whose closest pre-onset encounter was within 120 nm ($n = 49$).

### Fig. S18.

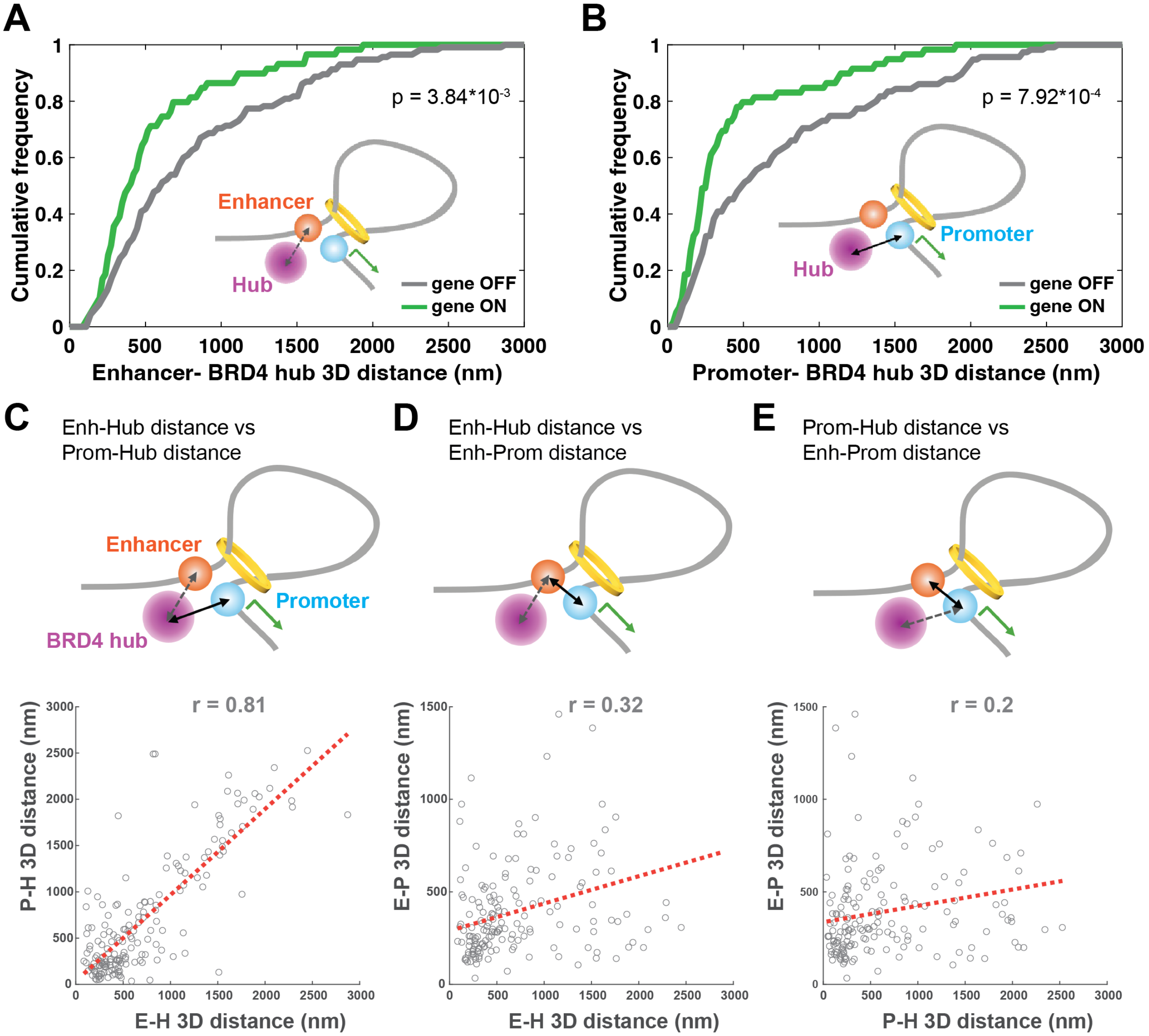


**Fig. S18: Multi-color live cell imaging of enhancers/promoters and BRD4 hubs reveal unique spatial relationships , A,B**) cumulative frequency distribution plots for enhancer-BRD4 hub 3D distance (**A**) and promoter-BRD4 hub 3D distance (**B**), segmented by gene activity (n=90 and 84 cells for ON and OFF states), **C)** Enhancer-hub (closest) 3D distance and promoter-hub (closest) 3D distance are highly correlated, suggesting a single hub is key in orchestrating burst dynamics, **D,E)** Both enhancer-hub 3D distance (D) and promoter-hub 3D distance (E) exhibit weak positive correlations with the enhancer-promoter 3D distance (n=174 cells).

### Fig. S19.

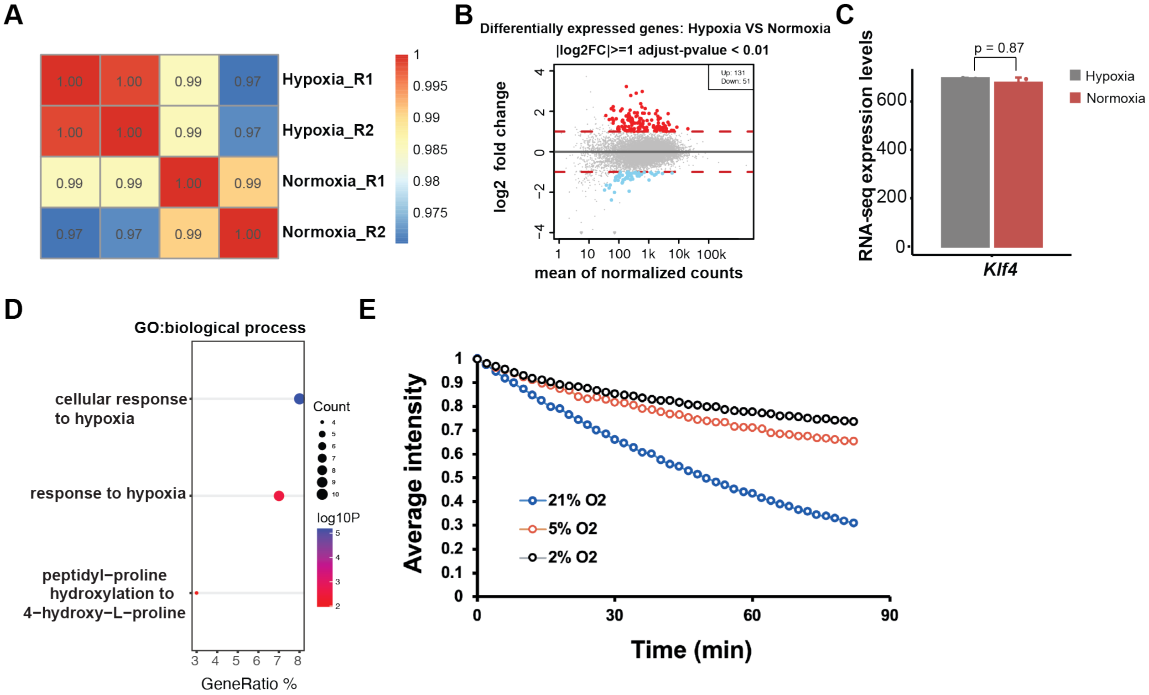



**Fig. S19: A hypoxic environment significantly reduces photobleaching without impacting gene transcription, A,B)** RNA sequencing data performed in cells incubated under normoxia (21% $O_2$) and hypoxia conditions (2% $O_2$) show only a few (upregulated 131 and downregulated 51) impacted genes**, C)** Klf4 gene transcription was unaffected (p=0.87) for up to 24 h of hypoxia (2% $O_2$) , **D)** All impacted genes are hypoxia related genes, as shown by GO biological enrichment analysis, **E)** Average intensity profiles extracted from imaging under 21 %, 5% and 2% demonstrates significantly reduced loss in signal under hypoxic conditions

### Fig. S20.

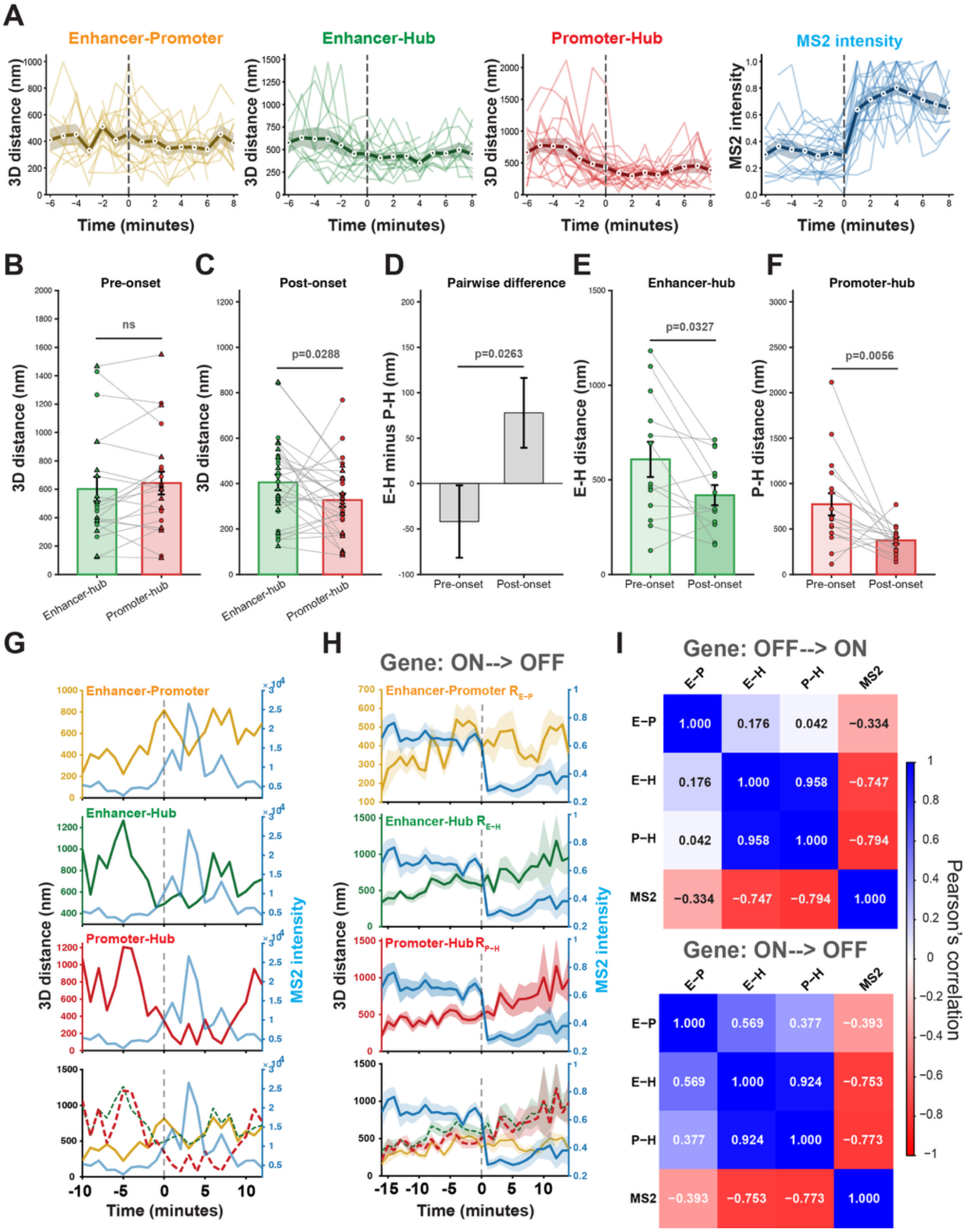



**Fig. S20: Spatial co-ordination of enhancer, promoter and BRD4 hubs towards transcription bursting, A)** Individual trajectories (light lines) and mean ± SEM (dark line, shaded) of enhancer–promoter, enhancer–hub and promoter–hub 3D distances and normalized MS2 intensity (n = 24), aligned to burst onset (dashed line), **B,C)** Enhancer–hub (E-H, green) and promoter–hub (P-H, red) 3D distances in paired frames before burst onset (B; t = −4 to −3 min) and after it (C; t = 1 to 2 min). Lines connect E-H and P-H from the same frame; circles and triangles mark the first and second frame of each window. **D)** E-H minus P-H for each paired frame, before and after onset. Wilcoxon rank-sum test. **E, F)** Mean E-H (E) and P-H (F) distance for each trajectory, before and after onset. Lines connect values from the same trajectory. Bars show mean ± SEM; ns, not significant.**G)** Pairwise 3D distances are shown for the representative cell and overlaid with the MS2 intensity at the transcription site, **H)** Pairwise 3D distances averaged over multiple cells (n=24) shown during burst termination (**Gene: ON→ OFF)**, Paired MS2 intensity (normalized) is plotted along the right axis, data shows Mean ± SEM, **I)** Pairwise correlation matrix for E-P (enhancer-promoter), E-H (enhancer-hub), P-H (promoter-hub)and MS2 (MS2 intensity) at burst initiation and burst termination respectively

### Fig. S21.

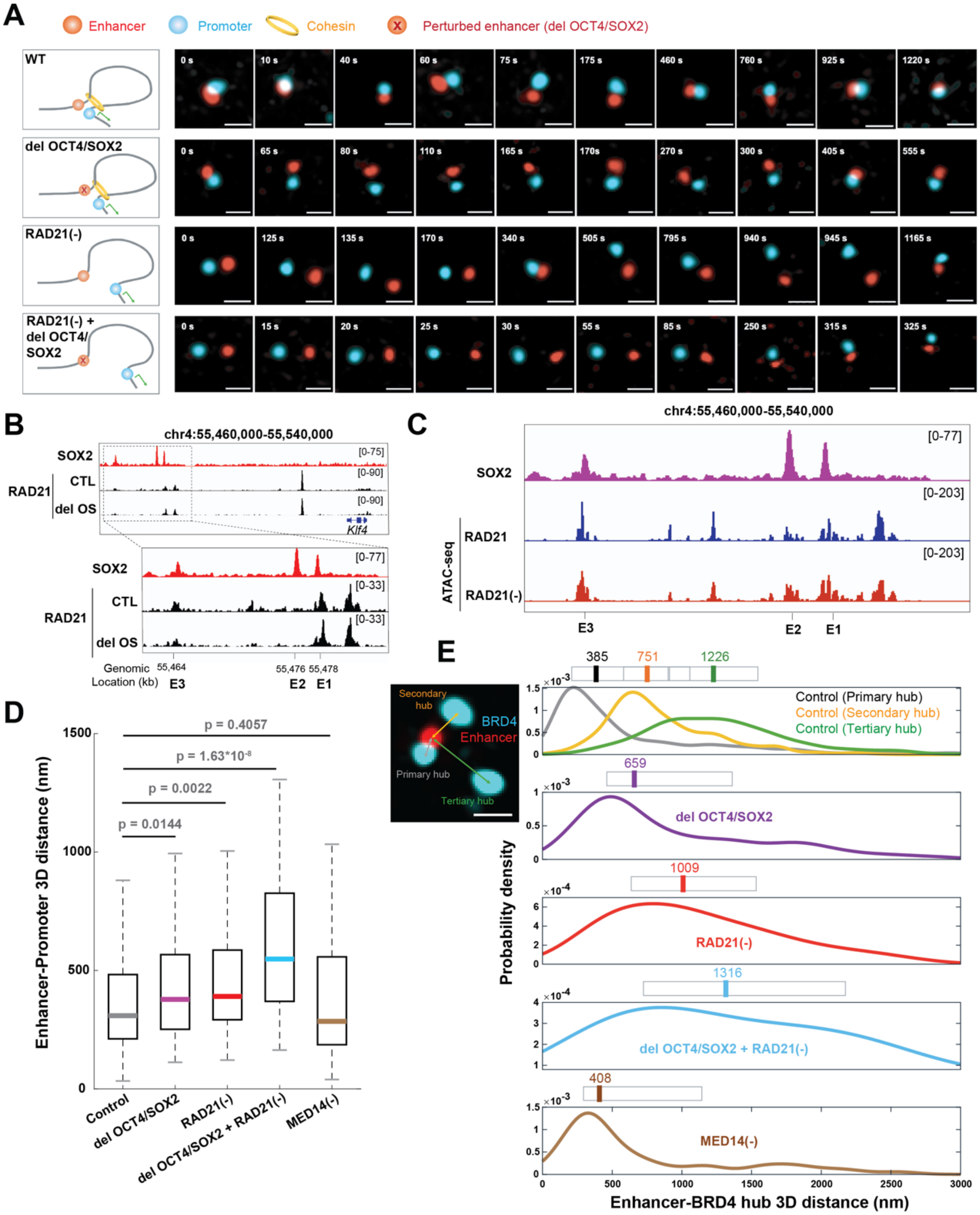


**Fig. S21: Enhancer-promoter physical proximity is a non-redundant regulator of BRD4 hub maintenance**, **A)** Representative timelapse showing enhancer-promoter configurations corresponding to WT (Ctrl), enhancer perturbation (del OCT4/SOX2), cohesin depletion (RAD21(-)) and combined cohesin depletion and enhancer perturbation (del OCT4/SOX2 + RAD21(-)) , **B)** Genome browser view showing RAD21 occupancy (CUT&RUN) at the *Klf4* enhancer before and after OCT4/SOX2 motif deletion, **C)** genome browser view of accessibility changes at the *Klf4* enhancer after RAD21 depletion, **D)** Comparison of the enhancer-promoter 3D distances corresponding to the different populations, bold lines represent the median, p-values generated from Wilcoxon rank-sum test against the control population, no effect in E-P proximity upon depletion of the mediator complex subunit MED14, **E)** Probability density histograms of most proximal hub (primary) position from enhancer following perturbations, compared with primary, secondary and tertiary hub distance from enhancer (n=167, 85, 50 and 55 cells for del OCT4/SOX2, RAD21(-), del OCT4/SOX2 + RAD21(-) and MED14(-) respectively).

### Fig. S22.

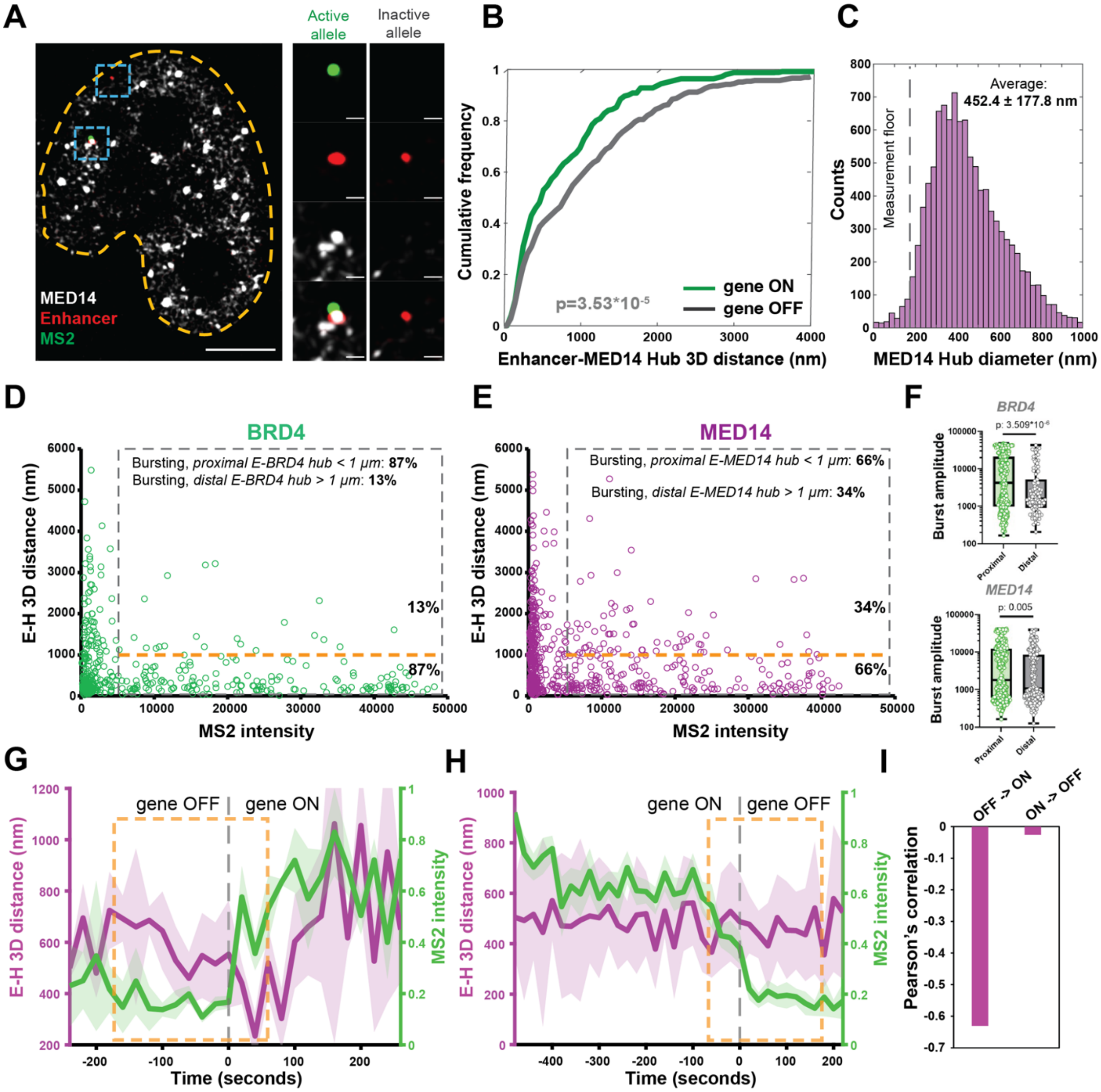


**Fig. S22: Mediator hubs demonstrate preferential association with enhancer during gene bursting , A)** SR-SIM imaging of 3-color labelling of Klf4 enhancer (SNAPTag-JF552), TS (MS2-MCP mStaygold) and MED14 (HaloTag-JF646), inset shows distinct MED14 hubs in the immediate vicinity of the enhancer for the bursting allele, while no well-defined hubs are visible in case of the inactive allele, scale bars of whole cell and inset images represent 5 μm and 500 nm respectively, **B)** Cumulative frequency of enhancer- MED14 hub 3D distances corresponding to transcriptionally active (gene ON, n=251 cells) and transcriptionally inactive (gene OFF, n=328 cells) states, KS test performed for statistical comparisons, **C)** Histogram distribution of MED14 hub sizes**,** n=10518 measurements from 215 cells**, D,E)** Impact of hub proximity to enhancer on bursting amplitude (MS2 intensity) , for BRD4 (**D**) and MED14 (**E**) respectively, Student’s t-test performed for statistical comparison, **F)** Raw scatter plot of enhancer-hub 3D distance and MS2 intensity for MED14 (n=579 cells) and BRD4 (n=397 cells) hubs respectively , proximal hub (<1000 nm), distal hub (>1000 nm), bursting intensity threshold: 4000 a.u., 86.5 % of bursting cells associated with a proximal BRD4 hub, 66% of bursting cells associated with a proximal MED14 hub, **G,H)** Temporal plots of enhancer-MED14 hub 3D distance (magenta) and MS2 intensity (green) during burst initiation **(G,** n=7 cells**)** and burst termination **(H,** n=11 cells**)** , Data is shown as mean ± SEM, **I)** Pearson’s correlation between enhancer-MED14 hub 3D distance and MS2 intensity, over a 4 minute window (dashed rectangle) at burst initiation and termination

### Fig. S23.

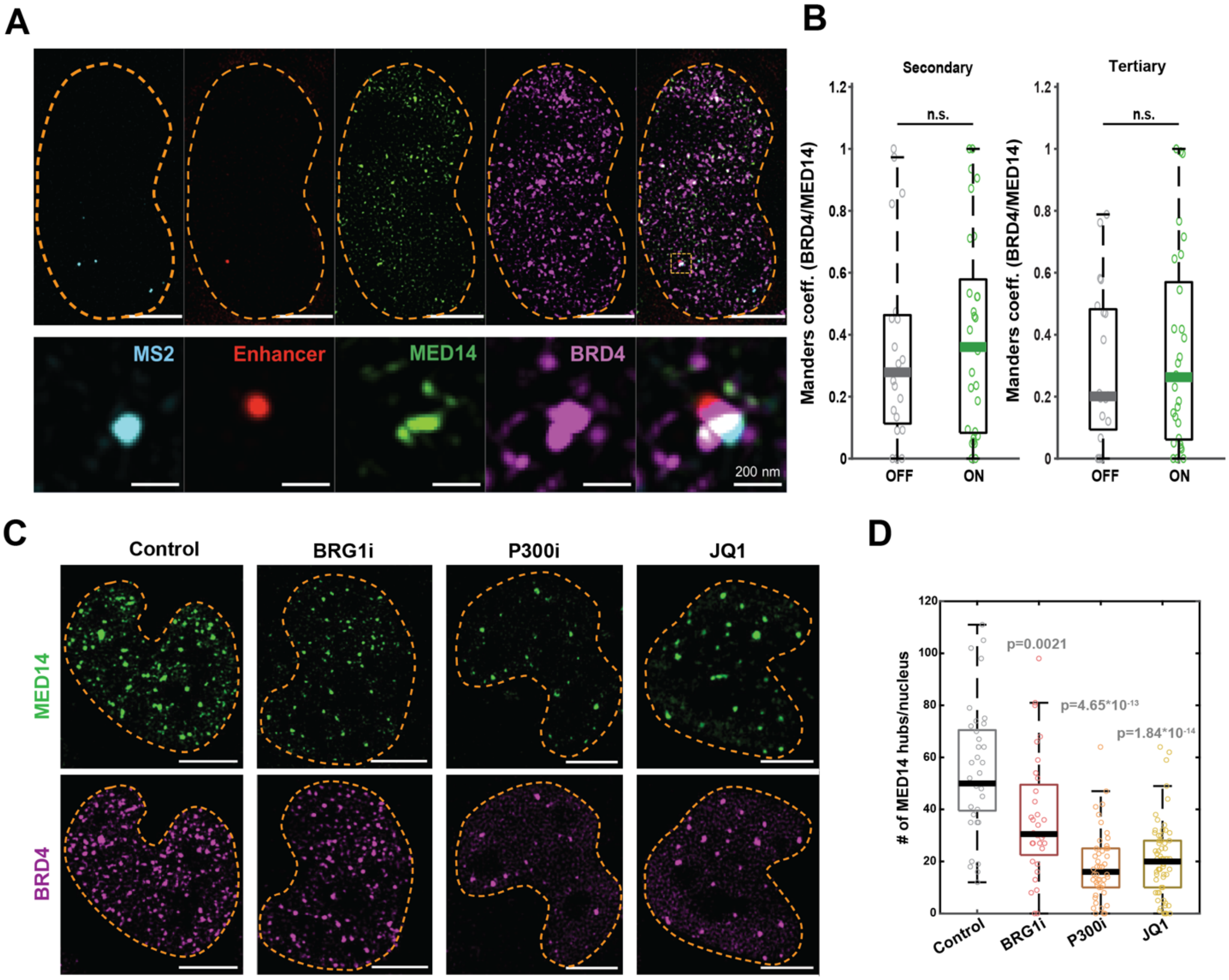



**Fig. S23: BRD4/MED14 colocalized hubs are correlated with gene bursting, A)** Representative four-color labelled imaging of bursting cell demonstrating colocalized (BRD4/MED14) hub in close proximity of enhancer**, B)** Distal (secondary and tertiary) hubs from Klf4 enhancer do not demonstrate changes (p=0.618 and 0.7522 for secondary and tertiary hubs respectively) in colocalization levels between inactive (n=20 cells) and bursting (n=29 cells) states, Student’s t-test performed for statistical comparison, **C)** Representative dual color imaging demonstrating JQ1/P300i/BRG1i treatment impacts mediator hub landscape in addition to BRD4, **D)** Quantification of MED14 hubs per nucleus after perturbations (n=50, 32, 46 and 66 for control, BRG1i, P300i and JQ1 respectively)

### Supplementary Movie captions

**Movie S1:** Representative single-channel (*Klf4* MS2) movie showing bursting of the Klf4 gene over several hours, inset shows the transcription site, lower panel shows the temporal dynamics of MS2 intensity at the transcription site

**Movie S2:** Representative three-channel (BRD4 hub/*Klf4* enhancer/*Klf4* MS2) movie showing the persistent association of a BRD4 hub proximal to the Klf4 enhancer as transcription bursting (MS2) continues.

**Movie S3:** Representative three-channel (BRD4 hub/*Klf4* enhancer/*Klf4* MS2) movie showing BRD4 hub consistently distant from the Klf4 enhancer during the inactive phase (low MS2 signal).

**Movie S4:** Representative four-channel (BRD4 hub/*Klf4* enhancer/ *Klf4* promoter/*Klf4* MS2) movie demonstrating the association of BRD4 hubs, enhancer and promoter during bursting and eventual transition to the inactive state. Insets show pairwise associations of the different regulatory elements.

**Movie S5:** Representative two-channel (*Klf4* enhancer/*Klf4* promoter) movie showing the enhancer and promoter become physically separated upon cohesin depletion, lower row demonstrates the temporal tracking of the E-P separation.
